# APOE4 drives early alterations in white matter and glia and an exacerbated response to aging in neurons

**DOI:** 10.64898/2026.12.21.775869

**Authors:** Julio Leon, Grecia Palafox, Ian T. Steele, Kendra Cortez, Abby Oehler, Mylinh Bernardi, Carlo Condello

**Affiliations:** Institute for Neurodegenerative Diseases, UCSF Weill Institute for Neurosciences, University of California, San Francisco, CA 94158, USA; Gladstone Genomics Core, Gladstone Institutes, San Francisco, CA 94158, USA; Department of Neurology, UCSF Weill Institute for Neurosciences, University of California, San Francisco, CA 94158, USA

## Abstract

The ε4 allele of apolipoprotein E (APOE4) is the strongest genetic risk factor for Alzheimer’s disease, but which brain regions and cell types it alters, and at what age, remains unknown. To answer this question, we compared human APOE4 and APOE3 knock-in mice at 6 and 18 months by spatial and single-nucleus transcriptomics, immunohistochemistry and lipid imaging. Glia already differed in young APOE4 mice. Oligodendrocyte precursors expressed more cholesterol-synthesis transcripts and telencephalic astrocytes more lipoprotein transcripts, and ethanolamine phospholipids were higher across the brain. With age, APOE4 white matter lost myelin transcripts that APOE3 white matter retained, and APOE4 neurons changed three times as many genes as APOE3 neurons, in the same direction. Cholesterol declined with age in the APOE4 limbic regions in which its synthesis transcripts increased. We propose that APOE4 glia compensate for a limited supply of lipids in young adulthood, and that this compensation becomes insufficient with age, which exacerbates the aging of white matter and neurons.

## Introduction

Apolipoprotein E4 (APOE4) is the strongest common genetic risk factor for Alzheimer’s disease (AD). Each copy of APOE4 lowers the age at which the disease begins^1^. APOE is a lipid transport protein that carries cholesterol and other lipids. Given that lipoproteins from the blood do not cross the blood–brain barrier^2,3^, the brain makes nearly all of its cholesterol locally. Brain cells depend on APOE to exchange lipids with one another, and APOE4 transports less lipid than the common APOE3 isoform^4^. APOE4 may therefore change how the brain ages long before disease. Indeed, APOE4 carriers already differ from non-carriers decades before the onset of amyloid-beta (Aβ) or tau pathology in AD, with lower cortical glucose metabolism in young adults^5^ that is independent of Aβ in older carriers^6,^ and lower white matter integrity in several cohorts^7,8^. How APOE4 affects the aging of different brain regions and cell types before pathology appears remains unclear.

White matter consists largely of cholesterol-rich myelin, which makes it a region where APOE4 may influence brain aging^9^. Oligodendrocytes synthesize much of the cholesterol for myelin themselves^10^ and obtain further lipids from astrocytes, which produce most of the brain’s APOE and export lipids on APOE lipoproteins^11^. In consequence, APOE4 could reduce the lipid supply from astrocytes to oligodendrocytes. Experiments in human glia derived from induced pluripotent stem cells support this idea, because APOE4 astrocytes upregulate cholesterol-synthesis transcripts^12^ and APOE4 oligodendrocytes myelinate less^13^. White matter is also the region that ages fastest in the wild-type mouse brain^14^, and myelin degenerates in old age even though oligodendrocyte precursors continue to generate myelinating oligodendrocytes throughout adulthood^15,16^. However, the effect of APOE4 on astrocytes, oligodendrocytes, and white matter aging has not been tested across the regions of the intact brain.

APOE4 may also change how neurons age. APOE knock-in mice express human APOE3 or APOE4 without AD pathology^17^. In these mice, neuronal APOE4 causes hippocampal hyperexcitability in young adults^18^, and APOE4 lowers mitochondrial respiration in neurons and fatty-acid oxidation in astrocytes^19^. Most studies have examined the hippocampus or the entorhinal cortex^20,21^, although it has been shown that neurons in different brain regions age at different rates^22^. It remains unknown whether APOE4 alters neuronal aging outside these two regions, and whether it accelerates aging or reverses its direction. Glia, by contrast, have been profiled across age in APOE knock-in mice. Lee et al.^23^ found the largest genotype differences in young brains, Goulding et al.^24^ examined astrocytes under inflammatory challenge, and Qiao et al.^25^ found that myelin is preserved with age in APOE2 mice but not in APOE3 or APOE4 mice. To our knowledge, however, neurons, glia, and white matter have not been investigated across age and brain regions in the same APOE knock-in animals^26^.

Here we determined how APOE4 changes brain aging by region and cell type. We profiled APOE3/3 and APOE4/4 knock-in mice (hereafter APOE3 and APOE4) at 6 and 18 months by spatial transcriptomics and single-nucleus RNA-seq on one coronal plane, compared each genotype with wild-type aging^14,22^, examined protein by immunohistochemistry in the same animals, and imaged cholesterol and other myelin lipids in a second cohort. We found that glia already differ in young APOE4 mice, with higher sterol-synthesis and lipoprotein transcripts, and that the energy program is higher in the young APOE4 brain and lower by 18 months. With age, APOE4 white matter loses myelin transcripts, and APOE4 neurons change in the same direction as APOE3 neurons but with about three times as many genes. Cholesterol declines with age in the APOE4 limbic regions where its synthesis transcripts increase, which suggests that APOE4 glia compensate for a limited supply of lipids until this compensation becomes insufficient with age.

## Results

We studied homozygous human APOE3 and APOE4 knock-in mice of both sexes at 6 months (mature adult, hereafter “young”) and 18 months (hereafter “old”; Fig. 1a). Mice of 3 to 6 months correspond to humans of 20 to 30 years, and mice of 18 to 24 months to humans of 56 to 69 years^27^, the period that leads up to the mean age of disease onset in human APOE4 homozygotes (68 years)^1^. Eighteen months is also an age profiled by the two wild-type mouse atlases that we used as references^14,22^, an age by which age-related genes in wild-type white matter have increased tenfold. We profiled 16 mice (*n* = 4 per genotype and age) by single-nucleus RNA-seq (snRNA-seq) and one coronal plane (bregma –1.6 mm) of 15 mice by Visium spatial transcriptomics (ST) on adjacent slices, and we imaged lipids at the same coronal level in a second cohort (Extended Data Fig. 1a–d). We selected this plane because it includes, in one section, the hippocampus and entorhinal cortex, where Alzheimer’s pathology begins in humans^28^ and Aβ deposits in mouse models^29^, and the limbic thalamus, which is affected early in the human disease^30^. It also includes areas that age fastest in the mouse brain such as the amygdala, hypothalamus, caudoputamen, and isocortex, as well as the white matter fiber tracts that connect them.

**Figure 1.**
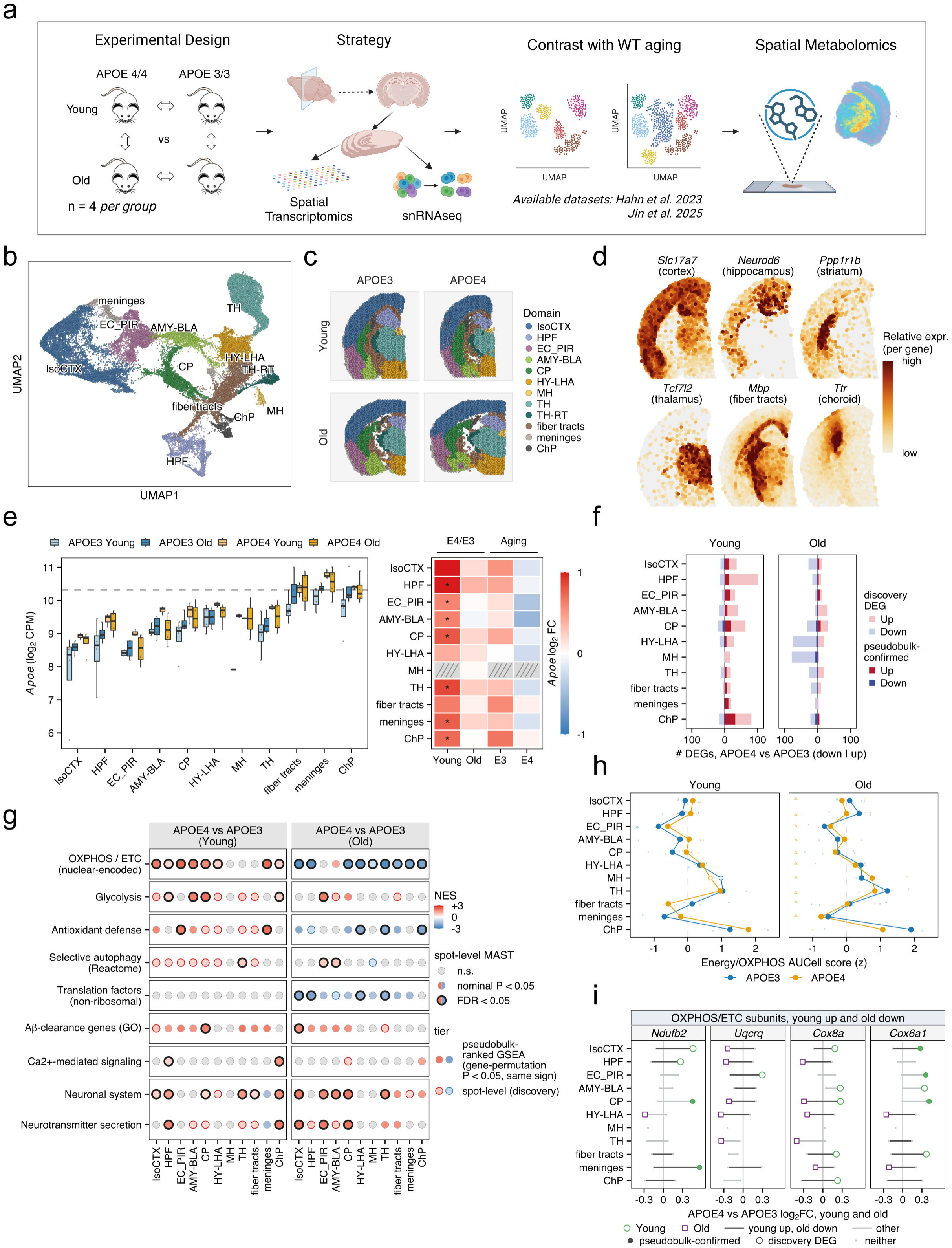
APOE4 raises the energy/OXPHOS program across spatial domains of young mice and lowers it with age. a, Design: single-nucleus RNA-seq (snRNA-seq; Fig. 2) of 16 mice, n = 4 per group, and Visium spatial transcriptomics (ST) of 15, on adjacent slices of the same animals; wild-type aging reference^14,22^ (Fig. 3); MALDI lipid imaging in a separate cohort (Fig. 8). b–d, Spatial-domain colors: UMAP of all spots (b), one section per genotype and age (c), six markers (d). e, Per-animal *APOE* (log2 counts per million) by spatial domain (boxes, median and interquartile range, IQR; whiskers, 1.5 × IQR); right, per-animal log2 fold change (log2FC); asterisk, per-animal false-discovery rate (FDR) < 0.05 over 41 estimable tests; hatching, not estimable. f, Differentially expressed genes (DEGs) per spatial domain, lower in APOE4 left (blue), higher right (red); pale, discovery DEG; dark, pseudobulk-confirmed. g, GSEA of nine programs per spatial domain and age; color, normalized enrichment score (NES) at nominal *P* < 0.05; gray, not significant. h, AUCell energy/OXPHOS score on spatial-domain pseudobulks, z-scored; dots, animals; lines, per-genotype medians (blue APOE3, orange APOE4), hollow where one animal; triangles, values beyond the axis. i, Per-animal log2FC, four respiratory-chain subunits; green circles young, purple squares old; filled, pseudobulk-confirmed; open, discovery DEG. ST of one coronal section per mouse in 15 knock-in mice (APOE3, n = 4 young and 4 old; APOE4, n = 3 young and 4 old; 6 and 18 months), 11 spatial domains. Tiers: discovery DEG, per-spot MAST (FDR < 0.05, fold change > 1.147); pseudobulk-confirmed, also per-animal edgeR (*P* < 0.05, same direction); gene sets, pseudobulk-ranked GSEA (gene-permutation *P* < 0.05). Tier marks in Figs. 1–8: filled, dark or full color, pseudobulk-confirmed or pseudobulk-ranked; open, light or faint, discovery only; ring, FDR < 0.05; hatching or cross, no estimate. Statistics for every test are in Supplementary Table 2.

To circumvent the pseudoreplication inherent in a per-spot or per-nucleus test^31^, we additionally tested every comparison at the pseudobulk level. We implemented this strategy because a pseudobulk test alone could be conservative and mask biological differences^32^. A gene that differed across spots or nuclei was a discovery of a differentially expressed gene (DEG). A discovery DEG that also differed at the pseudobulk level was pseudobulk-confirmed. Gene sets were tested in the same two steps, and a set was pseudobulk-ranked when gene-set enrichment analysis across mice gave the same direction (Methods).

### APOE4 raises the energy/OXPHOS program across spatial domains of young mice and lowers it with age

We first asked where in the brain APOE4 changes gene expression and whether the change persists with age (Fig. 1). To answer this question region by region, we performed unbiased clustering of the 33,889 spots, which resolved 12 spatial domains that correspond to anatomical regions (Fig. 1b–d), and we tested 11 of them after the thalamic reticular nucleus was combined with the thalamus (Methods).

We first compared the human *APOE* expression between genotypes and found that young APOE4 mice expressed more *APOE* than young APOE3 mice in 7 of the 11 spatial domains (false discovery rate (FDR) < 0.05). These included the hippocampal formation, the entorhinal/piriform cortex and the amygdala, which are the three limbic spatial domains, as well as the thalamus and the caudoputamen. Old APOE4 and old APOE3 mice showed no *APOE* difference in any spatial domain (Fig. 1e). To test whether other genes also differed mainly in young mice, we performed differential expression analysis between the genotypes in each spatial domain (Fig. 1f). Summed over the spatial domains, young mice had 149 pseudobulk-confirmed DEGs, and 128 of them were higher in APOE4. In old mice, most discovery DEGs were lower in APOE4 (322 of 481), and the 69 pseudobulk-confirmed DEGs were evenly divided. APOE4 thus predominantly increased gene expression in the young brain, and this pattern was absent in the old brain.

To identify the programs underlying the age difference, we performed gene-set enrichment analysis (GSEA) in each spatial domain at each age and summarized the results as nine non-redundant programs (Fig. 1g). Oxidative phosphorylation and the electron transport chain (hereafter, the energy program; Methods) differed most between the two ages. The energy program was higher in young APOE4 mice in 8 of 11 spatial domains and lower in old APOE4 mice in 9 of 11. To examine this result in individual animals, we computed a per-animal module score from the program’s 278 nuclear-encoded genes, which agreed in direction with the GSEA in 8 of 11 spatial domains at each age (Fig. 1h, i).

### APOE4 elevates sphingolipid and cholesterol programs across 32 neuronal and glial cell types

We next asked which cell types carry the APOE4 effect, and whether it involves the same programs in each of them (Fig. 2). To this end, we profiled 45,032 nuclei from slices adjacent to the ST sections and annotated them by reference mapping to 37 cell types of the Allen whole-mouse-brain taxonomy^33^ (Fig. 2a; Extended Data Fig. 2a–c). A change in cell-type composition could by itself alter gene expression in the tissue, so we first compared the proportions of these cell types and found that the proportions were not different between genotypes or ages (Extended Data Figs. 1g and 3c).

**Figure 2.**
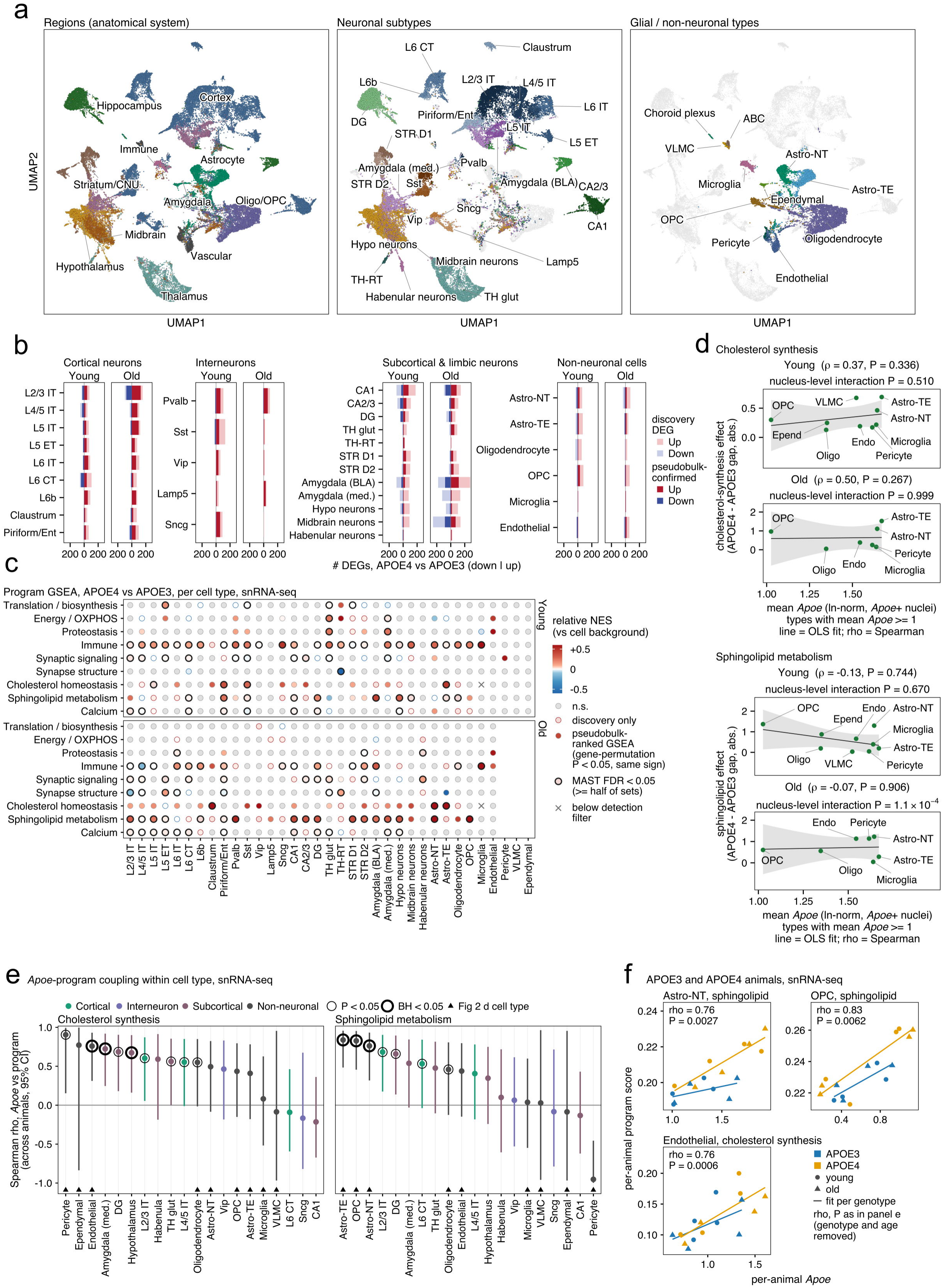
APOE4 elevates sphingolipid and cholesterol programs across 32 neuronal and glial cell types. a, UMAP of all nuclei by region, neuronal subtype and non-neuronal type. b, DEGs per cell type, blue lower in APOE4, red higher, young and old; light, discovery DEG; dark, pseudobulk-confirmed. c, GSEA of nine programs per cell type and age on centered per-nucleus rankings; color, relative NES where the program’s median *P* < 0.05; solid, pseudobulk-ranked GSEA places the program on the same side of its cell-type background; pale, discovery only; gray, not significant; ring, at least half its sets at FDR < 0.05; cross, below detection filter. d, Cholesterol-synthesis and sphingolipid effect size (absolute APOE4 − APOE3 difference of per-animal AUCell scores) against mean *APOE* in *APOE*-expressing nuclei, in the nine APOE-producing non-neuronal types (mean *APOE* ≥ 1); line, least-squares fit; ρ, exact Spearman, none at nominal *P* < 0.05. Second line, the per-nucleus genotype × *APOE* interaction (discovery tier), nominal only for sphingolipid in old mice (*P* = 1.1 × 10⁻⁴; random-slope sensitivity *P* = 0.079). e, In 20 cell types with *APOE* detected in every animal (Methods), Spearman ρ across animals (6–16 per type) between per-animal *APOE* and program score, adjusted for genotype and age (filled; raw, open), ranked by ρ, per-animal tier only; ring, permutation *P* < 0.05; thick ring, FDR < 0.05 over the 40 tests; triangle, type drawn in d. f, Per-animal mean *APOE* (over all nuclei of the cell type) against the per-animal program score in Astro-NT and OPCs (sphingolipid metabolism) and in endothelial cells (cholesterol synthesis), before adjustment for genotype and age (n = 4 animals per genotype and age); blue, APOE3; orange, APOE4; circles, young; triangles, old; lines, least-squares fit per genotype; ρ and P, the adjusted Spearman correlation and permutation P of e. snRNA-seq of 16 knock-in mice, n = 4 per genotype × age (2 per sex); APOE4 versus APOE3 within age; tiers as in Fig. 1 (per-nucleus MAST; per-animal edgeR, ≥ 10 nuclei). Statistics for every test are in Supplementary Table 2.

**Figure 3.**
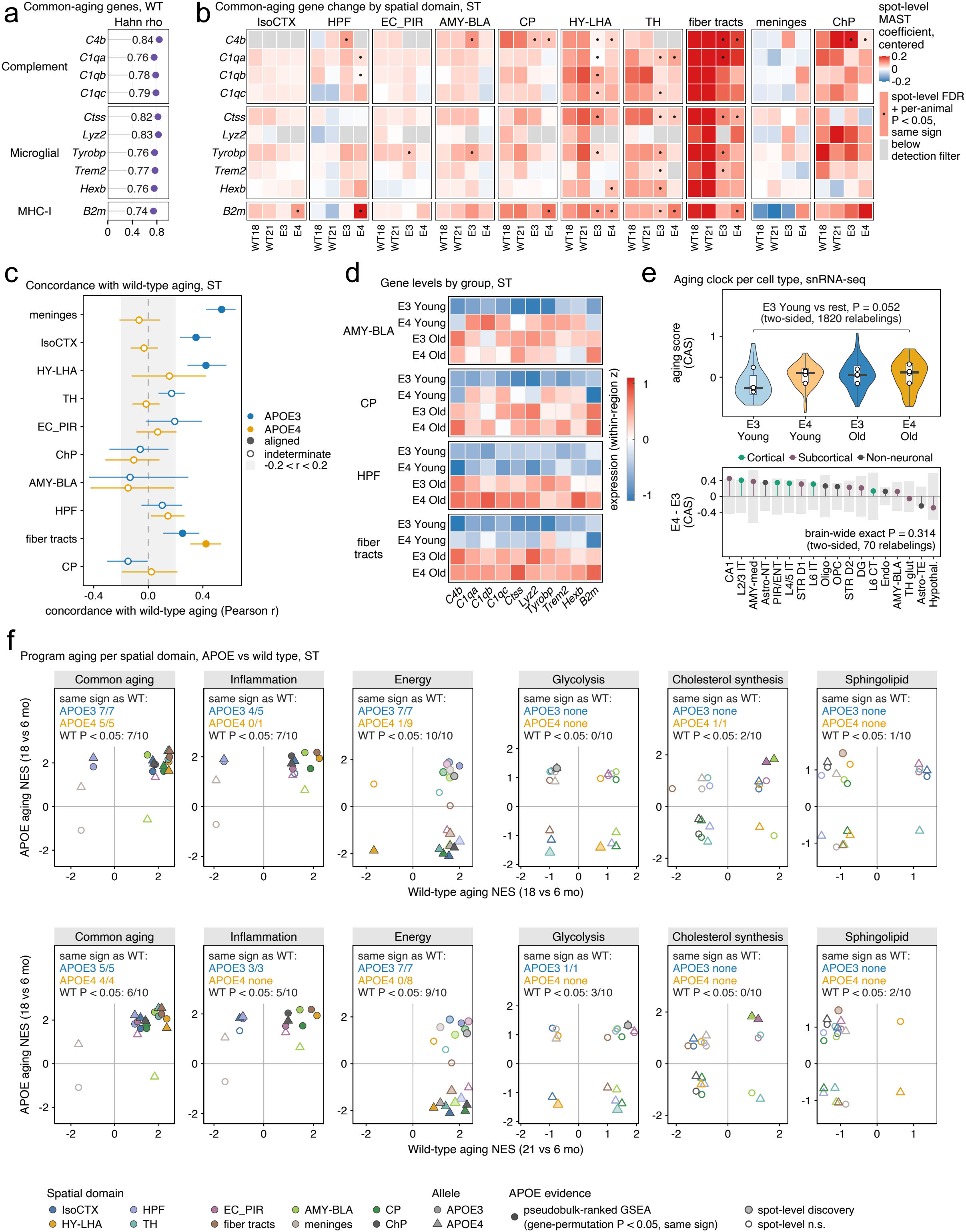
APOE3 aging follows the wild-type trajectory and APOE4 aging diverges in the energy program. a,b, Ten canonical common-aging-signature (CAS) genes: the published median Spearman ρ with age (a) and the centered MAST aging coefficient (b); columns, WT 18 and 21 versus 6 months, APOE3, APOE4; dot, spot-level FDR < 0.05 with per-animal significance at 0.05 in the same direction, with no fold-change threshold for these ten pre-specified genes; gray, below detection filter. c, Pearson *r*, each genotype’s per-animal aging vector against the WT vector over the WT age genes; whiskers, 95% gene-bootstrap intervals; gray band, |*r*| < 0.2; filled/open, aligned/indeterminate; blue/orange, APOE3/APOE4; APOE3 aligned in 4 of 10 spatial domains, APOE4 in 1. d, The same genes per animal, z-scored within spatial domain, group-averaged; four spatial domains shown. e, Aging clock, signed CAS score per animal and cell type, colored by neuron class (Methods); dots, per-animal medians; boxes, median and interquartile range. Bottom, young APOE4 minus APOE3 per type; 95% exact null bands; two-sided exact *P* (young APOE3 0.052; brain-wide 0.314); CA1 alone leaves its band (*P* = 0.029). f, WT aging NES (x; 18 and 21 versus 6 months by row) against APOE aging NES (y); circles/triangles, APOE3/APOE4; quadrant, agreement in direction; filled, per-spot *P* < 0.05 plus pseudobulk-ranked GSEA; pale, discovery only; open, *P* ≥ 0.05. Common aging kept the WT direction in both genotypes; APOE4 energy was opposite in 8 of 9 spatial domains. Cohorts and tiers as in Figs. 1, 2: ST (b–d, f), APOE3 4/4, APOE4 3/4 young/old; snRNA-seq (e), n = 4 per group. Wild type (WT; a–c, f), Hahn et al. ^14^ Visium (6, 18, 21 months; 2 sections per age), per-spot MAST only. Ten spatial domains (medial habenula not estimable). Statistics for every test are in Supplementary Table 2.

Gene expression differed between genotypes across all 32 cell types tested at both ages, with APOE4 predominantly higher, as we found by ST in young mice (Fig. 2b). Of the pseudobulk-confirmed DEGs, 69% of 1,362 in young mice and 70% of 1,780 in old mice were higher in APOE4. Subcortical and limbic neurons had as many discovery DEGs as cortical neurons (median per neuron type, 123 versus 90 in young mice and 137 versus 114 in old mice). CA1 neurons had the most pseudobulk-confirmed DEGs in young mice (104), and basolateral amygdala, CA1 and midbrain neurons followed layer 2/3 neurons in old mice (195, 159 and 153, versus 205).

To identify the biological programs behind these DEGs, we performed GSEA with the Gene Ontology, Reactome and Hallmark gene sets in each cell type at each age (Supplementary Table 5). We summarized the results as nine programs, each the mean enrichment of its member gene sets (Fig. 2c). We found that APOE4 raised lipid and immune programs in the largest number of cell types, in neurons as well as in glia, whereas it raised the energy program in only a few cell types and only in young mice (Fig. 2c; Extended Data Fig. 2e). Because most genes were higher in APOE4 in every cell type, we counted a program as raised only when its enrichment exceeded the median of the nine programs in that cell type (the background). Among the 32 cell types tested at both ages, sphingolipid metabolism was higher in APOE4 above background at the pseudobulk-ranked tier in 9 cell types of young mice and 17 of old mice, cholesterol homeostasis in 10 and 16, and the immune program in 17 and 10. In old mice, APOE4 increased sphingolipid metabolism above background in oligodendrocytes, oligodendrocyte precursor cells, and non-telencephalic astrocytes, and cholesterol homeostasis in both astrocyte subtypes and excitatory neurons of the isocortex, CA1, and thalamus. APOE4 also increased the immune program above background in microglia at both ages. In contrast, APOE4 increased the energy program above background in 6 cell types in young mice (Pvalb and Sncg interneurons, thalamic reticular and thalamic glutamatergic neurons, layer 5 extratelencephalic neurons, and endothelial cells) but in none in old mice.

We next asked whether the amount of *APOE* that a cell type expresses determines how strongly APOE4 changes its lipid programs. Across the non-neuronal cell types that express *APOE*, the size of the APOE4 effect on cholesterol synthesis and sphingolipid metabolism did not increase with the mean *APOE* level of the cell type (Fig. 2d; Supplementary Table 7c). Within a cell type, however, *APOE* expression and the lipid programs varied together from animal to animal. After the effects of genotype and age were removed, the animals with more *APOE* in a cell type also had higher cholesterol-synthesis and sphingolipid scores in that cell type. This correlation reached nominal significance in 16 of 40 tests, compared with about 2 expected by chance, and 6 remained after correction (Fig. 2e; Supplementary Table 7b). In Astro-NT and OPCs, the APOE4 animals had more *APOE* and higher sphingolipid scores than the APOE3 animals, and the positive relationship was also visible within each genotype (Fig. 2f). *APOE* expression is thus coupled to the lipid programs within each cell type, but the amount of *APOE* that a cell type expresses does not predict the size of the APOE4 effect.

### APOE3 aging programs follow the trajectory in wildtype Apoe mice, but energetics diverge in APOE4 aging

A difference already present in young mice could indicate that APOE4 accelerates normal aging or changes its direction. To distinguish between these possibilities, we compared aging within each genotype with the Visium data from wild-type mice at 18 and 21 months reported by Hahn et al.^14^ (Fig. 3). We started with the 10 top-ranked genes from their common aging signature that were detected in our data. These are complement, microglial, and major histocompatibility complex (MHC) class I genes that increase with age in most regions of the wild-type brain (Fig. 3a).

We found that the ten genes increased with age in both genotypes, and the increase was significant per spot and per animal in 25 spatial domain × gene pairs in APOE3 and 16 in APOE4 (Fig. 3b,d). We then asked how closely aging in each genotype resembles that of wild type. For each genotype, we calculated the old-minus-young change of the wild-type aging genes per animal (hereafter the aging vector) and correlated it with the same change in wild-type mice. This comparison covers 10 spatial domains, because the medial habenula holds too few spots per section. APOE3 aligned with wild type in 4 of 10 spatial domains, whereas APOE4 aligned only in the fiber tracts (Fig. 3c; see Fig. 7). Interestingly, in tissue, the ten genes were already higher in young APOE4 than in young APOE3 mice in the amygdala (10 of 10 genes), fiber tracts (9), caudoputamen (9) and thalamus (8), although few single genes reached significance per animal (Supplementary Table 4). We next scored the common aging signature in each cell type of each animal (Fig. 3e). Young APOE3 mice had the lowest score of the four groups (exact P = 0.052). This difference was clearest in CA1 neurons, in which young APOE4 mice already carried a higher aging signature than young APOE3 mice (exact P = 0.029). Thus, young APOE4 mice already carry part of the aging signature that APOE3 mice acquire with age.

We next examined which programs aged in the wild-type direction in each genotype (Fig. 3f). The common aging gene set changed in the wild-type direction in every spatial domain where both were significant (7 of 7 in APOE3 and 5 of 5 in APOE4). In APOE3, the energy program increased with age at the discovery tier in 7 of 10 spatial domains and changed in the wild-type direction in all 7. In APOE4, by contrast, the energy program decreased with age in 9 of 10 spatial domains (6 at the pseudobulk-ranked tier), which is opposite to the wild-type change in 8 of the 9 spatial domains where both were significant at 18 months and in 8 of 8 at 21 months.

The inflammation program also increased with age in both genotypes (Fig. 3f), with no detectable genotype differences in immune programs or microglial state markers at either age (Supplementary Table 8d,e). Both genotypes share the immune component of aging, whereas the energy program follows the wild-type direction in APOE3 aging and the opposite direction in APOE4 aging.

### APOE4 neurons show an exacerbated transcriptional response to aging across brain regions

Given that the energy program aged in opposite directions in the two genotypes, we next asked whether APOE4 neurons age differently from APOE3 neurons, and compared old with young mice within each genotype across 26 neuronal types spanning the isocortex, hippocampus, amygdala, thalamus, hypothalamus, and striatum (Fig. 4; Extended Data Fig. 4).

**Figure 4.**
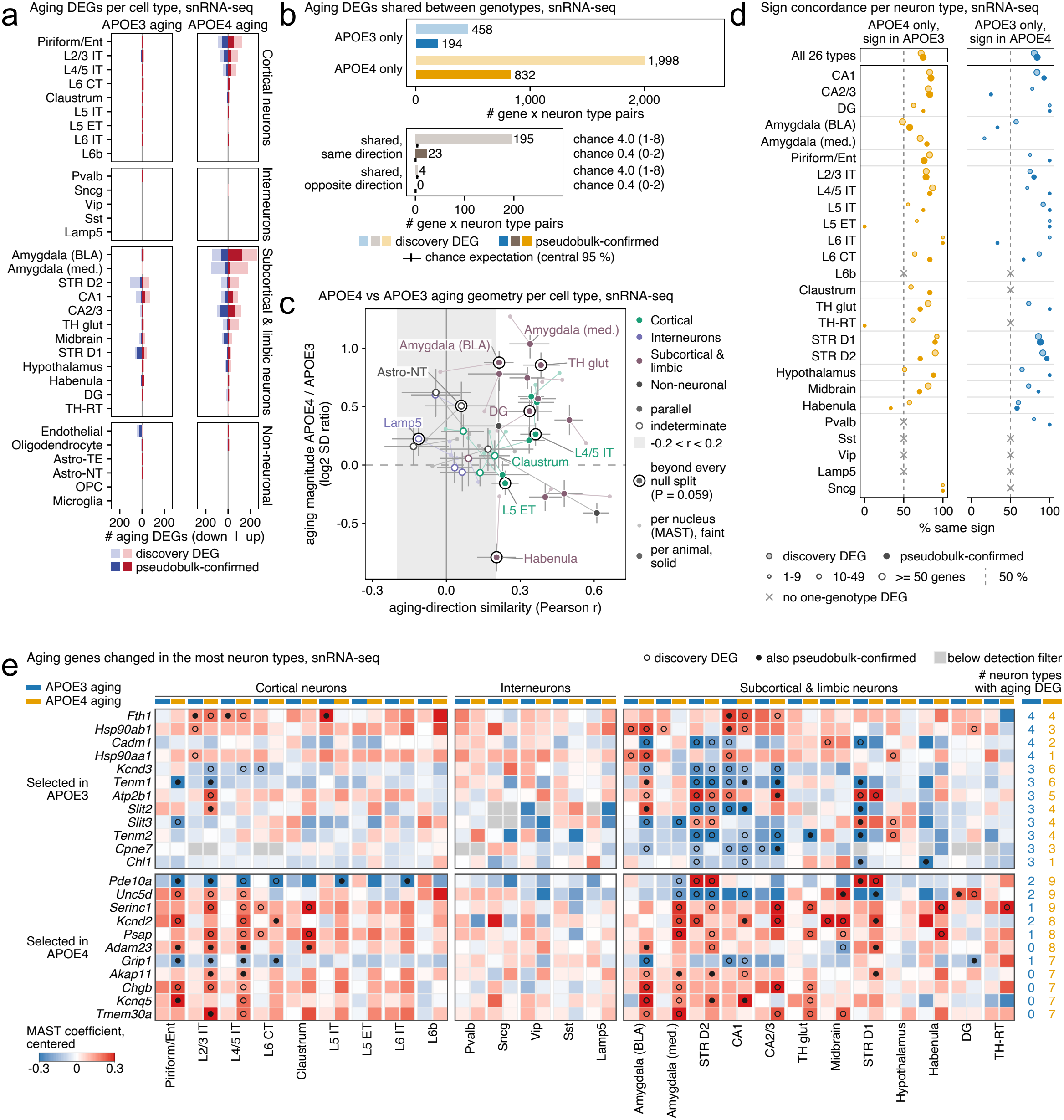
APOE4 neurons show an exacerbated transcriptional response to aging across brain regions. a, Aging DEGs per cell type, down and up of zero, by genotype; pale, discovery DEG; solid, pseudobulk-confirmed. b, Pooled aging DEGs of 26 neuron types (gene × type pairs), in one genotype only or shared, by tier; chance, hypergeometric expectation with its central 95% range. c, Pearson *r* of the two genotypes’ aging vectors against their log2 s.d. ratio, per animal (solid, 95% gene-bootstrap whiskers) and per nucleus (faint); gray band, |*r*| < 0.2; ring, beyond all 16 per-animal null splits (smallest attainable *P* = 0.059). d, Share of one-genotype aging DEGs with the same direction in the other genotype, pooled and per neuron type; open, discovery DEG; filled, pseudobulk-confirmed; dot size, number of genes; dashed line, 50%; cross, no one-genotype DEG. e, Centered MAST aging coefficient of the 23 genes that are aging DEGs in the most neuron types (the 11 broadest per genotype), by genotype and neuron type; open, discovery DEG; filled, also pseudobulk-confirmed; gray, below detection filter; right, number of neuron types with an aging DEG. snRNA-seq of 16 mice (n = 4 per genotype × age); neuron classes as printed (Methods); tiers as in Fig. 1. Statistics for every test are in Supplementary Table 2.

We found that aging altered more than three times as many genes in APOE4 neurons as in APOE3 neurons (2,197 discovery DEGs versus 657, and 855 pseudobulk-confirmed DEGs versus 217). The numbers were largest in the basolateral and medial amygdala, CA2/3, and piriform/entorhinal neurons (Fig. 4a). This excess persisted when the number of nuclei per animal was matched between genotypes (Methods), and it was specific to neurons, given that non-neuronal cell types had fewer aging DEGs in APOE4 than in APOE3 (26 against 77; Fig. 4a).

APOE4 neurons could change more genes with age because they age through a different process, or because they undergo the same process more strongly. To distinguish these possibilities, we compared the aging genes of the two genotypes. Of the 2,197 APOE4 aging DEGs, 199 were also aging DEGs in APOE3, far more than the 8 expected by chance, and 195 of these 199 changed in the same direction (Fig. 4b; Extended Data Fig. 4a). All 23 shared pseudobulk-confirmed DEGs also changed in the same direction. The genes that were aging DEGs in only one genotype followed the same pattern. Most of them changed in the same direction in the other genotype without reaching significance there (72% of the APOE4-only and 80% of the APOE3-only discovery DEGs; Fig. 4d). In agreement, no gene in any neuron type showed a significant genotype × age interaction per animal (FDR < 0.05; Extended Data Fig. 4b,c). The two genotypes thus differ in the number of genes that change with age, not in the direction of change, which favors the same aging process at a greater magnitude in APOE4 neurons.

To determine whether the larger APOE4 change maintains the APOE3 direction across the whole transcriptome, we correlated the aging vectors of the two genotypes and compared their size (Fig. 4c). The per-animal vectors correlated positively in 28 of 32 cell types (19 with r ≥ 0.20 and a 95% confidence interval excluding zero). The change with age was larger in APOE4 than in APOE3 in 23 of 32 cell types, with the largest differences in amygdalar, thalamic glutamatergic, hypothalamic and hippocampal CA2/3 neurons. The genes that changed with age in the largest number of neuron types also changed in the same direction in both genotypes (Fig. 4e). The same overlap was present in tissue, where the two genotypes shared 52 aging DEGs on Visium spots enriched for neurons (gene × spatial domain pairs), compared with 1.5 expected by chance (Extended Data Fig. 4d).

### Dysregulated vesicle release and cholesterol synthesis programs predominate in the elevated neuronal response to APOE4

We next asked which biological programs change with age in neurons, and performed GSEA on the aging gene ranking of each of the 26 neuron types, of which six programs are shown (Fig. 5a). At the pseudobulk-ranked tier, aging increased the cholesterol-synthesis program in 10 APOE4 neuron types and in no APOE3 neuron type. These 10 neuron types were five cortical excitatory types of layers 4 to 6 and thalamic glutamatergic, amygdalar, hypothalamic and midbrain neurons, with no interneuron or hippocampal type among them. Aging also increased the trans-synaptic signaling program in 11 APOE4 and 3 APOE3 types, and the energy program in 1 APOE4 type (basolateral amygdala) and 12 APOE3 types, in agreement with the reversal in tissue (Figs. 1g and 3f). Among the aging DEGs shared by the two genotypes, calcineurin-signaling genes (*Calm1*, *Calm2*, *Calm3*) increased with age and neurexin–neuroligin pathway genes decreased, including the postsynaptic scaffolds *Dlgap1* and *Homer1* (Fig. 5b).

**Figure 5.**
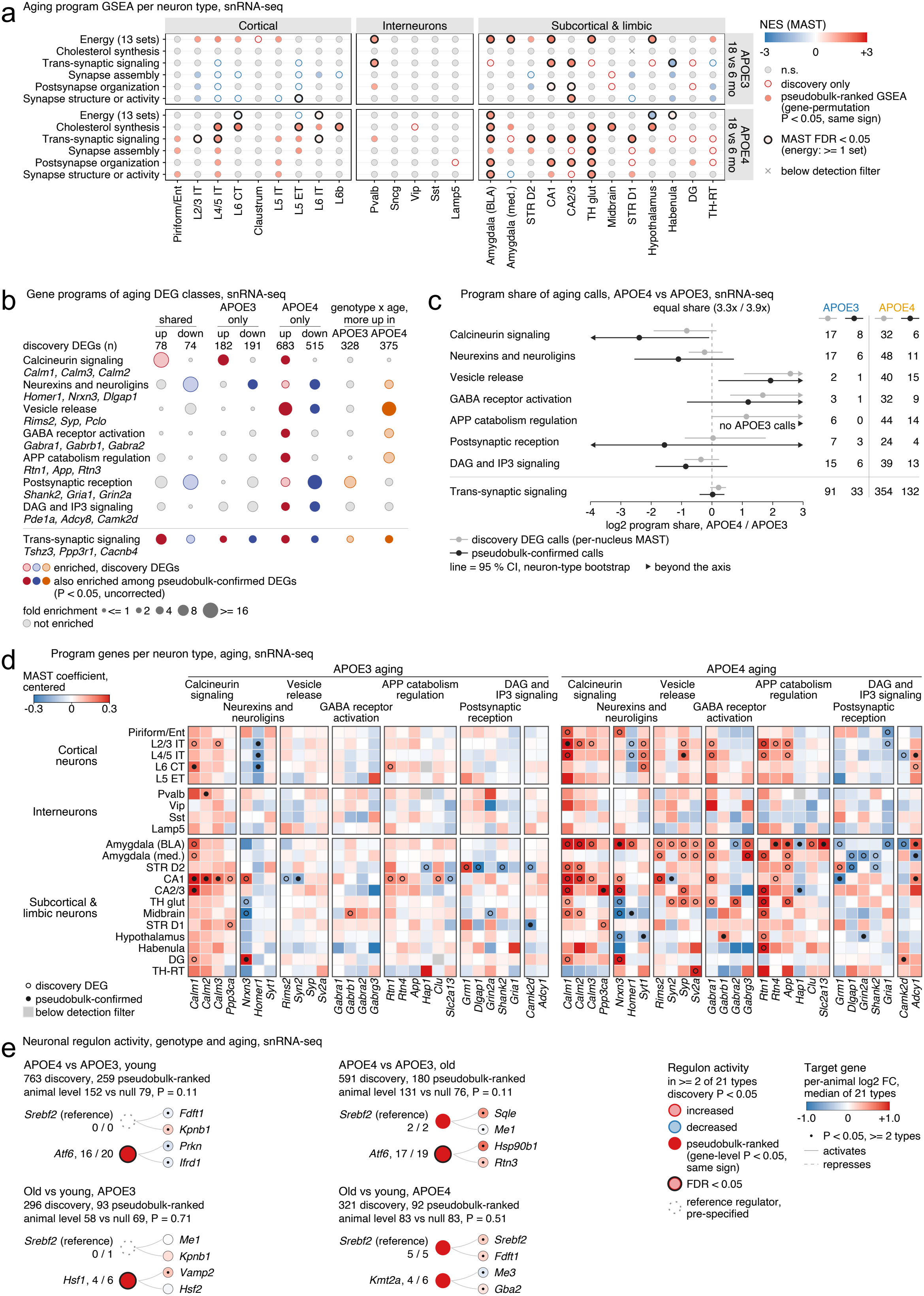
The exacerbated response of APOE4 neurons involves vesicle-release and cholesterol-synthesis programs. a, GSEA of six programs on the aging rankings of 26 neuron types, by genotype; color, NES; ring, MAST FDR < 0.05 (energy, ≥ 1 set); solid, pseudobulk-ranked GSEA; pale, discovery only; cross, below detection filter. b, Over-representation of synaptic programs per aging DEG class and direction; dot size, fold enrichment; pale, enriched among discovery DEGs (BH *P* < 0.05, ≥ 3 genes); dark, also among pseudobulk-confirmed DEGs (*P* < 0.05, uncorrected); n, discovery DEGs per class. c, Share of each genotype’s aging DEGs in the programs of b, log2 APOE4 / APOE3, with neuron-type bootstrap 95% CI; zero, equal share; gray, discovery DEGs; black, pseudobulk-confirmed; arrow, beyond the axis; counts at right, by genotype and tier. d, Centered MAST aging coefficient of each program’s leading genes (union of both genotypes’ top genes), 21 neuron types; open, discovery DEG; filled, also pseudobulk-confirmed; gray, below detection filter. e, Regulon activity in neurons in four contrasts (univariate linear models on CollecTRI regulons, two tiers). Each block gives the number of regulons at discovery and at the pseudobulk-ranked tier, the animal-level count against its relabelling null, and the regulators shifted in the most of 21 neuron types. *Srebf2*, the master regulator of cholesterol synthesis, is drawn first in every block as a pre-specified reference and enters no count; dotted ring, fewer than 2 of 21 types. Edges, targets colored by per-animal log2 fold change. snRNA-seq of 16 mice (n = 4 per genotype × age); tiers as in Fig. 1. Statistics for every test are in Supplementary Table 2.

To identify the programs that APOE4 changes beyond the general increase in aging DEGs, we compared the fraction of each genotype’s aging DEGs that belong to each program (Fig. 5c). Two of the seven programs accounted for a larger fraction of the APOE4 DEGs, vesicle release (40 DEGs versus 2 in APOE3) and GABA receptor activation (32 versus 3). The vesicle-release difference was also present among pseudobulk-confirmed DEGs (15 versus 1). *Syp* led the vesicle-release program, and *Gabra1* led GABA receptor activation in APOE4 neurons (Fig. 5d). Because both programs point to altered synaptic activity, we compared a set of 22 activity-regulated genes between genotypes. A per-animal score of this set was higher in all four young APOE4 mice than in any young APOE3 mouse (exact P = 0.029; Supplementary Table 4). The difference was consistent for the secretory genes *Scg2* and *Vgf* and in intratelencephalic and hippocampal neurons (Extended Data Fig. 5c,d; Supplementary Table 4).

Because APOE4 raised lipid programs in neurons as well as in glia (Fig. 2c), we asked whether cholesterol synthesis also changes in aging neurons. The transcription factor *Srebf2* controls cholesterol synthesis, and we inferred the activity of its regulon from the expression of its target genes. This regulon increased with age only in APOE4 neurons, in five neuron types at the pseudobulk-ranked tier (Fig. 5e; Extended Data Fig. 6c). APOE4 and APOE3 neurons age through the same synaptic programs, but in APOE4 neurons a larger share of vesicle-release genes changes and cholesterol synthesis increases with age.

### APOE4 raises sterol-synthesis and lipoprotein transcripts early in TE astrocytes, and sterol synthesis with age in NT astrocytes

Because neurons in culture obtain cholesterol from astrocytes via APOE lipoproteins^34^ and neuronal cholesterol-synthesis transcripts increase with age in APOE4 in our data (Fig. 5a), we asked whether APOE4 alters astrocyte lipid programs. In our data, astrocytes accounted for 36% of nuclear *APOE* transcripts from 6% of nuclei (Fig. 6a; Extended Data Fig. 2d), consistent with single-cell and single-nucleus studies in wild-type mice^33,35^ and the human brain^36^. We then examined whether astrocytes that express more of this transcript also express other lipid-handling genes. Within each animal, *APOE* expression across astrocyte nuclei correlated with that of six lipid-handling genes (*Clu*, *Scd1*, *Scd2*, *Pltp*, *Npc2* and *Apod*; Extended Data Fig. 7d). As astrocytes differ between brain regions, we compared the genotypes separately in the telencephalic (Astro-TE) and non-telencephalic (Astro-NT) astrocytes of the Allen taxonomy^33^, which occupied complementary regions of the tissue in our data (Extended Data Fig. 7a–c).

**Figure 6.**
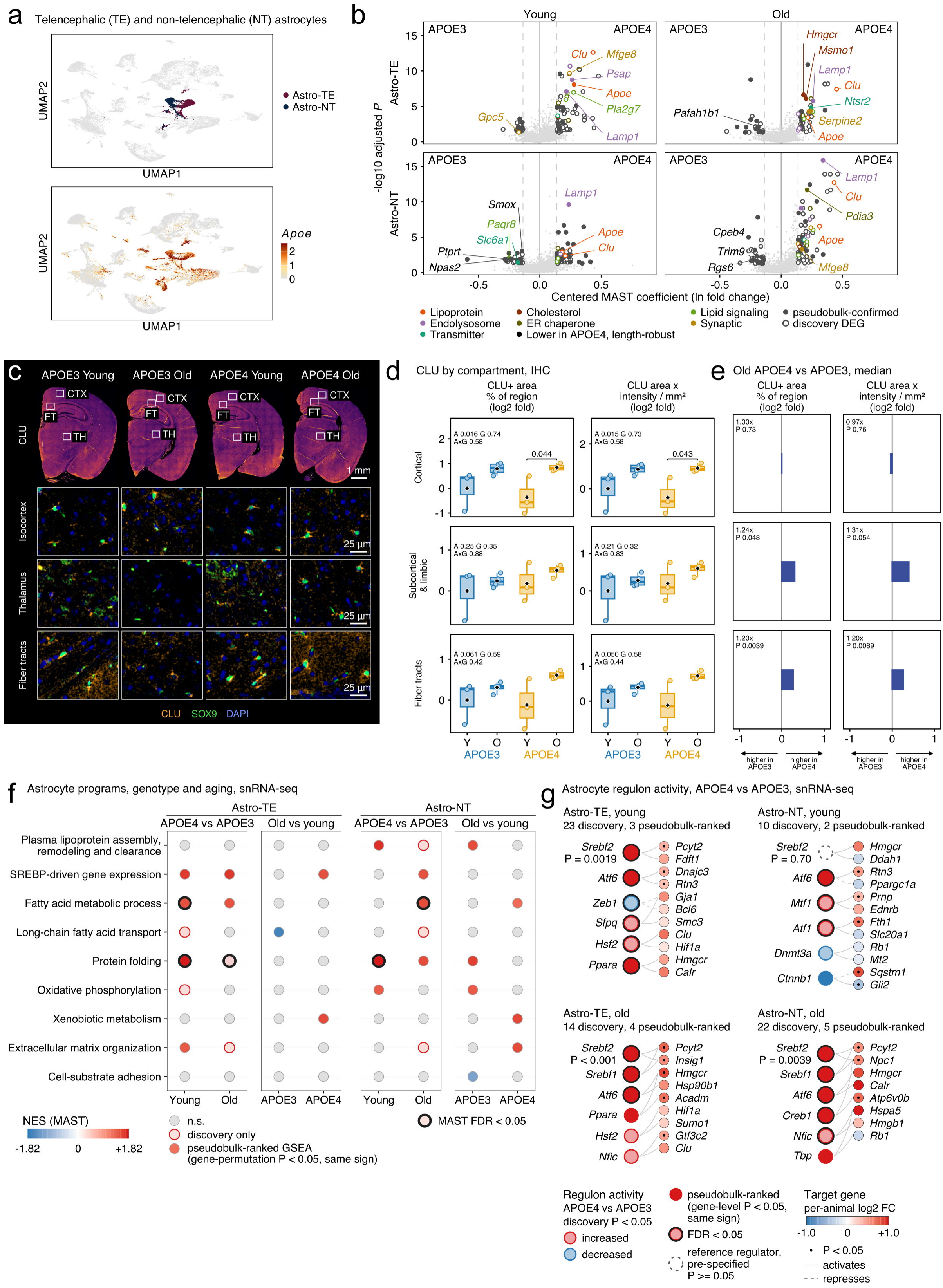
APOE4 increases sterol-synthesis transcripts in aged astrocytes of both subtypes and lipoprotein transcripts in telencephalic astrocytes. a, UMAP, Astro-TE (1,413) and Astro-NT (1,267) colored; below, *APOE* log-normalized RNA expression. b, Per-nucleus MAST volcanos, APOE4 versus APOE3, by subtype and age; dashed lines, the DEG threshold; color, seven programs; black, genes lower in APOE4; filled, pseudobulk-confirmed; open, discovery DEG. c, CLU (amber), SOX9 (green) and DAPI (blue), one section per group (closest to the group median in d; young APOE4, third closest). Top, CLU in the hemisection with isocortex (CTX), thalamus (TH) and fiber-tract (FT) fields boxed; below, a 118 × 100 µm window of each. Isocortex windows were chosen to show CLU around SOX9-positive nuclei. Scale bars, 1 mm and 25 µm. d, CLU-positive area (% of region) and CLU area × intensity per mm^2^ by compartment, as log2 fold of the young APOE3 median, corrected for staining slide. Boxes, median and interquartile range; whiskers, range; diamond, mean. A, G and AxG, two-way ANOVA *P* for age, genotype and interaction; brackets, contrasts where term and contrast are both *P* < 0.05. e, Old APOE4 versus old APOE3 for the readouts of d, log2 ratio of medians; *P*, paired t-test by staining slide (four pairs), post hoc and uncorrected (model of d, *P* = 0.36 to 0.93). f, GSEA of nine astrocyte programs in four contrasts per subtype on centered rankings; color, NES at nominal *P* < 0.05; gray, not significant; faint, discovery only; solid, pseudobulk-ranked GSEA; black ring, MAST FDR < 0.05. g, Regulon activity, APOE4 versus APOE3, by subtype and age (tiers as in f); regulons listed by discovery *P* (n discovery, m pseudobulk-ranked); red, higher in APOE4; blue, lower; solid, pseudobulk-ranked; pale, discovery only; heavy ring, FDR < 0.05. *Srebf2*, pre-specified reference (dotted ring, *P* ≥ 0.05). Edges, each regulator’s two targets of smallest per-animal *P*, colored by log2 fold change (dot, *P* < 0.05). snRNA-seq of 16 mice (n = 4 per genotype × age); immunohistochemistry of 14 of these mice (young n = 3, old n = 4 per genotype); tiers and marks as in Figs. 1 and 2. Statistics for every test are in Supplementary Table 2.

We found that APOE4 astrocytes of both subtypes expressed more lipoprotein and endolysosomal transcripts per nucleus than APOE3 astrocytes at both ages. *APOE*, *Clu,* and *Lamp1* were discovery DEGs, higher in APOE4, in both subtypes at both ages, and *Lamp1* was pseudobulk-confirmed in all four comparisons (Fig. 6b). Per animal, lipoprotein genes were higher in APOE4 only in Astro-TE, namely *APOE* and *Lcat* in young mice and *Apod* in old mice (Supplementary Table 4). To identify the programs behind these genes, we performed GSEA in each subtype at each age. Every program that differed between genotypes was higher in APOE4. Among the nine programs shown, 12 of the 36 comparisons reached the pseudobulk-ranked tier, all of them higher in APOE4, including Srebp-driven gene expression and fatty acid metabolism (Fig. 6f). We next asked whether astrocytes, like neurons, age through the same programs in both genotypes–they did not. The two genotypes shared no aging program at the pseudobulk-ranked tier. With age, APOE4 astrocytes increased lipid-synthesis programs, SREBP-driven gene expression in Astro-TE and fatty acid metabolism in Astro-NT, along with xenobiotic metabolism in both subtypes. APOE3 Astro-NT instead increased plasma lipoprotein assembly, protein folding and oxidative phosphorylation with age.

As CLU is a major brain apolipoprotein that is secreted mainly by astrocytes and is a genetic risk factor for Alzheimer’s disease^37^, we examined CLU protein in SOX9-positive astrocytes by immunohistochemistry (Fig. 6c–e; Supplementary Fig. 1). In each region, we measured the CLU-positive area and the proportion of astrocytes that were CLU-positive. We found that CLU protein increased with age in the cortex and was modestly higher in old APOE4 than in old APOE3 mice in fiber tracts and subcortical regions. The transcript was measured in astrocyte subtypes and the protein in anatomical compartments. The cortical compartment corresponds to Astro-TE, whereas the subcortical and limbic compartment combines telencephalic regions (hippocampus, amygdala) with non-telencephalic regions (thalamus, hypothalamus; Extended Data Fig. 7c). The CLU-positive area increased with age in the cortex (two-way ANOVA, age *P* = 0.016), and the proportion of CLU-positive astrocytes increased in the cortex and in fiber tracts (*P* = 0.024 and *P* = 0.020; Supplementary Fig. 1b). Within genotype, the cortical increase was significant in APOE4 (2.3-fold, *P* = 0.044) and not in APOE3 (1.7-fold, *P* = 0.15), although age and genotype did not interact (*P* = 0.58). Although genotype had no significant effect in ANOVA(Fig. 6d). In old mice, a post hoc comparison paired by staining slide showed a modest difference between genotypes, with a 1.2-fold larger CLU-positive area in APOE4 fiber tracts (*P* = 0.004) and a similar tendency in the subcortical and limbic compartment (*P* = 0.048; Fig. 6e). By region, this difference was largest in the thalamus and hypothalamus (1.3-fold and 1.2-fold) and absent in the amygdala and cortex, and no single region remained significant after correction for multiple testing (Supplementary Fig. 1e). Its direction matched the higher *Clu* transcript in APOE4 astrocytes (Fig. 6b).

Given that SREBP-driven gene expression was among the programs that were higher in APOE4 astrocytes (Fig. 6f), we measured sterol synthesis in each animal with a 12-gene sterol-synthesis module score. We found that module was higher in APOE4 in both subtypes across the two ages, by +0.47 log2 units in Astro-TE (95% confidence interval +0.07 to +0.84; age-stratified exact *P* = 0.027) and +0.45 in Astro-NT (+0.02 to +0.89; *P* = 0.044), with larger estimates in old mice (+0.68 and +0.58) than in young mice (+0.26 and +0.32; Supplementary Table 2). At the discovery tier, 5 of the 10 module genes were already higher in young APOE4 Astro-TE, compared with 1 of 9 in young Astro-NT.

Additonally, the *Srebf2* regulon was also more active in APOE4 astrocytes at both tiers, in Astro-TE at both ages and in Astro-NT of old mice, followed by *Srebf1* and *Ppara* in Astro-TE (Fig. 6g; Extended Data Fig. 6a; Supplementary Table 9). Together, these results show that APOE4 astrocytes of both subtypes carry higher sterol-synthesis transcripts, and in telencephalic astrocytes this increase is already present at 6 months and is joined by higher lipoprotein transcripts.

### APOE4 white matter loses myelin-associated transcripts with age, whereas APOE3 white matter retains them

White-matter integrity is lower in several APOE4-carrier cohorts^7,8^, so we asked how oligodendrocyte lineage and white-matter myelin transcripts change with age in each genotype (Fig. 7; Extended Data Figs. 8 and 9). We resolved 4,840 nuclei from this lineage, including oligodendrocyte precursor cells (OPCs), newly formed oligodendrocytes, and mature myelinating oligodendrocytes (Fig. 7a; Extended Data Fig. 8a).

**Figure 7.**
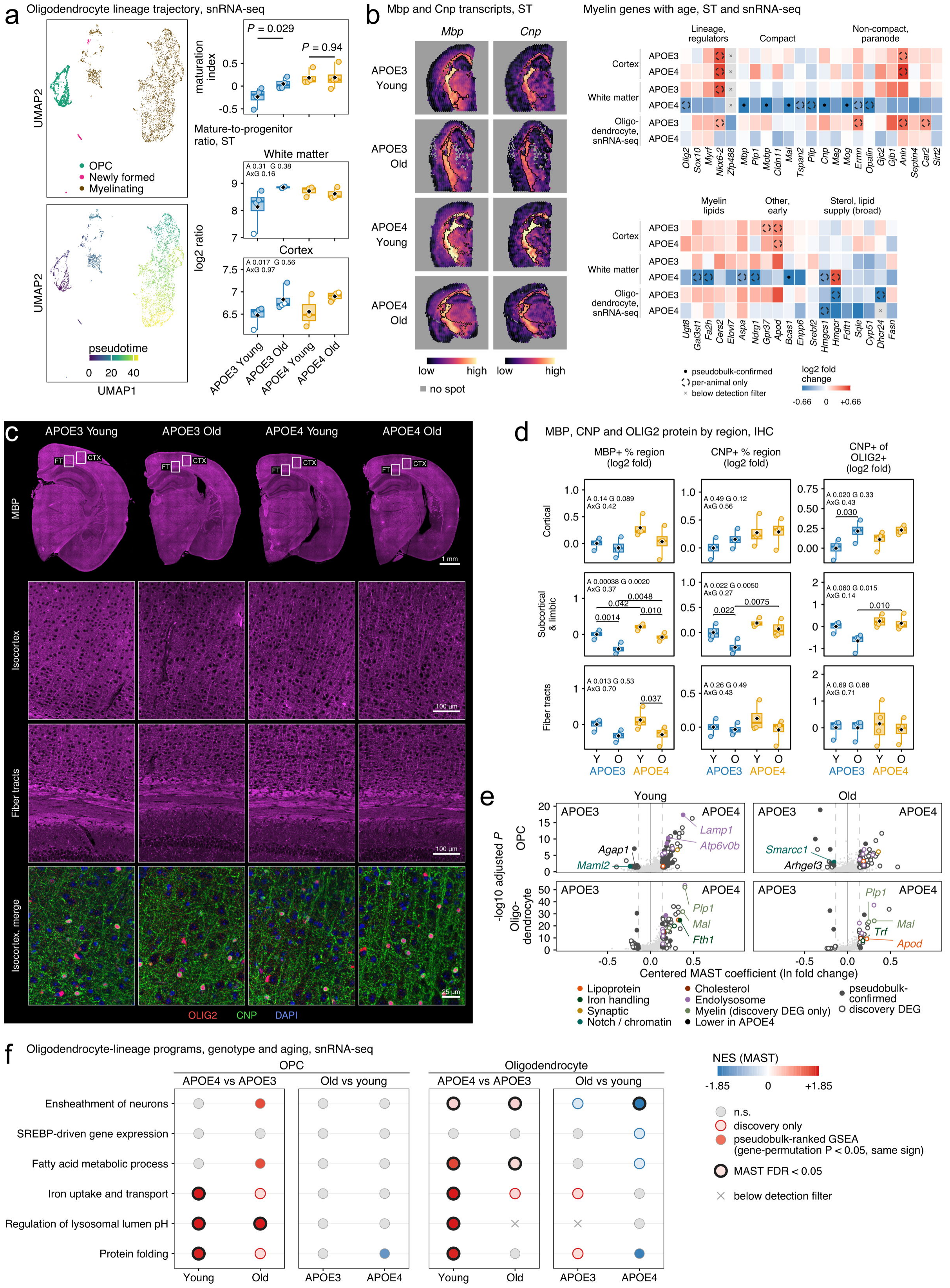
APOE4 white matter loses myelin transcripts with age, whereas APOE3 white matter retains them. a, Left, UMAP of oligodendrocyte-lineage nuclei by stage (OPC, newly formed, myelinating) and by pseudotime. Right, per-animal maturation index (*P*, exact permutation of age within genotype) and ST mature-to-progenitor ratio in white matter and cortex (A, G and AxG, two-way ANOVA *P* for age, genotype and interaction). b, Left, *Mbp* and *Cnp* per spot (log1p counts per 10,000), one section per group; outline, white matter. Right, 42 lineage and myelin genes, old versus young, per-animal log2 fold change in ST cortex, ST white matter and snRNA-seq oligodendrocytes of each genotype; dot, pseudobulk-confirmed; dashed ring, per-animal test only; cross, below detection filter. c, MBP immunostaining, one section per group (closest to the group median in d). Top, hemisections with isocortex (CTX) and fiber-tract (FT) fields boxed. Middle, MBP in the two fields. Bottom, OLIG2 (red), CNP (green) and DAPI (blue) in the isocortex. Scale bars, 1 mm, 100 µm and 25 µm. d, MBP-positive and CNP-positive area (% of region) and CNP-positive share of OLIG2-positive nuclei by compartment, as log2 fold of the young APOE3 median, corrected for staining slide; box plots, ANOVA and brackets as in Fig. 6d. e, Per-nucleus MAST volcano plots, APOE4 versus APOE3, by cell type and age; dashed lines, the DEG threshold; color, programs; filled, pseudobulk-confirmed; open, discovery DEG. f, GSEA of six programs, selected on the aging columns, in four contrasts per cell type on centered rankings; marks as in Fig. 6f; cross, below detection filter. snRNA-seq (a, b, e, f), n = 4 per genotype and age; ST (a, b), one section per animal (APOE3 4/4, APOE4 3/4 young/old); immunohistochemistry (c, d), n = 4 per group; tiers and marks as in Figs. 1 and 2. The white-matter ratio in a includes 12 of the 15 ST sections. In the other three sections, all from old mice, white matter contained too few progenitor transcripts to calculate a ratio (fewer than 20 counts). Statistics for every test are in Supplementary Table 2.

As oligodendrocyte maturation continues through adulthood^15,16^, we first calculated a per-animal maturation index for the nuclei (nine mature versus six progenitor genes). The index increased from 6 to 18 months in APOE3 (+0.28; exact *P* = 0.029) and not in APOE4 (+0.006; *P* = 0.94), whereas the cortical mature-to-progenitor ratio in tissue increased by a similar amount in both genotypes (Fig. 7a).

Because the lineage aged differently in the two genotypes, we next determined where in the brain myelin transcripts change with age. We mapped the myelin-associated genes *Mbp* and *Cnp* and tested a panel of 42 lineage and myelin genes in each spatial domain (Fig. 7b; Extended Data Fig. 8d). We found that myelin transcripts decreased with age in APOE4 white matter but not in APOE3 white matter. *Mbp* and *Cnp* decreased with age in APOE4 white matter (−0.86 log2, per-animal *P* = 0.011; −0.66, *P* = 0.046; both pseudobulk-confirmed), and *Olig2* decreased in the per-animal test only (−0.52, *P* = 0.040). Across the panel, 39 of the 41 genes tested were lower with age in APOE4 white matter, 6 of them pseudobulk-confirmed (*Mbp*, *Cnp*, *Mobp*, *Mog*, *Mal* and *Bcas1*) and 10 more in the per-animal test only. In APOE3 white matter, by contrast, the same three genes did not decrease with age. Additionally, the three genes were also retained in the seven other spatial domains of both genotypes. The same genes decrease with age in the wild-type fiber tracts profiled by Hahn et al. ^14^ (Extended Data Fig. 9a). Because astrocyte lipoproteins supply lipids to myelin, we also examined lipoprotein transcripts in the fiber tracts. In APOE3 fiber tracts, *Apod* and *Clu* increased with age at the discovery tier only, and not in APOE4 (Supplementary Table 4). We then tested whether inflammation accompanied the loss of myelin transcripts. White-matter immune programs did not differ between genotypes at either age (Extended Data Fig. 9c–e). Within APOE4 fiber tracts, however, three immune programs increased with age, namely the interferon-γ-responsive, MHC class I and white-matter-associated microglia programs (+0.40 to +0.74 log2, exact *P* = 0.029 each; Extended Data Fig. 9c). APOE3 fiber tracts changed in the same direction to a smaller extent (*P* ≥ 0.31).

To determine whether myelin protein follows the transcripts, we stained MBP, CNP and OLIG2 in sections from the same mice (Fig. 7c,d; Supplementary Fig. 2). We measured the percentage of each region that was positive for each marker. The MBP-positive area decreased with age in fiber tracts (two-way ANOVA, age *P* = 0.013) and in the subcortical and limbic compartment (*P* = 0.0004), with no interaction between age and genotype. In the subcortical and limbic compartment, the MBP-positive and CNP-positive areas were also larger in APOE4 than in APOE3 (genotype *P* = 0.002 and *P* = 0.005). This difference was clearest in old mice and increased in the thalamus and hypothalamus (Supplementary Fig. 2c). Myelin protein declined with age in both genotypes, whereas the loss of myelin transcripts was specific to APOE4 white matter.

To determine whether the lineage already differs between genotypes in young mice, before myelin transcripts are lost, we compared the genotypes within the lineage. Young APOE4 OPCs and oligodendrocytes expressed the endolysosomal genes *Lamp1* and *Atp6v0b* above APOE3 levels, without the signature of disease-associated oligodendrocytes (Fig. 7e,f; Extended Data Fig. 8c). The sterol-synthesis module was higher in APOE4 OPCs than in APOE3 OPCs at both ages per animal (+0.57 and +0.64 log2; P = 0.009 and 0.005; Fig. 8e), and the *Srebf2* regulon did not differ between genotypes (Extended Data Fig. 6b). With age, oligodendrocytes of both genotypes followed the wild-type aging signatures of Jin et al.^22^ (Extended Data Fig. 8b). Together, these results show that the APOE4 oligodendrocyte lineage already differs in young mice, with higher sterol-synthesis and endolysosomal transcripts, and that APOE4 white matter then loses myelin and lineage transcripts between 6 and 18 months, in the direction of wild-type aging.

**Figure 8.**
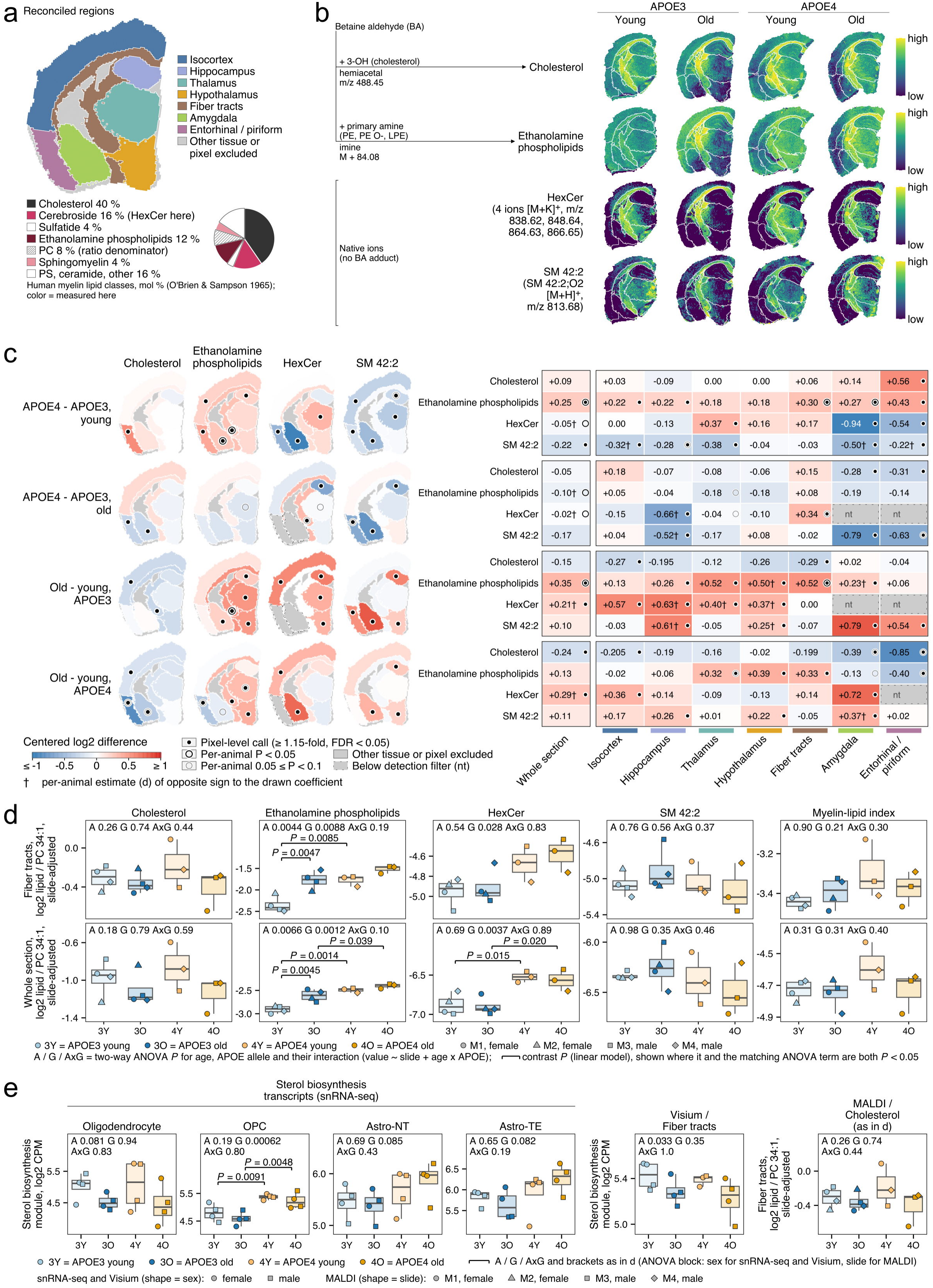
APOE4 raises ethanolamine phospholipids in young mice, and limbic cholesterol declines with age in APOE4 but not in APOE3 mice. a, Regions on one young APOE3 section, colors as in c. Pie, lipid classes of human myelin^9^; hatched, the phosphatidylcholine (PC) 34:1 denominator. b, Left, betaine aldehyde (BA) derivatization scheme. Right, four ions by four groups, one slide; intensity relative to PC 34:1, log10, one scale per row. c, Maps (left) and section and regional values (right), four contrasts by four lipids (cholesterol, the ethanolamine-phospholipid family, hexosylceramide (HexCer), sphingomyelin (SM) 42:2). Fill and value, centered pixel-level MAST coefficient (log2); dot, pixel-level significance (≥ 1.15-fold, FDR < 0.05); ring, per-animal *P* < 0.05; gray ring, per-animal *P* < 0.1; “nt”, not tested, detection below 5%; dagger, opposite per-animal direction. d, Box plots, one point per animal (fill, group; shape, slide); y, slide-adjusted log2 lipid over PC 34:1; boxes, median and quartiles; whiskers, 1.5 × IQR; myelin-lipid index, mean of cholesterol, HexCer and SM 42:2. A, G and AxG, two-way ANOVA *P* for age, genotype and their interaction, with slide as block; brackets, contrasts of the same model where the ANOVA term and the contrast are both *P* < 0.05. e, Box plots: snRNA-seq sterol-synthesis module, four glial types; ST fiber-tract module; MALDI fiber-tract cholesterol (as in d). n = 4 per group (ST 4, 4, 3, 4); shape, sex (snRNA-seq, ST) or slide (MALDI). ANOVA and brackets as in d (block, sex for snRNA-seq and ST, slide for MALDI). a–d, MALDI mass spectrometry imaging, one caudal section per animal, second cohort (APOE3 n = 4, APOE4 n = 3 per age). Pixel-level MAST (c), discovery only; per-animal linear models (c) and two-way ANOVA (d, e), nominal *P*. Regions: Methods (Supplementary Table 10d). Statistics for every test are in Supplementary Table 2.

### APOE4 raises ethanolamine phospholipids in young mice, and limbic cholesterol declines with age in APOE4 but not in APOE3 mice

The higher sterol-synthesis transcripts in APOE4 glia and aging APOE4 neurons could reflect higher cholesterol content or compensation for lower cholesterol. To distinguish the two, we imaged lipids by matrix-assisted laser desorption/ionization (MALDI) mass spectrometry in a second cohort of 14 sections (young 6 to 9 months, old 15 to 18 months; Fig. 8; Extended Data Fig. 10). Because cholesterol ionizes poorly in MALDI, we derivatized each section on-tissue with betaine aldehyde, which adds a permanent charge to cholesterol and enables its ionization and detection^38^, and acquired each section once. In this single acquisition, cholesterol and ethanolamine phospholipids were detected as betaine-tagged ions, and hexosylceramide and sphingomyelin as native ions, in seven regions drawn on each section and in the whole section (Fig. 8a,b; Extended Data Fig. 10a,b,d,f).

We found that the betaine-tagged ethanolamine-phospholipid signal was higher in the APOE4 brain. This signal is a 21-ion family of phosphatidylethanolamine, its ether form, and lyso-phosphatidylethanolamine (Extended Data Fig. 10c). Per animal, the signal was higher in APOE4 across the whole section in young mice (+0.42 log2; 95% confidence interval +0.22 to +0.61; *P* = 0.0014), in old mice (+0.21; *P* = 0.039) and in young fiber tracts (+0.57; *P* = 0.0085; Fig. 8c,d). The derivatization yield did not differ between genotypes, so the labeling reaction does not explain this difference (Extended Data Fig. 10e). The transcript data were consistent with this result, because *Pcyt2*, which encodes the rate-limiting enzyme of ethanolamine-phospholipid synthesis^39^, was higher per animal in APOE4 telencephalic astrocytes at both ages (+0.38 and +0.76 log2; *P* = 0.045 and 0.004; Fig. 6g; Supplementary Table 4c).

Cholesterol declined with age in the limbic regions of APOE4 mice. At the pixel tier, cholesterol decreased from young to old APOE4 mice in entorhinal/piriform cortex (−0.85 log2) and amygdala (−0.39). Cholesterol did not change in the same regions of APOE3 mice (−0.04 and +0.02). In APOE4 mice, the per-animal estimates agreed in direction and were at least as large as the pixel-tier estimates (−0.92 and −0.67 log2; *P* = 0.063 and 0.068; Supplementary Table 10d). The entorhinal/piriform cortex and the amygdala are also the two spatial domains in which cholesterol-biosynthesis transcripts increased with age in APOE4 at both tiers (Supplementary Table 5a). Isocortical cholesterol, by contrast, decreased with age in both genotypes (−0.27 and −0.21 log2), and in fiber tracts we detected no difference in cholesterol between genotypes in young mice or between ages in APOE4 (Supplementary Table 10d).

We also imaged two sphingolipids. Hexosylceramide was higher in APOE4 across the section at both ages per animal (+0.35 and +0.33 log2; *P* = 0.015 and 0.020) and did not change with age in either genotype. In fiber tracts, it was higher in APOE4 across the two ages (two-way ANOVA, genotype P = 0.028; Fig. 8c,d). Sphingomyelin did not differ between genotypes or ages across the section (Fig. 8c,d; Supplementary Table 10d).

Finally, to relate sterol synthesis to tissue cholesterol, we examined the sterol-synthesis module of four glial cell types and of the fiber tracts alongside fiber-tract cholesterol (Fig. 8e). The module was higher in APOE4 OPCs at both ages, but not in the fiber tracts of the ST data (−0.06 log2 at both ages). Because cholesterol declined where its synthesis transcripts increased, the data favor a compensatory increase in synthesis over a higher cholesterol content.

## Discussion

APOE4 changes the brain long before Alzheimer’s disease begins, but where and when these changes occur is a major knowledge gap. Our multimodal approach enabled us to resolve them by region, cell type and age, and to relate transcripts to lipids and protein in the same regions. We found that APOE4 alters the brain in young and old mice, and that its effects differ by age, region and cell type. Young APOE4 glia expressed more cholesterol-synthesis and apolipoprotein genes, although the brain did not have more cholesterol. With age, APOE4 white matter lost myelin transcripts, and APOE4 neurons showed an exacerbated response to aging. Together, our data suggest that APOE4 glia compensate for a limited supply of lipids early in life, and that this compensation becomes insufficient as the brain ages.

The earliest and most consistent APOE4 difference in our data was in the lipid-handling glia. In culture, human APOE4 astrocytes synthesize more cholesterol, accumulate it in their lysosomes^12^ and secrete more of it^40^, although one study of isogenic astrocytes found the opposite^41^. Whether cholesterol synthesis increases in the glia of the intact APOE4 brain, and whether tissue cholesterol increases or decreases with it, had not been tested. We found higher cholesterol-synthesis transcripts in APOE4 oligodendrocyte precursors at each age and in APOE4 astrocytes when the two ages were combined, along with higher activity of the *Srebf2* regulon, which controls these genes. In wild-type and APOE knock-in mice, cholesterol-synthesis transcripts in cortical astrocytes decrease between young adulthood and two years of age^25,42^, whereas between 6 and 18 months SREBP-driven gene expression increased in APOE4 telencephalic astrocytes in our data. In a second cohort, we found that cholesterol declined with age in the APOE4 amygdala and entorhinal/piriform cortex, the two regions in which cholesterol-biosynthesis transcripts increased. This decline suggests that synthesis increases to compensate for a decreased supply, as expected if APOE4 delivers sterol less efficiently^4^.

APOE4 glia also expressed more apolipoprotein transcripts, with *APOE* and *Clu (also known as Apoj)* higher in astrocytes and *Apod* higher in oligodendrocytes. We propose that these increases are a second compensatory response to less efficient lipid delivery, as reported for APOD in APOE-deficient mice^43^. Blanchard et al.^13^ found cholesterol accumulating in APOE4 oligodendrocyte somata, which is also consistent with less cholesterol reaching myelin. While lipid profiles of whole APOE4 mouse brain showed no major differences from APOE3^44,45^ (as expected if the difference in cholesterol is confined to particular regions), we found discrete anatomical patterns of lipids by mass spectrometry imaging.

CLU protein followed its transcript late and only in part. The *Clu* transcript was higher in APOE4 astrocytes at 6 months, whereas CLU protein was modestly higher only in old APOE4 mice, mainly in fiber tracts and non-telencephalic regions. Two explanations are possible. A great portion of CLU is secreted, so the protein associated within astrocytic cell bodies may not reflect its total synthesis, and the astrocyte subtypes do not correspond to single anatomical compartments. Alternatively, a sustained demand for lipoprotein synthesis may become detectable as protein only with age. Our two ages place the transcript difference before the protein difference, which favors the second explanation without excluding the first.

A limited sterol supply may also explain the higher levels of the two lipids observed in the APOE4 brain. The first is the ethanolamine-phospholipid signal, the synthesis of which is under sterol control. Sterols suppress the transcription of *Pcyt2* together with that of *Hmgcr*^39^, and we found *Pcyt2* higher in APOE4 telencephalic astrocytes at both ages. The response to low sterol that increases cholesterol-synthesis transcripts may also increase the synthesis of ethanolamine phospholipids. In our data, ethanolamine phospholipids accumulate whereas cholesterol does not, as expected if cholesterol is the lipid in short supply. Ethanolamine plasmalogens increase with age in most regions of the wild-type mouse brain^46^, and we found the ethanolamine-phospholipid signal increasing with age in APOE3 mice. In this lipid class, the young APOE4 brain resembles the aged APOE3 brain in our data. Plasmalogens are depleted early in Alzheimer’s disease^47^, so APOE4 without pathology does not recapitulate that loss.

The second lipid is hexosylceramide, which we found to be higher in the APOE4 brain sections at both ages. The ions measured have chain lengths and hydroxylation typical of myelin galactosylceramide. MBP and CNP protein were also higher in the APOE4 thalamus and hypothalamus. Taken together, two measurements in two cohorts indicate more myelin components in parts of the APOE4 brain. Cholesterol, the most abundant myelin lipid, was not higher. The APOE4 brain holds more hexosylceramide and myelin protein relative to cholesterol, which suggests that the proportions of myelin lipids have changed. The higher hexosylceramide agrees with the sphingolipid-metabolism program, which ranked above background in most APOE4 cell types, and with two studies of mice that express human APOE4, in which myelin lipid content was higher^48,^ and several hexosylceramide species were higher in the aged entorhinal cortex^49^. Given that the enzymes that make galactosylceramide (*Ugt8a*, *Fa2h*, *Cers2*) were not detectably higher in APOE4 oligodendrocytes, increased synthesis per cell is unlikely, and slower lysosomal breakdown is a possible cause, as APOE4 astrocytes, oligodendrocyte precursors, and oligodendrocytes expressed higher levels of endolysosomal transcripts in our data. The same study of the APOE4 entorhinal cortex found higher bis(monoacylglycerol)phosphate, a lipid that accumulates when lysosomal breakdown is slow.

The young APOE4 brain may reach a mature myelin state earlier. In young APOE4 mice, the ethanolamine-phospholipid signal and the oligodendrocyte maturation index were at the level of old APOE3 mice. Neuronal activity promotes oligodendrocyte maturation and myelination^50^, and activity-regulated genes were higher in young APOE4 neurons in our data. We propose that neuronal hyperactivity and early myelin maturation are linked, and that our two ages capture a state in transition, from accelerated maturation at 6 months to the loss of myelin transcripts at 18 months.

We found an aging phenotype in APOE4 white matter by 18 months. Myelin transcripts decrease with age in wild-type fiber tracts^14^, and wild-type mice lose oligodendrocytes in old age^16^. In our data, this loss was already present in APOE4 fiber tracts at 18 months. Mok et al.^48^ and Cheng et al.^51^ found fewer oligodendrocyte-lineage cells in mice expressing human APOE4, consistent with the loss of *Olig2* transcript we observed. We found that fiber-tract cholesterol and hexosylceramide were maintained over the same interval, so the white-matter alteration appears in transcripts before it appears in lipids. Myelin proteins turn over slowly, and Li et al.^52^ found that they increase with age more than their transcripts do, so the transcript loss we found may also precede a loss of myelin protein. In our immunohistochemistry, MBP declined with age in both genotypes and was not lower in APOE4 than in APOE3, which agrees with this order of events. Qiao et al.^25^ found myelin integrity to be impaired in both APOE3 and APOE4 mice at 22 months, and preserved in APOE2 mice. Together with our finding at 18 months, their result suggests that white matter is affected in APOE4 mice before it is affected in APOE3 mice. Importantly, the human APOE knock-in mice used in Qiao et al. are constructed differently from those used in our study and also differ in brain APOE abundance and gene expression^53^. Thus, an effect of APOE genotype on white-matter aging has now been found in two independent models. This loss may be a consequence of the limited lipid supply, because oligodendrocytes depend on astrocyte lipids^11^. We therefore propose that white matter ages earlier in APOE4 than in APOE3 mice.

The largest effect of APOE4 on aging was in neurons, in which about three times as many genes changed with age as in APOE3 neurons. The aging genes shared by the two genotypes were 25 times more numerous than expected by chance and changed in the same direction, and no gene showed a genotype × age interaction per animal, indicating that the two genotypes differ in the extent of neuronal aging rather than in its direction. The shared direction extends to the proteome, as Li et al.^52^ found in bulk cortex that most proteins that change with age change alike in APOE2, APOE3, and APOE4 mice. In glia, we found the opposite pattern, with fewer aging genes in APOE4 than in APOE3. Because APOE4 glia already differ from APOE3 glia at 6 months, we propose that part of the glial response to aging is already engaged in the young APOE4 brain.

The excess of aging genes in APOE4 neurons was present across the brain and was largest in the amygdala. Tabuena et al.^18^ found hippocampal hyperexcitability that depends on neuronal APOE4 and interpreted it as accelerated aging, and Nuriel et al.^17^ recorded hyperactivity in the entorhinal cortex of aged APOE4 mice. Our finding across the amygdala, cortex, hippocampus, thalamus, and striatum indicates that this hippocampal phenotype is part of a brain-wide effect. Vesicle-release genes and GABA-receptor genes at the discovery tier accounted for a larger share of the APOE4 aging DEGs, and activity-regulated genes were higher in young APOE4 hippocampal and isocortical neurons. Li et al.^52^ also found synaptic transmission proteins to be more abundant in the APOE4 cortex. We propose that these genes are the transcriptional correlates of hyperexcitability, with the elevation of inhibition as a homeostatic response, and that hyperexcitability extends beyond the hippocampal formation to the isocortex. APOE4 knock-in mice also show mild deficits in spatial learning and contextual fear conditioning^54^, tasks that depend on the hippocampus and amygdala, where we found the largest neuronal aging responses. Altered neuronal activity and behavior are functional outputs consistent with the molecular phenotype we found, and they suggest that the larger aging response is detrimental.

APOE4 neurons increased cholesterol-synthesis transcripts with age, consistent with a limited glial supply. Neurons depend on glial cholesterol for mature synapses but retain their own synthesis^34,55^, and the model of Li et al.^56^ predicts de-repressed neuronal cholesterol synthesis under APOE4. In our data, these transcripts increased with age in ten APOE4 neuron types and in no APOE3 neuron type. Tissue cholesterol in the isocortex decreased with age to a similar extent in both genotypes, but only APOE4 neurons responded with higher synthesis transcripts. The same loss thus elicited a synthesis response only under APOE4, which points to the delivery of cholesterol to cells and not to its abundance in the tissue.

The energy program was the one program in which we found that APOE4 changed the direction of aging. Its transcripts ranked higher in the young APOE4 brain and lower in the old, a reversal that studies of a single age could not detect and that may explain why reports at a single age in APOE4 mice disagree on the direction of the change^20,23,57,58^. Human APOE4 carriers show a similar course. In young adult carriers, electron-transport-chain protein is higher while cytochrome oxidase activity is lower^59,60^, and in human hippocampus oxidative-phosphorylation genes are higher in mild cognitive impairment and lower in Alzheimer’s disease^61^. In cultured human astrocytes, APOE4 traps cholesterol in lysosomes, and this trapping impairs oxidative phosphorylation^62^, thereby linking the energy program to the cholesterol response. Li et al.^52^ found energy-metabolism proteins to be lower in the cortex of APOE4 mice than in APOE3 or APOE2 mice from 3 to 24 months. Together with the higher transcripts that we found at 6 months, their finding suggests that transcription of the energy program increases while its protein abundance is low. We propose that oxidative phosphorylation transcripts increase early under APOE4 as compensation and decrease later as it fails. The higher FDG uptake in 15-month-old APOE4 mice^63^ is consistent with a shift toward glycolysis at later ages.

Several of the early APOE4 differences we found are increases, in glial sterol-synthesis and apolipoprotein transcripts, in the energy program and in activity-regulated genes. The cholesterol decline supports a compensatory role for the increase in sterol-synthesis transcripts, and we propose that the increases in the energy program and in synaptic genes are also compensatory responses that, if sustained, may become detrimental. Protective APOE variants may act on these early responses. The Jacksonville variant (V236E) increases APOE lipidation^64^, and the Christchurch variant (R136S) protects against APOE4-driven pathology in mice^65^. Whether either variant prevents the early APOE4 responses that we found remains unknown. Our data suggest that interventions aimed at the lipid supply of the APOE4 brain would act on its earliest changes, and that they would be most useful in young adulthood, before the compensation fails.

## Methods

### Conventions for figures and statistics

ST, Visium spatial transcriptomics; snRNA-seq, single-nucleus RNA sequencing; MSI, MALDI mass spectrometry imaging; APOE3 and APOE4, homozygous APOE3/3 and APOE4/4 knock-in mice; young, 6 months; old, 18 months; CAS, common aging signature; NES, normalized enrichment score; FDR, Benjamini–Hochberg false-discovery rate. Spatial-domain and cell-type abbreviations are defined in the legends of Figs. 1 and 2. Box plots show the median and interquartile range with whiskers at 1.5 × the interquartile range unless a legend states otherwise, and every panel shows individual animals. Where genotypes are compared, APOE3 is shown in blue and APOE4 in orange. Where ages are compared, young is shown in green and old in purple. Every MAST and edgeR^66,67^ model included sex as a covariate, and the MALDI per-animal models included slide as a covariate. The unit, covariates, test, sidedness, correction, effect size, and exact *P* value for each test are in Supplementary Table 2.

### Study design

#### Cohorts and assay arms

We designed the study so that every modality could be compared at the same coronal level. ST, snRNA-seq and immunohistochemistry were performed on the same 16 mice, and MSI on an independent cohort from the same colony. Two cohorts of homozygous humanized APOE3/3 and APOE4/4 knock-in mice (APOE3, B6.Cg-Apoe<em2(APOE*)Adiuj>/J, stock 029018, The Jackson Laboratory; APOE4, B6(SJL)-Apoe<tm1.1(APOE*4)Adiuj>/J, stock 027894; both generated on the C57BL/6J background, the APOE3 allele by CRISPR editing of the APOE4 knock-in allele)^68^ of both sexes, at 6 months (young) and 18 months (old), were drawn from one colony. In the first cohort, ST and snRNA-seq were performed on adjacent slices of the same animals. The ST data comprise 15 mice after the exclusion of one section (APOE3 young *n* = 4, APOE3 old *n* = 4, APOE4 young *n* = 3, APOE4 old *n* = 4; 8 female, 7 male), with one section per mouse, and the snRNA-seq data comprise 16 mice (*n* = 4 per group, two females and two males in every group). The second cohort, used for MSI, comprised 16 mice across four slides, of which 14 sections were analyzed (APOE3 *n* = 4 and APOE4 *n* = 3 per age group). The design is cross-sectional, and the mice carry no amyloid or tau transgene. The sample size equals or exceeds that of published spatial and single-nucleus studies of APOE knock-in mice^18,69^. Animals were not allocated to groups, because genotype and age define the groups. Mice were housed four per cage (Allentown NexGen MAX cages) at 20 to 26 °C and 30 to 70% humidity on a 12-h light/12-h dark cycle (lights on at 06:00), with food (Teklad Global 18% Protein Rodent Diet 2018, Inotiv) and water ad libitum. All procedures were approved by the Institutional Animal Care and Use Committee of the University of California, San Francisco (protocol AN197431).

#### Unit of inference

The animal is the unit of inference, with one section per animal in ST and in MALDI. We tested contrasts at two tiers. In the discovery tier, we tested each gene, gene set, or lipid ion per spot, per nucleus, or per pixel. In the confirmation tier, we summed counts per animal (pseudobulk) and tested the same contrast with edgeR. A gene was confirmed when its per-animal *P* was < 0.05 and its direction matched the discovery tier. A gene set reached the pseudobulk-ranked tier when fgsea^70^ on the per-animal pseudobulk ranking agreed with fgsea on the per-cell ranking. MALDI values were tested per animal with linear models that included slide as a blocking factor.

#### Two-tier testing

We required two tests for every reported gene and gene set. The per-cell test identified candidates with high sensitivity, and the per-animal test confirmed them with the animal as the unit of inference^31,32,71^, following the two-test rule of Mathys et al.^36^. This design uses three or four animals per group, whereas comparable spatial and single-nucleus studies have profiled one or two^14,23^. Genes were confirmed by the pseudobulk test and gene sets by the pseudobulk ranking, for which we also report the animal-relabeling *P*. We centered the per-cell coefficients to calibrate the discovery tier (in young thalamus, the number of Visium DEGs changed from 195 to 43). Confirmation rates are reported by modality (Fig. 1f, 218 of 1,056 discovery DEGs; Fig. 2b, 1,362 of 3,265 young and 1,780 of 3,835 old; Fig. 4a, 259 of 740 APOE3 and 869 of 2,232 APOE4). Program scores (except the Fig. 1h energy score, which is descriptive), aging geometry, deconvolution shares, and MALDI region values were tested per animal only, by exact relabeling of animals or by linear models on per-animal values, and no per-cell discovery tier is reported for these readouts. Each MALDI slide contains one section of every group, acquired in a fixed order, and MALDI pixels (50 µm) measure lipid abundance at tissue scale. Each modality and cohort was tested separately, and agreement of direction across them is reported descriptively.

### Tissue collection and sectioning

Mice were euthanized following the standard procedures of the approved animal protocol and perfused with saline, and the brains were removed and divided along the midline. One hemibrain was flash-frozen and embedded in optimal cutting temperature (OCT) compound for cryosectioning (ST and snRNA-seq), and the other was fixed in formalin and embedded in paraffin for immunohistochemistry. All ST animals were profiled at a single, anatomically matched coronal plane (about bregma −1.6 mm) chosen because it contains dorsal hippocampus, several thalamic nuclei and the reticular nucleus, basolateral amygdala, lateral hypothalamus, caudoputamen, isocortex, entorhinal and piriform cortex, medial habenula and the connecting fiber tracts on one section. This allowed us to compare regions within the same section and animal, at the same plane across genotypes and ages. Thirteen of 15 sections contain all 12 spatial domains. Sections were cut at 10 µm thickness, one per capture area, on five Visium slides (A to E). For MALDI, 12-µm coronal sections of fresh-frozen tissue, without embedding medium, were thaw-mounted on indium tin oxide-coated slides, one caudal section (the analyzed section, at the level of the ST plane) and one rostral section per animal. Tissue for snRNA-seq was taken from slices adjacent to the ST section of the same animals at 70 µm and stored at −80 °C until nuclei isolation.

### Visium spatial transcriptomics

#### Libraries, sequencing and quality control

Sections were permeabilized for 20 min, and libraries were prepared with the 10x Genomics Visium Spatial Gene Expression Reagent Kit (v1, 6.5-mm capture areas) and sequenced on an Illumina NovaSeq X to a target depth of 50,000 read pairs per spot. Reads were aligned with Space Ranger 2.0.1 (10x Genomics) to the mouse mm10 reference (refdata-gex-mm10-2020-A). *APOE* reads of the humanized locus are counted against the mouse *Apoe* annotation and are reported as *APOE*. Spots under tissue were kept when they had more than 350 detected genes and less than 40% mitochondrial reads, with no UMI threshold, and mitochondrially encoded genes were excluded from all differential-expression analyses.

#### Section exclusions

We processed one section from each of the 16 mice, and one young APOE4 male section was excluded before analysis because it formed two BANKSY clusters that no other section shared. The analysis included the remaining 15 sections, one per mouse (APOE3 young *n* = 4, APOE3 old *n* = 4, APOE4 young *n* = 3, APOE4 old *n* = 4; 8 female, 7 male) and 33,889 spots. Four sections were on slide E, which was tested as a covariate for the gene-module values of Fig. 8e (Supplementary Table 1e).

#### Spatial domains

We clustered the spots of all sections jointly with BANKSY^72^ (SeuratWrappers RunBanksy with lambda = 0.3 and k_geom = 6) on 3,500 features without mitochondrial or ribosomal-protein genes, computed 30 principal components, integrated sections with Harmony, and clustered at resolution 0.4 on 20 Harmony dimensions. This gave 18 clusters, and we assigned each cluster to a spatial domain by one canonical marker and its anatomical position. The 12 spatial domains are isocortex, hippocampal formation, entorhinal and piriform cortex, basolateral amygdala, caudoputamen, hypothalamus and lateral hypothalamic area, medial habenula, thalamus, thalamic reticular nucleus, fiber tracts (white matter), meninges and choroid plexus. For statistics, we summed thalamic reticular nucleus counts across the thalamus, yielding 11 tested spatial domains. Aging contrasts cover 10 spatial domains, because the medial habenula did not reach 20 spots in at least two animals of each group. Throughout, cortical refers to the isocortex, limbic refers to the hippocampal formation, entorhinal and piriform cortices and amygdala, and subcortical refers to the caudoputamen, thalamus, habenula, hypothalamus, and midbrain. Among neuron types, piriform and entorhinal excitatory neurons belong to a cortical class in the taxonomy and are grouped with cortical neurons, limbic refers to the hippocampal and amygdalar types, and telencephalic and non-telencephalic astrocytes follow the Allen classes^33^.

#### Cell-type deconvolution

We ran cell2location^73^ (version 0.1.5 with scvi-tools 1.3.3; reference regression for 250 epochs with animal as batch; spatial model with N_cells_per_location = 8 and detection_alpha = 20 for 3,000 epochs; posterior from 1,000 samples) with a 24-group reference built from the snRNA-seq data on a random 400-spot subsample per section plus one section in full (8,217 spots). As a composition check defined in advance, we computed the Spearman correlation across groups between each group’s median share of deconvolved signal over the 15 sections and its median share of snRNA-seq nuclei over the 16 mice. The correlation was below the preset threshold, and we used signature shares to locate cell types and not to estimate cell numbers. Genotype differences in per-section mean share were tested within the spatial domain and by age using exact relabeling of sections. A comparison was not tested when fewer than two sections of a group had ≥ 10 deconvolved spots.

### Single-nucleus RNA-seq

#### Nuclei, libraries and sequencing

Nuclei were isolated from the frozen sections on a Singulator (S2 Genomics) with a nuclei isolation cartridge and the Single-Shot Low Standard Nuclei Isolation V2 program with two disruption steps, in a low-detergent lysis buffer with RNase inhibitor. Nuclei were filtered, pelleted (350 × g, 5 min, 4 °C) and washed. Debris was removed with 20% Nuclei Debris Removal Reagent (S2 Genomics) at 300 × g for 15 min at 4 °C without brake. Nuclei were then resuspended in wash buffer, filtered through a 30-µm strainer and pelleted (300 × g, 5 min). In staining buffer (10 mM Tris pH 7.5, 146 mM NaCl, 1 mM CaCl2, 21 mM MgCl2, 2% BSA, 0.02% Tween-20 and 0.1 U µl−1 RNase inhibitor), nuclei were labeled per animal with one TotalSeq-B hashtag antibody (B0451 to B0454; anti-nuclear pore complex, clone MAb414, BioLegend) for 30 min at 4 °C, washed twice and pooled four animals per library. Pools were loaded on the 10x Genomics GEM-X 3′ Chip at 42,000 to 60,000 nuclei per pool and run on the Chromium X. Gene-expression and hashtag libraries were prepared with the Chromium GEM-X Single Cell 3′ Reagent Kit v4, sequenced on an Illumina NovaSeq X to a target depth of 60,000 read pairs per nucleus and processed with Cell Ranger multi 9.0.0 (10x Genomics) against the mm10 reference (refdata-gex-mm10-2020-A) (introns included, the Cell Ranger 9.0 default).

#### Library design

The 16 mice were run as four hashtag-multiplexed libraries, each containing two young and two old mice of one genotype, one animal per age and sex (libraries 1 and 3 APOE3, 2 and 4 APOE4), processed as two pairs. We applied three safeguards to the genotype contrasts. We removed ambient RNA (Processing, ambient RNA and doublets). We interpreted genes lower in APOE4 only when they remained after an adjustment for gene length, on which between-library MAST coefficients depend (DEG thresholds). We did not interpret programs that ranked below background. The ST data, in which every section is its own library, provide an independent test of genotype at the tissue level.

#### Processing, ambient RNA and doublets

We removed ambient RNA with CellBender^74^ (version 0.3.2, remove-background, false-positive rate 0.01, 100 epochs) and demultiplexed hashtags with HTODemux (positive quantile 0.90), keeping hashtag singlets, and removed the remaining doublets with scDblFinder (default settings, per animal). In one APOE3 pool, two hashtags yielded no assigned nuclei (one old female, one young male). Because the two animals were of opposite sex and the pool’s two working hashtags identified its other female and other male, we recovered their nuclei from the hashtag-negative fraction by transcriptomic sex (*Xist* against *Ddx3y*, *Uty*, *Eif2s3y* and *Kdm5d*), kept nuclei with ≥ 500 detected genes and < 5% mitochondrial reads, removed doublets with scDblFinder^75^ and removed nuclei in which the hashtag count of the pool’s other animal of the same sex exceeded the 95th percentile of the ambient distribution measured on the recovered nuclei of the opposite sex (3,519 and 3,174 nuclei retained). Sex was assigned from the hashtag for 14 mice and from the transcriptome for 2. We then applied one filter to the nuclei of all 16 mice (250 to 7,500 detected genes and < 7.5% mitochondrial reads), which left 45,032 nuclei (1,043 to 4,478 per mouse). Mitochondrially encoded genes were excluded from differential expression.

#### Integration and annotation

We normalized each sample with SCTransform v2^76^, selected 3,000 integration features, merged the samples, integrated them with Harmony^77^ across animals, and computed a UMAP and clusters (Seurat FindClusters, resolution 1.2). Every nucleus was mapped to the Allen whole-mouse-brain taxonomy^33^, release CCN20230722, with MapMyCells cell_type_mapper 1.7.2 (Allen Institute for Brain Science), and subclass labels were grouped into 37 cell types with an ordered list of rules, in which the first matching rule assigned the cell type (Supplementary Table 3e), 26 neuronal and 11 non-neuronal. Telencephalic (Astro-TE) and non-telencephalic (Astro-NT) astrocytes are taxonomic subclasses. The five interneuron subclasses (Pvalb, Sst, Vip, Lamp5, Sncg) form their own class. Oligodendrocyte-lineage stages are the MapMyCells subcluster labels (OPC 672, newly formed 92, myelinating 4,076 nuclei).

#### Composition controls

For Extended Data Fig. 3c, we tested per-animal cell-type proportions (snRNA-seq, 37 cell types). Per-section spatial-domain spot shares (ST, 12 spatial domains) were tested the same way and are reported in Supplementary Tables 2 and 3c (no comparison passed correction). Proportions use the 42,587 nuclei assigned to one of the 37 cell types, out of 45,032 (the 2,445 unassigned nuclei were excluded). Each count was transformed to the empirical logit log((*n* + 0.5)/(*N* − *n* + 0.5)), so the four cell type × animal combinations with no nuclei and the two section × spatial domain combinations with no spots took the pseudocount value. The estimate is the difference of group means with a Welch 95% confidence interval. *P* is from the exact two-sided relabeling of animals or sections (70 relabelings at four versus four, 35 at three versus four), and for the genotype × age interaction, genotype was relabeled within age (4,900 relabelings in snRNA-seq, 2,450 in ST). Benjamini–Hochberg adjustment covers the comparisons of the panel (185 and 60). The expected number of nominal results is the sum over comparisons of the null probability of *P* < 0.05.

### MALDI mass spectrometry imaging

#### Sections and slide layout

Sixteen mice (young 6.2 to 9.7 months, old 15.0 to 18.0 months; 6.2 to 9.1 and 15.1 to 18.0 months in the 14 analyzed) were sectioned on four slides (M1 to M4), each with one mouse of every genotype × age group and of one sex (M1 and M2 female, M3 and M4 male), and slide entered every per-animal model as a blocking factor. On every slide, the four sections were acquired in the same order (APOE3 young, APOE4 young, APOE3 old, APOE4 old), and a drift test is described under Yield and drift controls. The two APOE4 sections of slide M2 (one young and one old female, 9.7 and 15.0 months) were excluded before analysis under a signal-quality rule that was fixed before any readout was examined (peak count and total ion signal below 85% of the typical level of the slide), which left 14 sections (APOE3 *n* = 4 and APOE4 *n* = 3 per age). One rostral section per animal was imaged for the drift test.

#### Derivatization, matrix and acquisition

Slides were brought to room temperature in a sealed tube inside a desiccator for 20 to 30 min and dried under vacuum for 1 h. Sections were derivatized on tissue with betaine aldehyde (BA) following Mielczarek et al.^38^ (0.1% in acetonitrile:water, 2:1 v/v), applied with an HTX sprayer in 3 layers (flow rate 60 µl/min, speed 600 mm/min, track spacing 2 mm, nozzle height 25 mm)^78^ [reference for the BA–primary-amine imine]. BA adds to the 3β-hydroxyl of cholesterol to form a permanently charged hemiacetal ([M+BA]+, *m/z* 488.45) and condenses with the primary amine of phosphatidylethanolamine (PE), ether PE (PE O-) and lyso-PE (LPE) to form an imine ([M+BA−H2O]+, +84.08 Da relative to the neutral lipid), assigned from MS1 accurate mass. BA also reacts with hexosylceramide hydroxyls, so the HexCer [M+K]+ ion measures the unreacted fraction. α-Cyano-4-hydroxycinnamic acid (CHCA) matrix (5 mg/ml in acetonitrile:water, 1:1 v/v, with 0.2% trifluoroacetic acid) was applied after derivatization with the same sprayer in 10 layers (flow rate 60 µl/min, speed 1,200 mm/min, track spacing 3 mm, nozzle height 40 mm). Each section was acquired once, after derivatization, and ions detected in these spectra without the BA tag are called native ions. Spectra were acquired in positive-ion mode on a 7 T Bruker Fourier-transform ion cyclotron resonance (FT-ICR) mass spectrometer by standard MALDI (ftmsControl 2.3.0.59 and flexImaging 5.0) at 50 µm pixel pitch over *m/z* 401.4 to 3,000 in MS1 mode, with 500 laser shots per pixel at 2,000 Hz and 25% laser power, with external mass calibration [calibrant] applied unchanged to all four slides. After acquisition, the masses of each slide were corrected by the mean offset of that slide over seven lipid ions (+1.6 to +4.6 ppm). Each pixel covers tens of cells, so MALDI readouts are at tissue scale, comparable with the 55 µm Visium spots.

For the analysis, regions were drawn on every section by one investigator blind to genotype and age, on the optical scan and on within-section rank maps of four anatomy ions (SM 38:1;O2 [M+K]+, PC 38:6 [M+K]+, SM 34:1;O2 [M+K]+ and an ion at 478.33). The readout ions (BA-cholesterol, HexCer [M+K]+ and SM 36:1;O2 [M+H]+) were displayed for confirmation and were not used to place boundaries. Seven regions were drawn and analyzed (isocortex, hippocampal formation, thalamus, hypothalamus, fiber tracts, amygdala, and entorhinal and piriform cortex), and the whole caudal section was analyzed as an eighth unit. For analysis, we used a reconciled map, in which the drawn regions were adjusted with the lipid clusters of Extended Data Fig. 10a (computed without group labels). Within 100 µm of a drawn border, a pixel was assigned to the region of its cluster. This step relabeled at most 10% of a region per section (2.6% of all pixels). Results on the drawn map are reported alongside those on the reconciled map (Supplementary Table 10d). We excluded 2,139 pixels inside the sections, among them regular acquisition-dropout lattices on two young sections, leaving 120,528 pixels over the 14 sections. For display only, a two-pixel cut-edge rim is hidden, and dropout pixels are filled.

#### Features, normalization and per-animal models

Peak picking and alignment used in-house R code on the vendor centroid lists. After the slide offset correction, centroids over the mass-to-charge range 400 to 1,000 were pooled into 1-ppm bins, local maxima detected in ≥ 5% of pixels on every slide with a mass defect ≥ 0.15 were kept, features less than 4 ppm apart were merged and 13C isotopes were dropped, and the intensity of a feature in a pixel was the maximum centroid within ±3 ppm. This procedure gave 239 consensus features (*m/z* 403.5 to 987.6), annotated by accurate mass (≤ 3 ppm) as [M+H]+, [M+Na]+, [M+K]+, BA imines and their potassium salts, without tandem MS, so names give sum composition only. Per pixel, each ion was divided by the section mean of PC 34:1 [M+K]+, or of PC 34:1 [M+H]+ for ions detected as [M+H]+. The four readouts were read from the centroids within ±5 ppm of each ion after the slide offset correction. They were cholesterol ([M+BA]+), the ethanolamine-phospholipid family (21 ions, Ethanolamine-phospholipid family), HexCer as four [M+K]+ ions including 40:1;O3, and SM 42:2;O2 [M+H]+. The myelin-lipid index is the equal-weight mean of the cholesterol, HexCer, and SM 42:2 log2 values per animal and is descriptive. The per-animal value for a section and region is the log2 of the mean normalized intensity per pixel, with undetected pixels counted as zero, for features detected in every section. A region was evaluated in a section when it had ≥ 20 detected pixels. A readout was not tested in a region with fewer than 8 evaluable sections, or fewer than 2 in any group. A minimum of 10 evaluable sections gave the same results (Supplementary Table 10d). Per-animal contrasts were linear models (value ∼ group + slide, residual df 7 unless stated) with 95% confidence intervals from the *t* distribution, exact relabeling *P* for every comparison marked in the figures, and Benjamini–Hochberg adjustment across the eight units (seven regions and the whole section) within each readout × contrast. Displayed values are slide-adjusted. As a sensitivity analysis, we refitted each model with BA-cholesterol or PC 34:1 [M+H]+ as the denominator.

#### Unsupervised clustering

We normalized the 239 features within slide, regressed per-pixel adduct and detection-depth covariates out of each feature, ran principal component analysis, integrated pixels across slides and sections with Harmony, and clustered them with Leiden at resolution 0.8, chosen from a sweep by agreement with the drawn regions, without using group labels. Of the included pixels, 114,311 passed per-section pixel quality control and were clustered, giving ten clusters. A cluster was named after the drawn region that contained ≥ 50% of its pixels on the five high-depth sections (the sections of two slides outside the low-detection-depth set). Otherwise, it was labeled mixed, and a cluster that followed detection depth was labeled technical. Agreement is the Jaccard index between each drawn region and its pooled named clusters. The clusters were used to refine the boundaries of the drawn regions.

#### Ethanolamine-phospholipid family

An untargeted screen of the consensus peaks (per-pixel MAST discovery at FDR < 0.05 and |coefficient| ≥ 0.10, with per-animal limma confirmation at the 0.05 level and the same direction, on peaks detected in ≥ 30% of tissue pixels on every slide; the rule was set before any value was computed) identified a set of ions, and we defined the family as every screen peak with a BA-imine candidate of PE, PE O- or LPE, or its potassium salt, within 3 ppm, before computing the score. The 21 ions (14 imines, 7 potassium salts) deviate −1.2 to +3.3 ppm from theory on the listed *m/z* and within 0.62 ppm on the measured centroids. Accurate mass does not exclude isobaric [M+NH4]+ adducts of PC or PE for the imines, nor SM 44:9;O2 [M+Na]+ for *m/z* 849.5878, and alkyl and alkenyl PE O- forms are not resolved. The family score is the equal-weight mean of the 21 log2 ion ratios, with the seven-ion set of the original score and a median-centered version as sensitivity analyses. The drawn map, the reconciled map, and the reconciled map with the eight-section minimum are compared readout by readout in Supplementary Table 10d.

#### Yield and drift controls

The species-matched derivatization yield is BA-PE 40:6 over PE 40:6 per section in fiber tracts, and native PE is the summed fiber-tract intensity of the 15 native PE ions of the screen (PE 38:6, 40:7, 40:6, 40:4 and 42:9, all adducts) over the section mean of PC 34:1 [M+K]+. For the drift test, we regressed, over the 16 animals, the difference in whole-tissue family score between each animal’s caudal and rostral section on the hours separating the two acquisitions (−8.3 to +5.3 h), for each of the four readouts. The decision rule was set before the test and compared the implied drift over one between-animal gap with half the median step between consecutive caudal sections. The test was inconclusive, with an implied drift of −0.8 to +1.0 log2 across readouts.

### Immunohistochemistry

#### Staining and imaging

Formalin-fixed, paraffin-embedded hemibrains from the 16 mice profiled by snRNA-seq (two per genotype, age and sex) were sectioned at 10 µm next to the ST plane. To reduce autofluorescence, slides were photobleached under ultraviolet light for 48 h and then deparaffinized. Antigens were retrieved in 0.01 M citrate buffer (Sigma-Aldrich, C9999) in an autoclave at 105 °C for 20 min. Sections were washed in PBS containing 0.2% Tween (PBST) and blocked for 1 h in 10% normal donkey serum (Jackson ImmunoResearch, 017-000-121) in PBST. Sections were incubated overnight with primary antibodies diluted in the blocking solution. Astrocytes were stained with anti-CLU (Invitrogen, PA5-46931, 1:500) and anti-SOX9 (Abcam, ab185966, clone EPR14335-78, 1:1,000), and the oligodendrocyte lineage was stained with anti-MBP (Abcam, ab134018, 1:2,000), anti-CNP (Synaptic Systems, 355 004, 1:1,000) and anti-OLIG2 (R&D Systems, AF2418, 1:200). After washes in PBST, sections were incubated for 2 h with donkey secondary antibodies (Invitrogen, 1:500 each) against goat IgG (Alexa Fluor 647, A21447), chicken IgY (Alexa Fluor 568, A78950), rabbit IgG (Alexa Fluor Plus 488, A32790) and guinea pig IgG (Alexa Fluor 488, A17655). Nuclei were counterstained with Hoechst 33342 (Invitrogen, H3570, 1:5,000), and sections were mounted in ProLong Diamond Antifade Mountant (Invitrogen, P36961). To limit staining variability, each slide carried one section from each of the four groups, from mice of the same sex. Sections were imaged on a Leica SP8 confocal microscope with a 20× objective (numerical aperture 0.75) and the same settings for all groups. Two sections stained for CLU (one young APOE3 and one young APOE4) were excluded because of signal quality, which left 14 mice for the CLU analysis.

#### Quantification

Images were analyzed in QuPath (version 0.7.0). Nuclei were segmented with Cellpose on the Hoechst channel, and SOX9-positive astrocytes and OLIG2-positive cells were identified with QuPath object classifiers. The isocortex, hippocampus, thalamus, hypothalamus, amygdala, medial habenula and fiber tracts were annotated manually on each section. For Figs. 6d and 7d, the hippocampus, thalamus, hypothalamus and amygdala were pooled into one subcortical and limbic compartment. In each channel, background was removed by subtracting a strongly blurred copy of the image (Gaussian sigma 40) from a lightly smoothed copy (sigma 0.5). For CLU, one threshold per region was applied to all animals, set at 1.2 times the noise of the pooled pixels of that region (median absolute deviation × 1.4826). A SOX9-positive astrocyte was classified as CLU-positive when at least 15% of its area exceeded the threshold of its region. For MBP and CNP, thresholds were set separately for gray matter and fiber tracts, multiplied by a scaling factor of 0.7 and 0.3, respectively, and applied to all animals. The positive area of each marker is the percentage of the pixels of a region above threshold. An OLIG2-positive cell was classified as CNP-positive when at least 25% of its nucleus exceeded the CNP threshold. The unit of inference was the animal. Values were log2-transformed and analyzed by two-way ANOVA with age, APOE genotype and their interaction as factors and the staining slide as a blocking factor (type II sums of squares for CLU, for which the design was unbalanced). Contrasts between groups were estimated from the same model and are reported only where the corresponding ANOVA term and the contrast both reached *P* < 0.05 without adjustment.

### Differential expression

#### Per-spot and per-nucleus models

We fitted the MAST hurdle model^79^ per spot or nucleus as zlm(∼ contrast + sex + CDR), where the contrast is genotype within one age or age within one genotype and CDR is the cellular detection rate. A gene was tested when detected in > 10% of spots or nuclei in both groups. Coefficients are natural-log, and *P* values are hurdle likelihood-ratio tests adjusted by Benjamini–Hochberg. In snRNA-seq, MAST was fitted where each group had ≥ 30 nuclei. The Astro-NT versus Astro-TE model included animal as a random effect, with genotype, sex, age, and CDR as covariates. For MALDI, pixels were modeled per region and contrast as zlm(∼ group + sex + pixel detection rate) for features detected in ≥ 5% of each group’s pixels, and a feature was considered significant at FDR < 0.05 and |centered coefficient| ≥ log2 1.15 (0.20 log2, 1.15-fold), the effect-size threshold used for the snRNA-seq DEGs. Features that met this threshold and the 0.5 log2 threshold are in Supplementary Table 10d.

#### Coefficient centering

Per-spot coefficients, and to a smaller degree per-nucleus genotype coefficients, carry a transcriptome-wide offset that per-animal pseudobulk fits of the same units do not. To calibrate the discovery tier against the per-animal tier, we centered each MAST coefficient on the median coefficient across all tested genes within each unit (spatial domain or cell type) × contrast, and left the MAST *P* unchanged. We used centered coefficients for the genotype DEG thresholds, the GSEA rankings of Figs. 1g, 2c, 3f, 5a, 6f and 7f, the heat-map tiles and the wild-type reference. The snRNA-seq aging DEG counts of Fig. 4a use uncentered coefficients. MALDI pixel coefficients were centered on the median of the 239 features in the same region and contrast. A Wald test re-referenced to the offset is reported in Supplementary Table 4.

#### DEG thresholds

The same rule applies to ST and snRNA-seq and to genotype and aging contrasts. A discovery DEG has MAST-adjusted *P* < 0.05 and |centered coefficient| > 0.1375 (natural log, fold change 1.147). A pseudobulk-confirmed DEG is a discovery DEG with per-animal edgeR *P* < 0.05 and the same direction. A gene with per-animal *P* < 0.05 that is not a discovery DEG is called per-animal only, and its direction is the per-animal log fold change. Mitochondrially encoded and ribosomal-protein genes are removed before MAST and before per-animal normalization, and the ribosomal protein S6 kinases are kept. One panel uses its own rule. In Fig. 3b, a dot marks spot-level FDR < 0.05 with per-animal *P* < 0.05 and the same direction, without a fold-change threshold, for ten genes chosen in advance. For Astro-NT versus Astro-TE, a DEG had adjusted *P* < 0.05, |coefficient| > 0.15, and detection > 25%. For the gene-length adjustment we regressed the centered coefficient on log10 gene length (EnsDb.Mmusculus.v79 spans) within each cell type × contrast, and a gene lower in APOE4 was considered robust to gene length when |residual| > 0.1375.

#### Nuclei-matched comparison

The larger number of aging DEGs in APOE4 neurons did not depend on the number of nuclei. APOE4 libraries held fewer neuronal nuclei than APOE3 libraries, and when we matched the number of nuclei per animal within each neuron type by subsampling, and repeated the per-animal pseudobulk confirmation on the matched nuclei, the difference remained (607 against 178 one-genotype pseudobulk-confirmed aging DEGs across the 26 neuron types, median of 20 subsamples). Rerunning the discovery test on the matched nuclei as well gave 419 against 28 (median of 3 subsamples).

#### Activity-regulated gene set

A fixed set of 22 activity-regulated genes (Fos, Fosb, Junb, Jun, Egr1, Egr2, Egr3, Npas4, Arc, Nr4a1, Nr4a2, Nr4a3, Bdnf, Dusp1, Ier2, Btg2, Gadd45b, Scg2, Vgf, Nptx2, Sik1, Per1) was compared between genotypes in all 26 neuron types with the per-animal tests of Supplementary Table 4. For the per-animal score, we averaged the gene-centered log2 counts per million of the set over the neuron types with at least 10 nuclei per animal and tested the genotype difference within age by exact relabeling of the eight animals and against 10,000 expression-matched random gene sets.

#### Gene sets

Gene sets came from the Gene Ontology biological process, Reactome and Hallmark collections (msigdbr 26.1)^80^ and from curated lists (Supplementary Table 6). Programs that combine several gene sets are scored as the mean normalized enrichment score of their sets. Per-animal scores of the energy, glycolysis, sphingolipid-metabolism and cholesterol-biosynthesis sets were computed with AUCell^81^ on pseudobulk profiles.

#### Regulon activity

For Figs. 5e and 6g and Extended Data Fig. 6, we scored transcription-factor regulon activity with decoupleR^82^ univariate linear models on CollecTRI mouse regulons^83^, on the same two tiers as the gene sets. The discovery tier scores each regulon on the centered per-nucleus MAST ranking of a population and contrast, with Benjamini–Hochberg adjustment within contrast and population, and the pseudobulk-ranked tier scores it on the per-animal edgeR ranking (P < 0.05 with the same direction). A regulon was scored when the transcript of its factor was detected in at least 10% of the nuclei of the population and at least five of its targets were in the scored universe. *Srebf2* is shown in every panel as a pre-specified reference. Regulators that shifted with APOE4 in nearly every cell type, including neurons (*Atf6*, *Creb1*, *Jun,* and *Tbp*), were classified as library-wide and are not interpreted. Relabeling of animals on per-animal activity and a leave-one-target-out analysis are in Supplementary Table 9.

#### Microglial state readouts

For Supplementary Table 8e, candidate state genes came from published signatures of homeostatic^84^, disease-associated^85,86^, white-matter-associated^87^, interferon-responsive^88,89^ and lipid-droplet-accumulating^90^ microglia, with border-associated macrophages^91^ as a control. A gene was kept when it was restricted to microglia in the snRNA-seq reference and microglia accounted for at least 70% of its expected tissue signal in every reported spatial domain. Counts were summed over the spots of each animal per spatial domain, and each readout is the log2 ratio of the state genes to a microglial reference gene.

### Astrocyte subtype analyses

Astro-TE and Astro-NT were contrasted per nucleus (MAST, Per-spot and per-nucleus models) and confirmed within animals by paired pseudobulk edgeR (Supplementary Table 8a). A cross-platform marker of Astro-NT required adjusted *P* < 0.05 in the same direction in snRNA-seq (Astro-NT versus Astro-TE) and in ST (thalamus versus isocortex), detection in > 50% of the subtype’s nuclei and in < 20% of the nuclei of every non-astrocyte type. For Astro-TE, the rule was applied in the opposite direction and required confirmation within animals, ≥ 5-fold expression above every non-astrocyte type and detection in ≥ 20% of spots. Territory maps show log2((gene + 0.5)/(pan-astrocyte core + 0.5)) per spot, where the core is *Ntsr2*, *Acsbg1*, *Lgi4*, *Cyp4f15*, *Pdzph1*, *Btbd17* and *Myorg*, scaled from the 40th to the 99th percentile, with the same ratio per animal and spatial domain centered within animal in the strips. The six radar sets contain 7 to 16 genes each, and no gene is in two sets. The cholesterol axis includes every mevalonate-to-cholesterol enzyme detected in ≥ 10% of the nuclei of either subtype and excludes regulators (*Srebf2*, *Scap*, *Insig1*), catabolism (*Cyp46a1*) and efflux genes. We excluded *APOE* from the lipoprotein set because the APOE locus is engineered in these mice. For Extended Data Fig. 7d we computed within each animal the Spearman ρ between *APOE* and 39 lipid-handling genes across astrocyte nuclei where both were detected in ≥ 3 nuclei, kept genes estimable in ≥ 8 of 16 animals and compared the median ρ with the 5th to 95th percentile of 200 expression-matched non-panel genes.

### Oligodendrocyte-lineage analyses

We computed Monocle3^92^ pseudotime on the 4,840 lineage nuclei (monocle3 1.4.27 on raw counts; 30 principal components, UMAP and a principal graph learned without partitions, rooted at the graph node nearest most OPC nuclei) and display the stage assignment and pseudotime as a visualization (Fig. 7a). We checked for a disease-associated oligodendrocyte signature with 15 markers (Supplementary Tables 2 and 6). The fiber-tract gene blocks of Extended Data Fig. 9a are 11 myelin genes, three lineage transcription factors ( *Olig1*, *Sox10*, *St18*), 13 cholesterol-synthesis and 11 sphingolipid genes.

### Ligand–receptor co-expression

Co-expression is the mean ligand log2(CPM + 1) in the sender astrocyte subtype multiplied by the mean receptor log2(CPM + 1) in the target cell type, from per-animal pseudobulks of old mice (*n* = 4 per genotype). We scored 16 astrocyte-to-excitatory-neuron pairs (lipoprotein, synaptogenic, axon guidance) across 13 neuron types and 19 astrocyte-to-glia pairs (lipoprotein, OPC and oligodendrocyte support, OPC guidance, microglial, protective) across four glial types (Supplementary Table 8b). A target cell type was included when ≥ 3 animals per genotype had ≥ 10 nuclei. A pair counted as expressed when the ligand reached about 5 CPM and the receptor ≥ 3 CPM, each within fourfold of the gene’s highest cell type. These thresholds were set in advance. For confirmation per animal, we compared the co-expression relative to expression-matched genes between genotypes by exact relabeling of the old animals at *P* < 0.05 with the same direction. The lipoprotein block is shown in Extended Data Fig. 7e.

### Sex

Sex entered every MAST and edgeR model and the Fig. 8e linear models as a covariate, and the MALDI models use slide, which coincides with sex. The snRNA-seq cohort has two females and two males per group, the ST cohort 8 females and 7 males (young APOE4, two females and one male), and the MALDI slides are two female and two male. With two animals per sex per group, sex was balanced by design and modeled as a covariate. For Extended Data Fig. 3a we halved the 16 animals in each of the 21 cell types with all 16 animals at ≥ 10 nuclei and correlated (Spearman ρ) the two half-cohort fold-change vectors (mean log CPM, 2 versus 2) for the sex split, the anti-sex split and the remaining run-balanced splits (eight in all), with intervals from gene resampling. For Extended Data Fig. 3b we modeled the Fig. 3e aging score per cell type, at its ≥ 20-nuclei minimum in the 13 cell types with all 16 animals, with genotype, age, sex and sequencing run (two levels) as terms. We report η² per term against a Beta(0.5, 7) null and effect estimates with 90% confidence intervals averaged over cell types in standard-deviation units, with a type-II sensitivity over all 18 Fig. 3e cell types.

### Statistics and reproducibility

#### Tests and effect sizes

MAST reports hurdle likelihood-ratio *P* with Benjamini–Hochberg adjustment and natural-log coefficients. edgeR reports nominal quasi-likelihood F-test *P* with log2 fold changes. fgsea reports gene-permutation *P* and NES adjusted within unit × contrast. Exact permutation tests enumerate all relabelings of animals (or sections) between two groups, are two-sided and use the difference of means or the statistic named in the legend. Linear models report 95% confidence intervals from the *t* distribution at the stated residual degrees of freedom and nominal *P*, with Benjamini–Hochberg adjustment only where a family is named (the 44 *APOE* tests of Fig. 1e, the eight units of each MALDI readout × contrast, the 48 tests of Extended Data Fig. 8d and the six of Fig. 7b). Allele × age interactions were tested by exact permutation under two stratified schemes (genotype relabeled within age, and age within genotype), 4,900 relabelings each, reporting the larger *P*. Chance expectations are the sum of each cell’s null probability. Cell-type-level correlations (Fig. 2d; Supplementary Table 7c) use Spearman ρ with cell types as the unit and Benjamini–Hochberg adjustment over the four tests of Fig. 2d and over the 14 tests across all cell types, and the within-type coupling of Fig. 2e is described under Program and module scores.

#### Permutation designs and smallest attainable P

Exact tests enumerate all relabelings of animals or sections. The two-sided *P* is the share of relabelings whose absolute difference is at least the observed one, counting the observed relabeling. Four versus four animals gives 70 relabelings and three versus four gives 35, each with a smallest attainable *P* of 0.029. Three versus three gives 0.10 and two versus four 0.067. The stratified interaction schemes use 4,900 relabelings (2,450 for the 15 ST animals). Gene-bootstrap intervals (2,000 resamples) describe variation among the genes of a vector.

#### Interval and P from different estimators

Where a confidence interval and a *P* value come from different estimators, the interval is Welch (or t-based, as stated) and the *P* is the exact relabeling test, and panel color follows the *P*.

#### Reproducibility

Software and versions are listed under Software. Resampling used fixed seeds (aging geometry 20260917). Every panel is produced by a script that writes its statistics to a log and a table, and all snRNA-seq analyses derive from the single 16-mouse object. The MALDI rules were fixed before computation. Seven elements were set during analysis (the 5% detection threshold, the pixel-level significance threshold, the SM and HexCer readouts, the fiber-tract ethanolamine-phospholipid readout, the clustering resolution, the cluster names and the eight-section minimum). MALDI regions were drawn blind to genotype and age, no other blinding was applied, and no animal was excluded beyond the sections stated.

#### Reporting summary

Further information on research design is available in the Nature Portfolio Reporting Summary linked to this article.

#### Software

R 4.4.3 with MAST 1.32.0 for the per-nucleus cell-type models; R 4.5.1 with MAST 1.33.0 (Astro-NT versus Astro-TE), edgeR 4.6.3, limma 3.64.3, fgsea 1.34.2, msigdbr 26.1, AUCell 1.30.1, decoupleR 2.14.0, monocle3 1.4.27 and Seurat 5.0.1.9001 [versions of Harmony, SeuratWrappers/BANKSY and scDblFinder]; Python 3.10 with cell2location 0.1.5 (scvi-tools 1.3.3), CellBender 0.3.2 and cell_type_mapper 1.7.2; Cell Ranger multi 9.0.0 and Space Ranger 2.0.1; ftmsControl 2.3.0.59 and flexImaging 5.0 (Bruker) for MALDI acquisition, with the centroid lists processed in R 4.5.1.

## Acknowledgements

This work was supported by grants from the National Institutes of Health (NIH) (P01AG002132 and R01AG082141 to C.C.). This work was also supported by funding from the UCSF Sandler Program for Breakthrough Biomedical Research (C.C.). J.L. was supported by the Alzheimer’s Association research fellowship (AARFD-24-1308438). We appreciate Dr. Man Wang from the Institute for Neurodegenerative Diseases at UCSF for guidance on mass spectrometry imaging. We thank Gizelle Taleno and Yumary Rubio for wet lab technical support.

## Author contributions

J.L. and C.C. conceived and designed the study. J.L. generated the spatial and single-nucleus transcriptomics data. J.L. and I.S. performed experiments for single-nucleus RNA-seq. J.L. and K.C. generated the MALDI mass spectrometry imaging data. M.B. prepared the sequencing libraries. G.P. and A.O. performed immunohistochemistry. G.P. and J.L. established the IHC image analysis pipeline and performed image quantification. J.L. performed all the multimodal data analyses, interpreted the results, prepared all figures and wrote the first draft of the manuscript. J.L. and C.C. revised the manuscript with input from all authors. All authors read and approved the manuscript.

---

**Extended Data Fig. 1.**
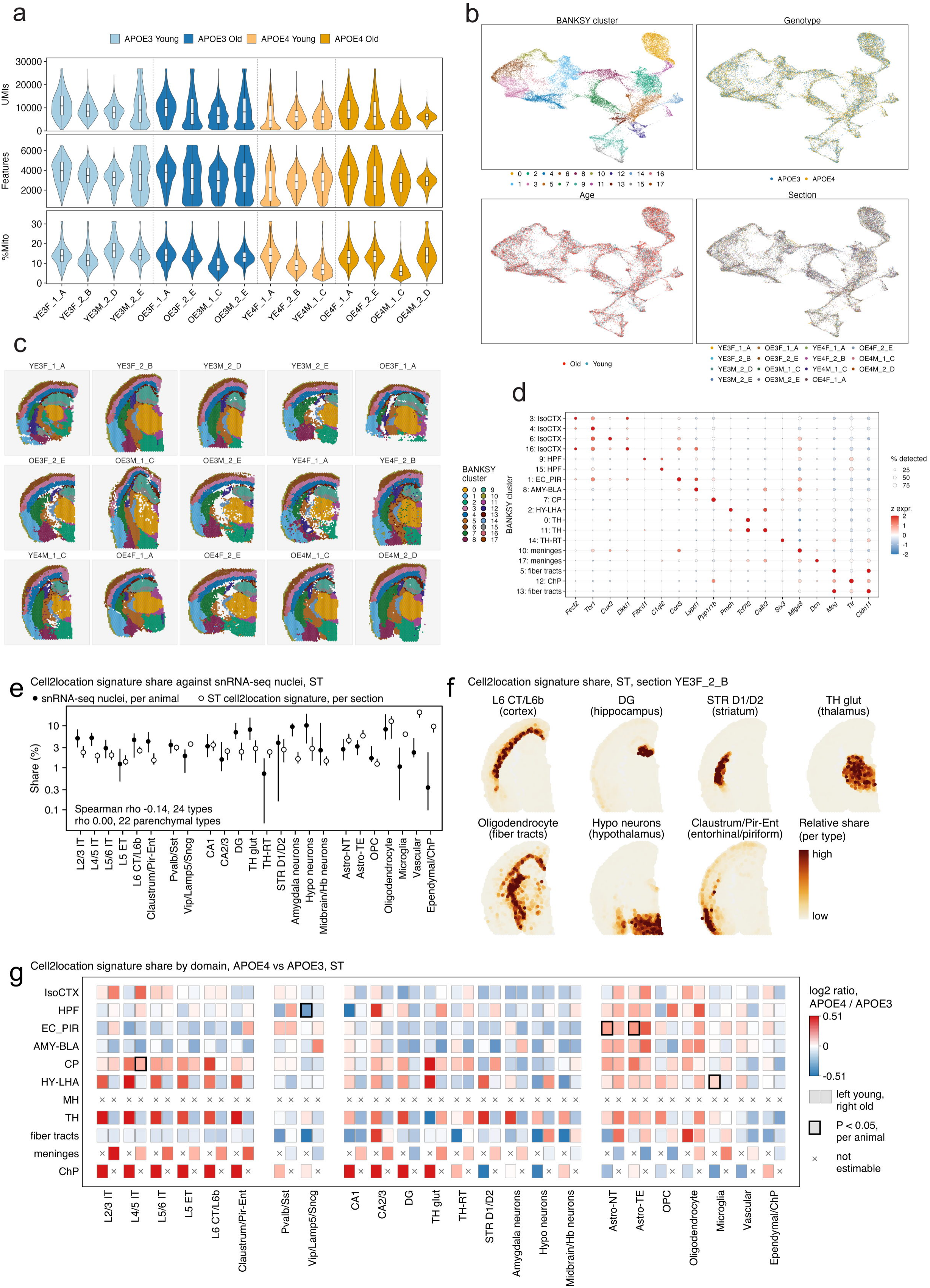
Spot quality and spatial-domain architecture are consistent across Visium sections, with deconvolved cell-type signatures localized to their anatomical regions. a, Unique molecular identifiers, detected genes and mitochondrial reads per section; fill, group; boxes, median and interquartile range (IQR); whiskers, 1.5 × IQR. b, UMAP of all spots colored by BANKSY cluster, genotype, age and section. c, BANKSY clusters on all 15 sections at tissue coordinates; common scale. d, One canonical marker per cluster; fill, z-scored mean expression; size, percentage of spots with the gene detected. The medial habenula forms no cluster, and the thalamic reticular nucleus is summed into thalamus for statistics. e, Share of deconvolved signal per cell2location reference group (open, median and range over 15 sections) beside its share of snRNA-seq nuclei (filled, 16 animals); log scale. The two rankings did not correlate (Spearman ρ = −0.14; 0.00 over the 22 parenchymal types), so signature shares are read as location and not as cell numbers. f, Seven signature maps on the one section deconvolved in full; color, share of deconvolved signal scaled within type from its 10th to 99th percentile. g, log2 ratio APOE4/APOE3 of the mean signature share per spatial domain and reference group, young (left bar) and old (right bar); color capped at ±0.51; black box, exact per-animal *P* < 0.05 (4 of 216 young and 1 of 216 old cells, against 5.5 and 4.8 expected by chance); cross, not estimable. Visium spatial transcriptomics (ST) of 15 sections, one per animal (APOE3 4 young and 4 old, APOE4 3 young and 4 old; 33,889 spots). Statistics for every test are in Supplementary Table 2.

**Extended Data Fig. 2.**
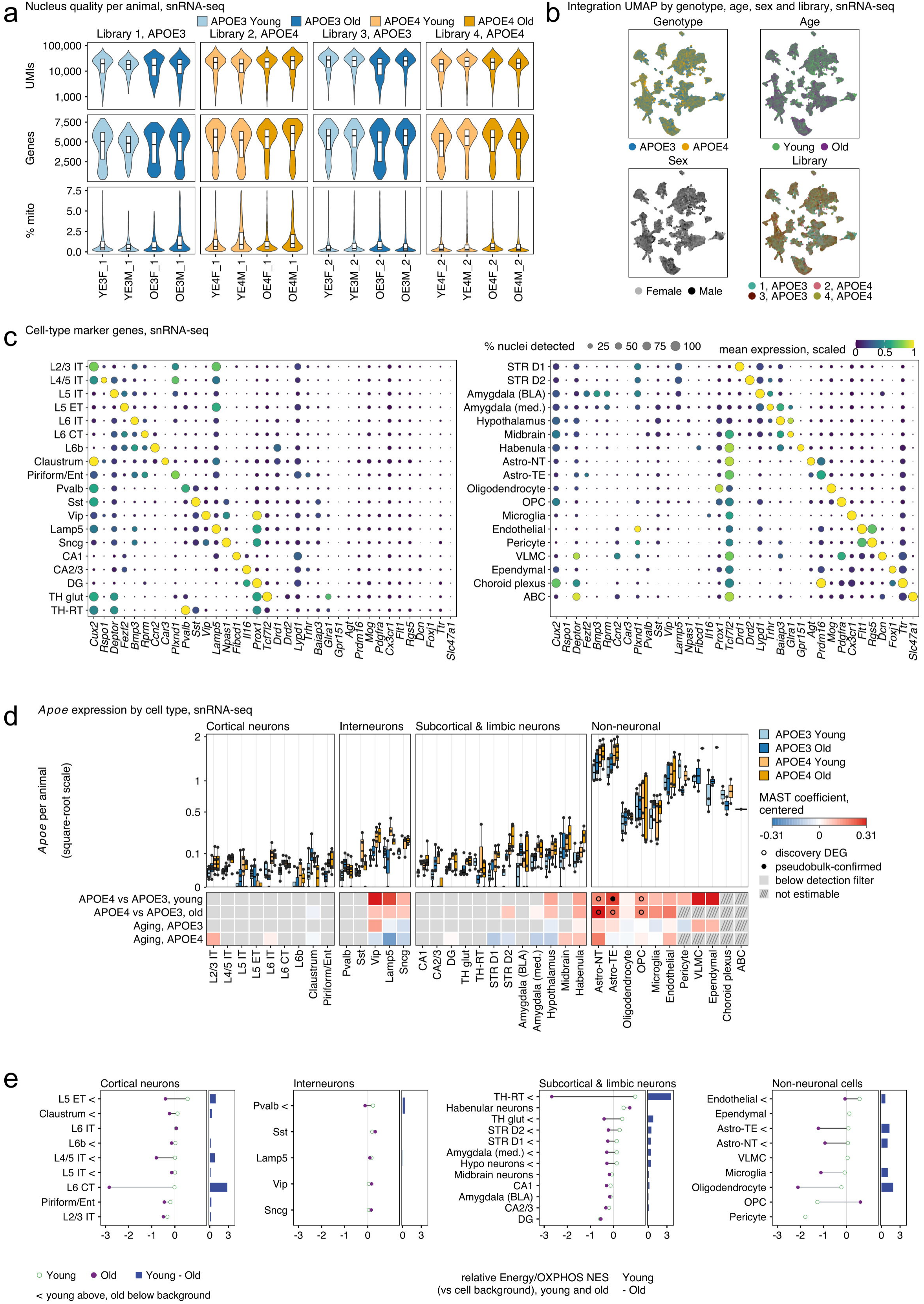
Nuclei from all 16 animals co-embed by cell type, and the energy program changes direction with age in APOE4 cell types. a, Unique molecular identifiers (log10), detected genes and mitochondrial reads per animal, by library; fill, group; boxes, median and IQR. b, UMAP of the integrated nuclei colored by genotype, age, sex and library. c, One marker per cell type (36 genes; Methods); size, percentage of nuclei expressing the gene; fill, mean expression scaled per gene. d, Top, per-animal mean *APOE* by cell type (animals with ≥ 10 nuclei of the type); boxes, median and IQR; whiskers, 1.5 × IQR; square-root scale. Bottom, centered MAST *APOE* coefficient in four contrasts (APOE4 versus APOE3, young and old; old versus young within APOE3 and within APOE4), capped at ±0.31; open circle, MAST adjusted *P* < 0.05; filled circle, also per-animal *P* < 0.05 with the same direction; gray, below detection filter; hatched, not estimable. All 10 discovery cells are higher in APOE4. e, Relative NES of the energy program per cell type, centered on the nine programs of Fig. 2c; open green, young; filled purple, old; bars, young minus old; "<", the 15 cell types above background when young and below it when old by direction. Single-nucleus RNA-seq (snRNA-seq) of 16 animals (n = 4 per genotype × age, 2 per sex), 45,032 nuclei in 37 cell types. Statistics for every test are in Supplementary Table 2.

**Extended Data Fig. 3.**
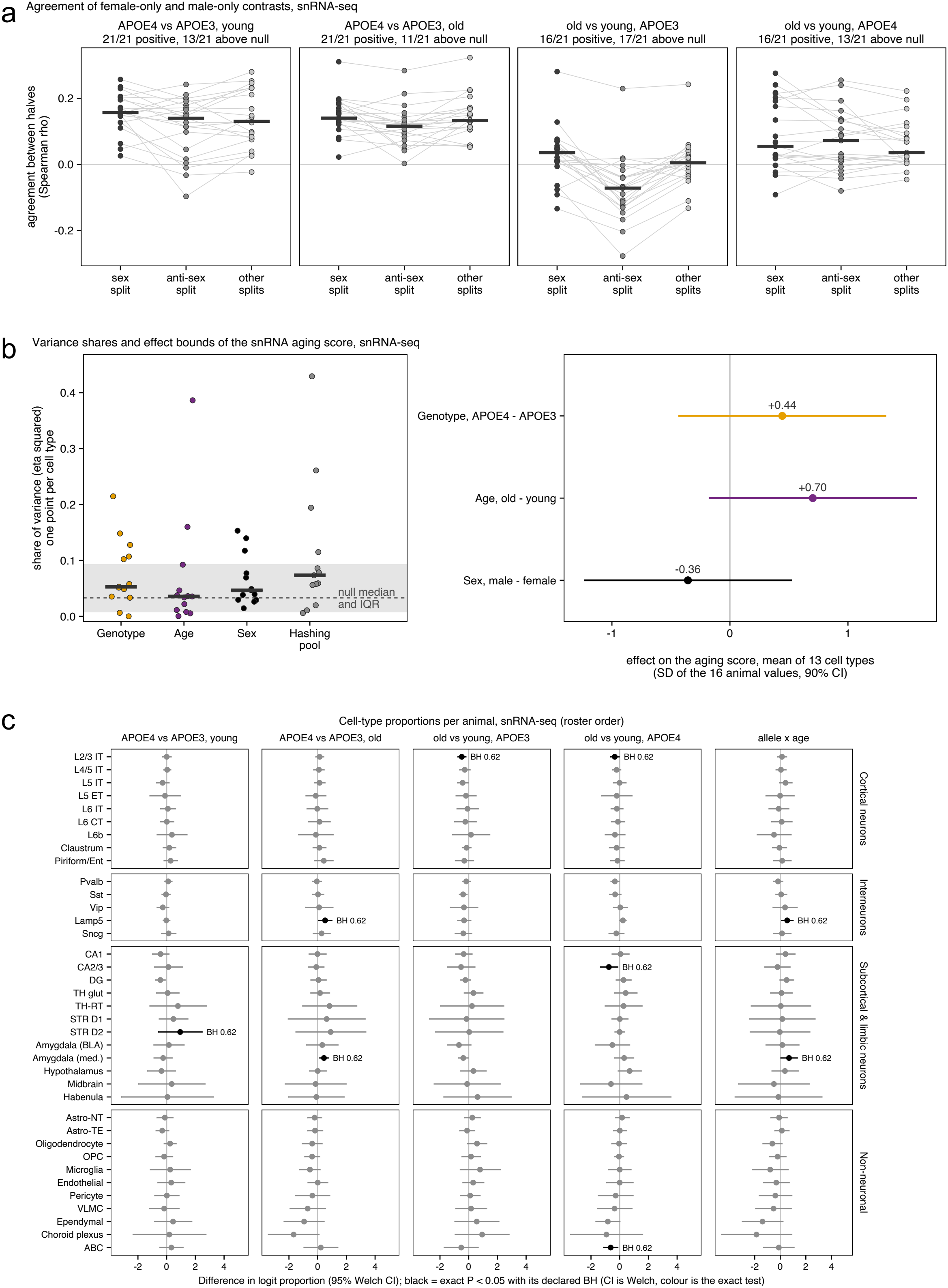
The snRNA-seq contrasts agree between sexes, and cell-type proportions do not change detectably. a, Spearman ρ between the fold-change vectors of two half-cohorts in 21 cell types and four contrasts, for the sex split, the anti-sex split and the remaining run-balanced splits; intervals from gene resampling. The sex split agreed as well as the other splits (median ρ, 0.04 to 0.16). b, Aging score of Fig. 3e in 13 cell types. Left, variance explained (η²) by genotype, age, sex and sequencing run against a Beta(0.5, 7) null. Right, effect estimates in standard-deviation units with 90% confidence intervals (sex, −0.36; −1.24 to +0.53). c, Difference in logit proportion of nuclei per animal with its 95% Welch interval in 37 cell types and five contrasts; orange, exact per-animal *P* < 0.05 (9 of 185 cells against 6.1 expected; none passes correction). snRNA-seq of the 16 mice of Fig. 2 (two females and two males per group). Statistics for every test are in Supplementary Table 2.

**Extended Data Fig. 4.**
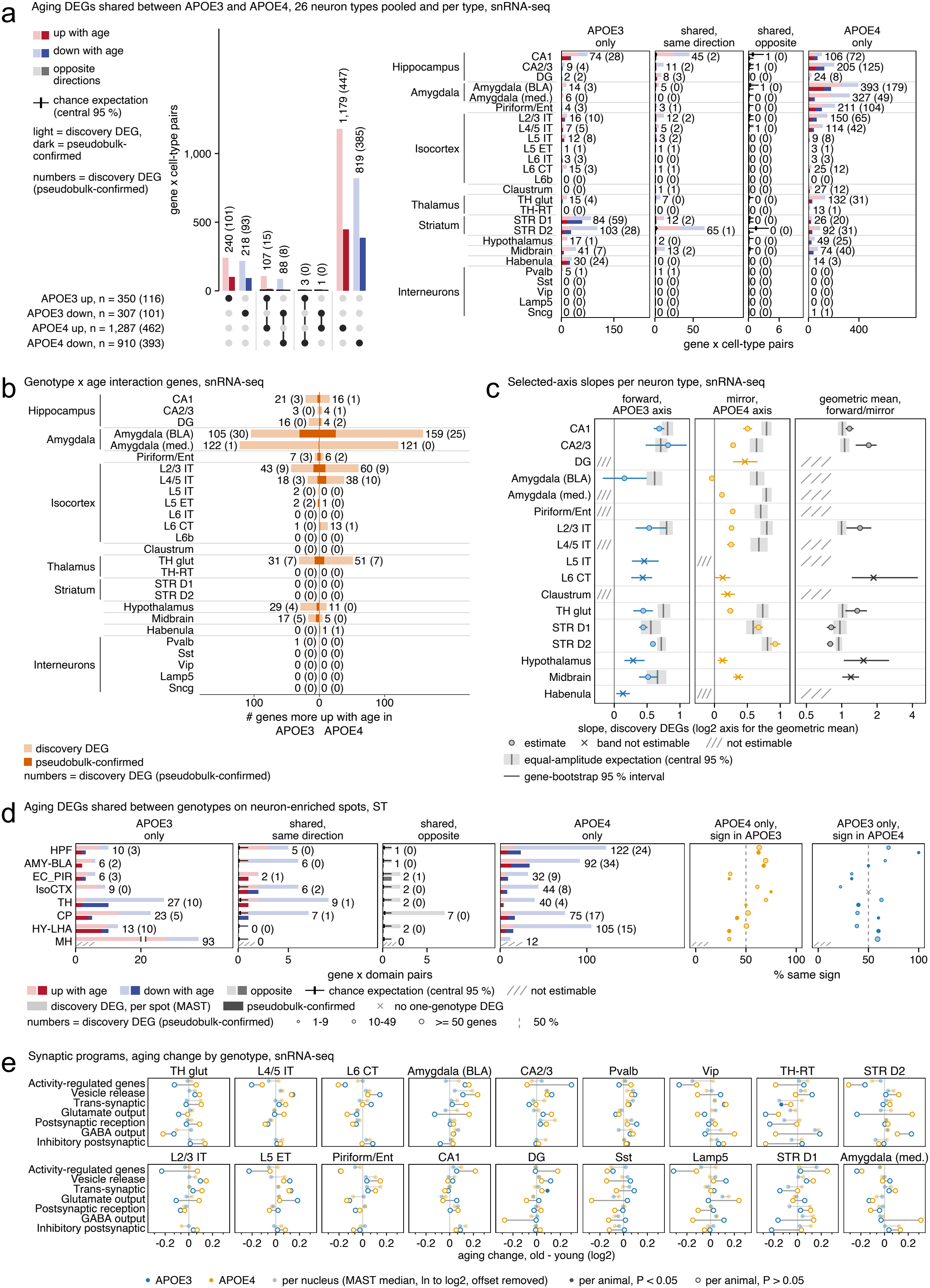
APOE3 and APOE4 neurons share more aging genes than expected by chance, in the same direction and without detectable genotype × age interactions. a, Left, UpSet plot of the pooled aging DEGs (gene × type pairs) by genotype and direction; bars, discovery, with the pseudobulk-confirmed count in parentheses; black bar, chance expectation with its central 95% range. Right, the same classes per neuron type; red, up with age; blue, down; light, discovery; dark, pseudobulk-confirmed. b, Genotype × age interaction genes per neuron type; light, per-nucleus discovery DEG; dark, also pseudobulk-confirmed (126 of the 907 DEGs with a per-animal test). In the unselected per-animal test 2.6% of gene × type tests reach *P* < 0.05, and none reach FDR < 0.05. c, Slope of one genotype’s aging coefficient on the other’s over the other’s discovery DEGs (forward, mirror and their geometric mean) in 17 types; whiskers, 95% gene-bootstrap interval; gray band, slope simulated under equal amplitude. d, Aging DEGs on neuron-enriched Visium spots by spatial domain, in the classes of a with the chance expectation, and same-direction shares as in Fig. 4d. Shared DEGs change in the same direction in 35 pairs (0.7 expected) and in opposite directions in 17 (0.8 expected). A broken bar (MH, APOE3 only) is drawn off-scale, and its label gives the count (93). MH, per-animal tier not estimable. e, Seven synaptic program scores per neuron type, old minus young (log2); blue, APOE3; orange, APOE4; faint, per nucleus; filled, per-animal exact *P* < 0.05; open, *P* ≥ 0.05. Aging DEGs of the 26 neuron types of Fig. 4 (snRNA-seq, n = 4 per genotype × age); tiers as in Fig. 4. Counts, expectations, slopes and intervals, Supplementary Table 4.

**Extended Data Fig. 5.**
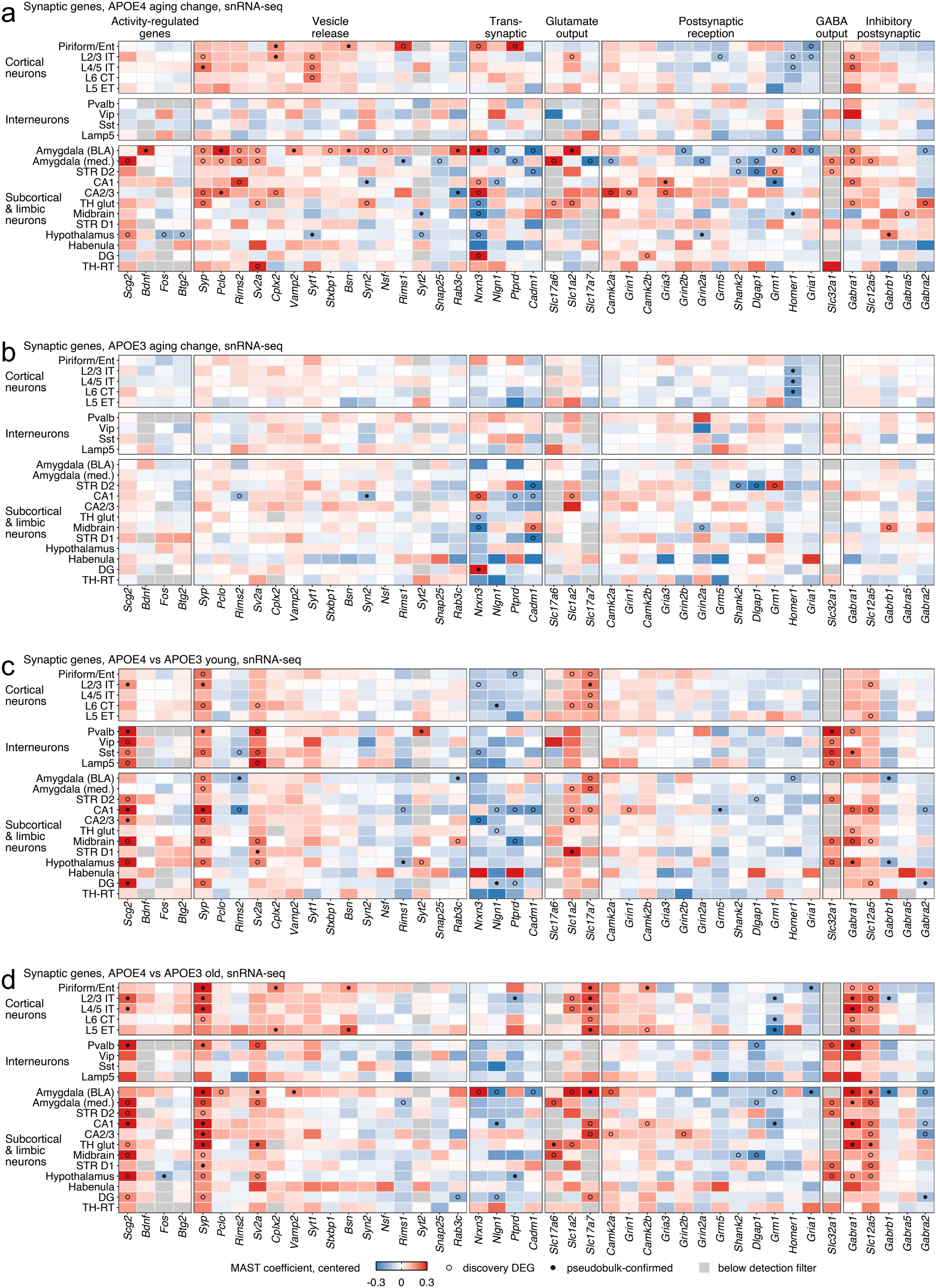
APOE4 neurons show more pseudobulk-confirmed aging changes than APOE3 neurons in vesicle-release genes. a–d, The 44 synaptic genes of seven programs that are APOE4 aging discovery DEGs in at least 1 of the 21 neuron types of Fig. 5d (Methods), for aging in APOE4 (a) and APOE3 (b) and for APOE4 versus APOE3 in young (c) and old (d) mice. Tiles, centered MAST coefficient (natural log, capped at ±0.3); open dot, MAST-adjusted *P* < 0.05; filled dot, pseudobulk-confirmed (per-animal *P* < 0.05, same direction); gray, below detection filter. Habenula and thalamic reticular fits use 2 to 3 animals in some groups. snRNA-seq of 16 mice (n = 4 per genotype × age). Counts by panel and program, Supplementary Table 2.

**Extended Data Fig. 6.**
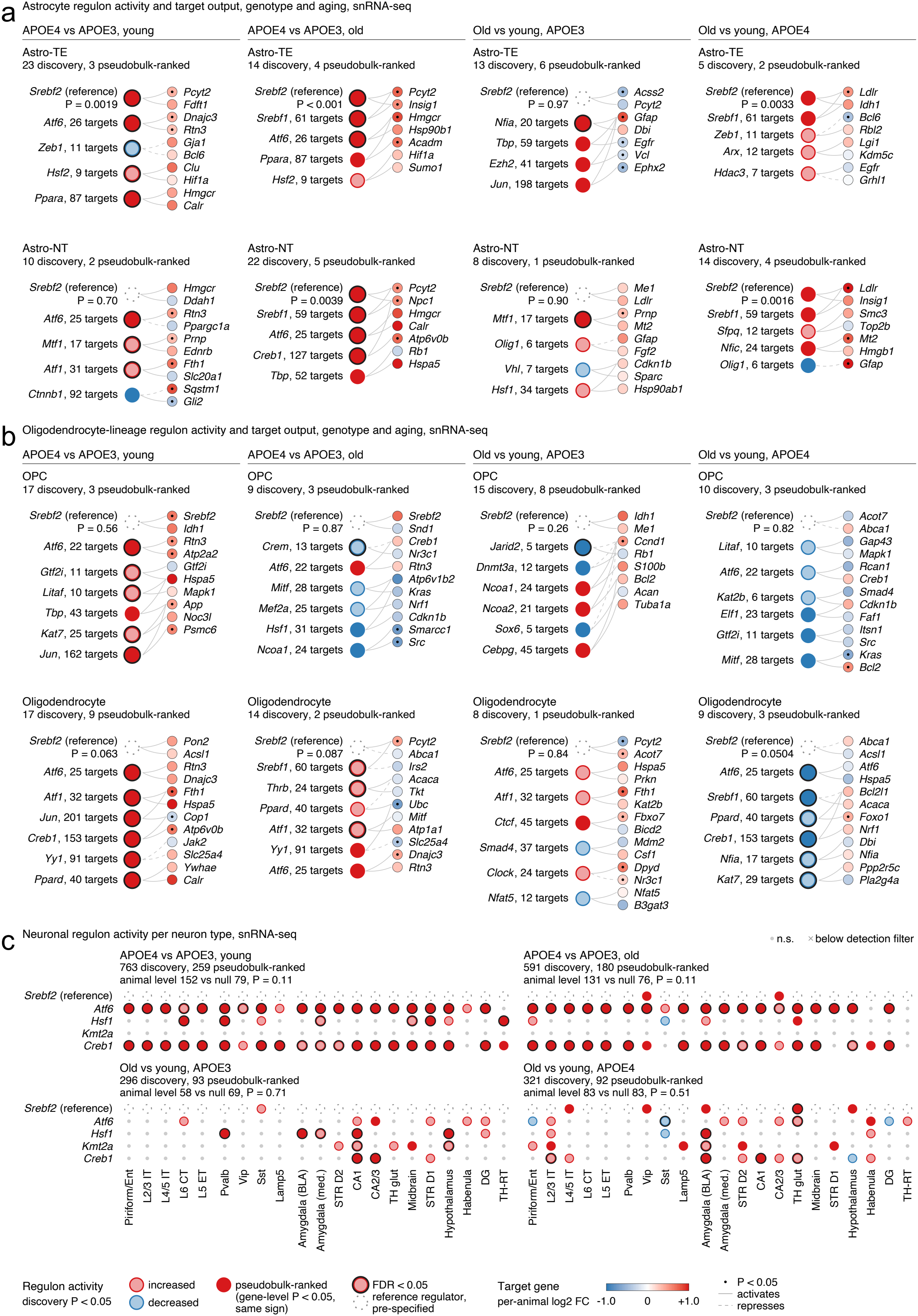
The *Srebf2* regulon ranks higher with APOE4 in astrocytes at the gene-set tiers, while *Atf6* and *Creb1* shift in nearly every cell type. a,b, Regulon activity in Astro-TE and Astro-NT (a) and in OPCs and oligodendrocytes (b). Columns: APOE4 versus APOE3 in young and old mice and old versus young within APOE3 and within APOE4. Each block lists regulons by discovery P under its header (n discovery, m pseudobulk-ranked), with Srebf2 first as a predefined reference and its discovery P printed below; red, higher; blue, lower; solid, pseudobulk-ranked; pale, discovery only; heavy ring, FDR < 0.05. Edges, each regulator’s two targets of smallest per-animal P, colored by per-animal log2 fold change (dot, P < 0.05; solid, activating; dashed, repressing). c, Neurons, 21 neuron types; *Srebf2* (reference), *Creb1* and the regulators of Fig. 5e per type and contrast; marks as in a. Regulon activity (decoupleR univariate linear models on CollecTRI regulons), tiers as in Fig. 6f; n = 4 animals per genotype × age. Rosters, relabeling *P* and leave-one-target-out, Supplementary Table 9.

**Extended Data Fig. 7.**
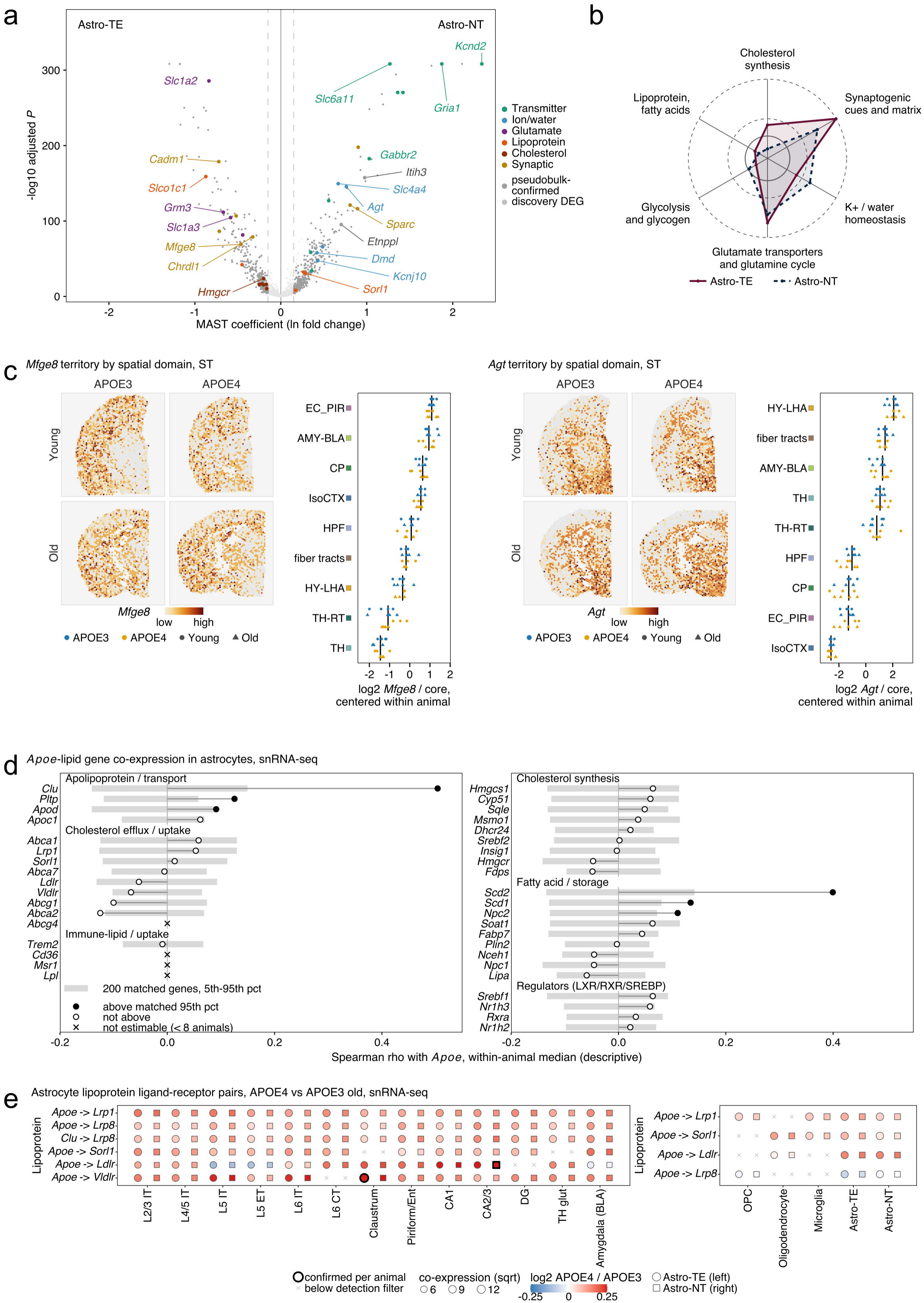
Astrocyte subtypes separate within every animal and occupy reciprocal *Agt*-high and *Mfge8*-high territories. a, Per-nucleus MAST, Astro-NT versus Astro-TE, with animal as a random effect; dashed lines, the fold-change threshold; color, program genes that meet the threshold; dark fill, also within-animal paired edgeR *P* < 0.05 with the same direction (39 of 39). b, Module scores of six astrocyte-function gene sets (7 to 16 genes each), medians over the 16 animals; solid line, Astro-TE; dashed line, Astro-NT; inner ring, expression-matched background. c, *Mfge8* (left) and *Agt* (right). Maps, log2(gene / pan-astrocyte core) per spot on the sections of Fig. 1c, scaled from the 40th to the 99th percentile. Strips, the same ratio per animal and spatial domain, centered within animal; color, genotype; shape, age; bar, median. *Agt* separates the two subtypes in mouse atlases^35^. d, Within-animal Spearman ρ between *APOE* and 39 lipid-handling genes across astrocyte nuclei; dot, median over animals; gray bar, 5th to 95th percentile of 200 expression-matched genes; filled, above the 95th percentile (*Clu*, *Scd2*, *Scd1*, *Pltp*, *Npc2* and *Apod*); cross, not estimable. e, Lipoprotein ligand–receptor co-expression, APOE4 versus APOE3 in old mice; circles, Astro-TE senders; squares, Astro-NT senders; color, log2 ratio; size, co-expression; black ring, per-animal *P* < 0.05 (2 of 172 pairs; no per-nucleus test); cross, below detection filter. Astrocytes in snRNA-seq (a, b, d, e; 16 animals; 1,413 Astro-TE and 1,267 Astro-NT nuclei) and ST (c; 15 sections). Statistics for every test are in Supplementary Tables 2 and 8.

**Extended Data Fig. 8.**
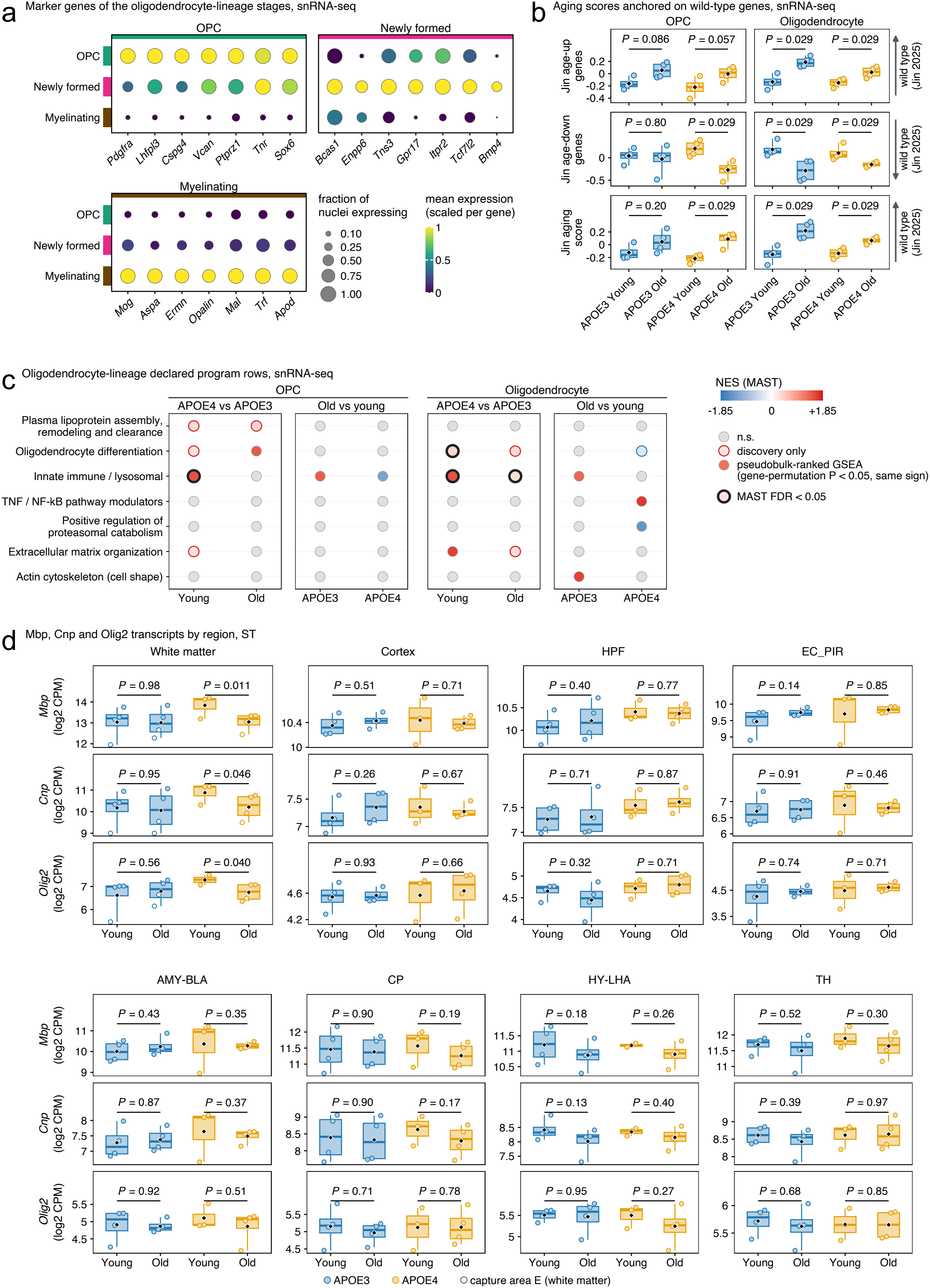
Canonical markers support the oligodendrocyte-lineage stages, with *Mbp*, *Cnp* and *Olig2* decreasing with age in APOE4 white matter. a, Stage markers in OPC, newly formed and myelinating nuclei; size, fraction of nuclei expressing the gene; fill, mean expression scaled per gene. b, Wild-type aging signatures of Jin et al.^22^ scored per animal (age-up, age-down and signed); arrows, published direction; *P*, exact, old versus young within genotype (oligodendrocytes, 0.029 in each genotype). c, Seven further programs not drawn in Fig. 7f, in OPCs and oligodendrocytes and four contrasts; marks as in Fig. 7f. d, *Mbp*, *Cnp* and *Olig2* per animal (pseudobulk log2 counts per million) in eight spatial domains by genotype and age; boxes, median and IQR; whiskers, range; diamond, mean; open points, slide E. Brackets, per-animal edgeR aging test within genotype, with Benjamini–Hochberg *q* over the 48 tests; three tests reach *P* < 0.05, all in APOE4 white matter. snRNA-seq of 4,840 oligodendrocyte-lineage nuclei from 16 animals (a–c) and ST of 15 sections (d). Statistics for every test are in Supplementary Table 2.

**Extended Data Fig. 9.**
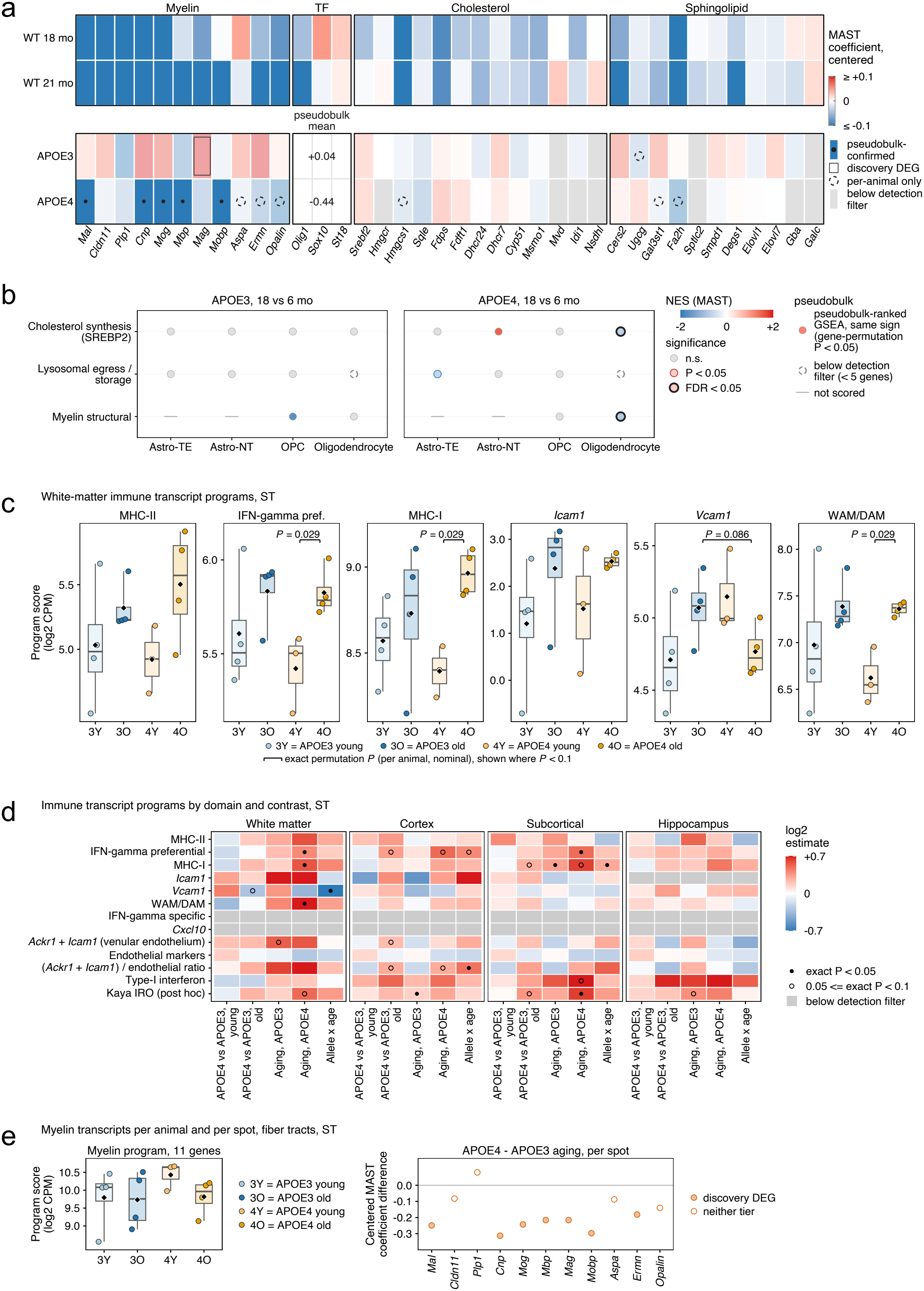
Myelin transcripts fall with age in APOE4 fiber tracts, and white-matter immune programs do not differ between genotypes. a, Centered MAST aging coefficient per gene in fiber-tract spots (±0.1 scale) for myelin (11 genes), lineage transcription-factor (3), cholesterol-synthesis (13) and sphingolipid (11) genes. Rows, wild type at 18 and 21 months^14^ (per spot only), APOE3 and APOE4; dot, pseudobulk-confirmed; outline, discovery DEG; dashed ring, per-animal only; gray, below detection filter. b, GSEA of three sterol-handling and myelin programs (5 to 13 genes, read as direction) on the aging rankings of Astro-TE, Astro-NT, OPCs and oligodendrocytes, by genotype; color, NES at *P* < 0.05; solid, pseudobulk-ranked; faint, discovery only; ring, FDR < 0.05; dashed ring, not testable (fewer than 5 genes detected); dash, not scored. c, Per-animal log2 counts per million of six immune programs in fiber tracts by group; boxes, median and IQR; whiskers, range; diamond, mean; brackets, exact *P* < 0.1. No genotype contrast reaches *P* < 0.05. d, The same programs in four spatial-domain groups and five contrasts; fill, log2 estimate capped at ±0.7; filled dot, exact *P* < 0.05; open circle, 0.05 ≤ *P* < 0.1; gray, below detection filter. None of the 86 genotype cells reach *P* < 0.05. e, Left, fiber-tract myelin program (11 genes) per animal by group; boxes, median and IQR; genotype × age *P* = 0.48. Right, per-spot difference of the APOE4 and APOE3 aging coefficients per gene; open, neither tier. ST (a, c–e), 15 animals; snRNA-seq (b), 16 animals; tiers as in Fig. 1. Statistics for every test are in Supplementary Tables 2, 5 and 8.

**Extended Data Fig. 10.**
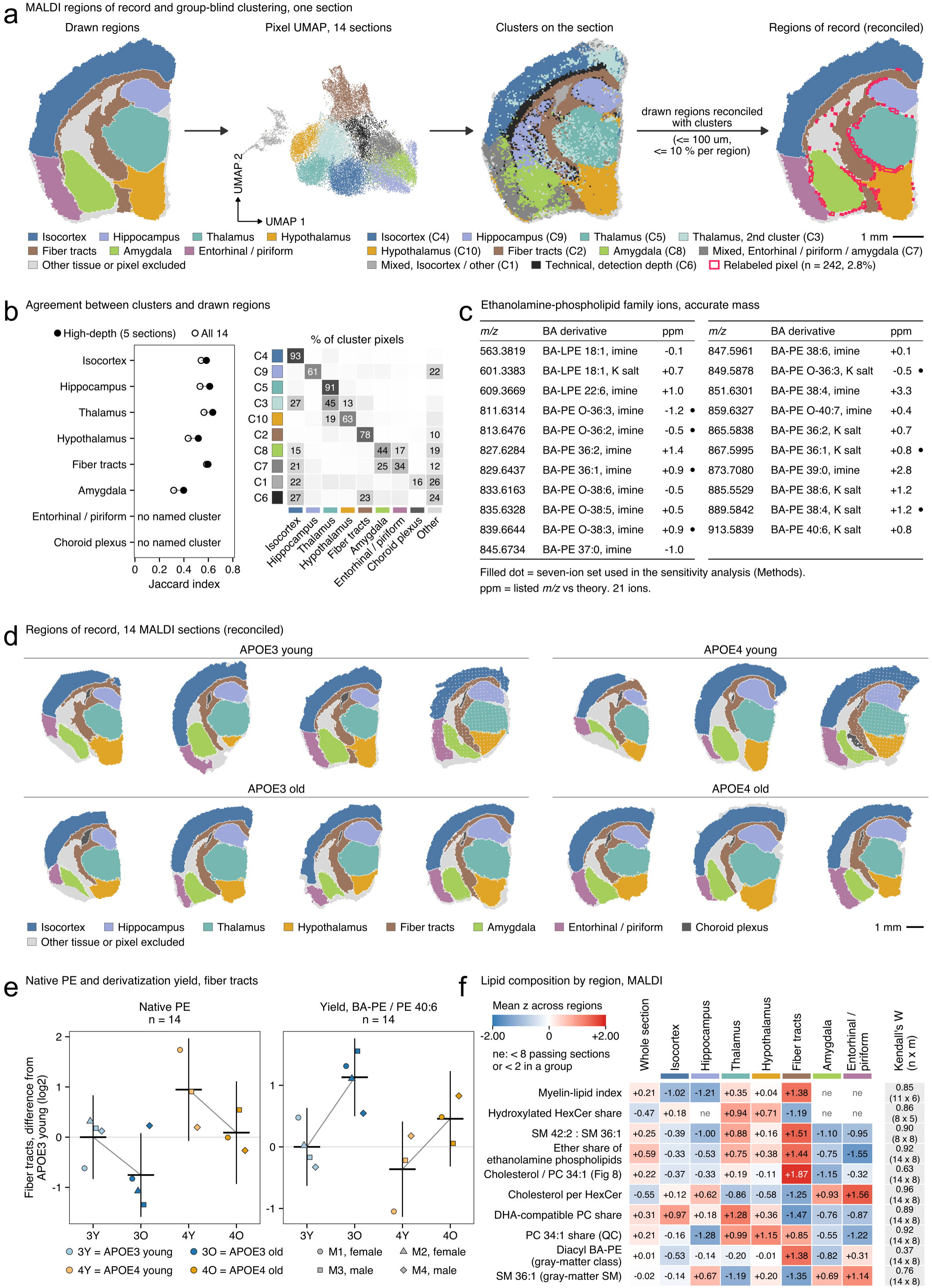
Unsupervised lipid clusters recover the drawn regions and accurate mass assigns the fiber-tract family to ethanolamine phospholipids. a, One young APOE3 section. From left, drawn regions, UMAP of the pixels of all sections colored by group-blind lipid cluster, the clusters on the section, and the final regions with the relabeled pixels outlined. b, Left, Jaccard index between each drawn region and its named clusters; filled, the five high-depth sections; open, all 14. Right, percentage of each cluster’s pixels in each drawn region. c, The 21 ions of the ethanolamine-phospholipid family with their *m/z*, betaine-aldehyde (BA) assignment and deviation from theory in ppm; filled dot, the seven-ion set of the original score. Names give sum composition only. d, Final regions on all 14 sections, young above old and APOE3 before APOE4; colors, the eight regions; light gray, other tissue and excluded pixels. e, Native phosphatidylethanolamine (PE) and derivatization yield (BA-PE 40:6 over PE 40:6) in fiber tracts, as the difference from the APOE3 young mean (log2); points, animals (fill, group; shape, slide); bar and line, adjusted group mean and 95% confidence interval. f, Composition of ten readouts over the whole section and seven regions, computed without group labels; fill and value, mean per-section z-score; ne, not evaluable; right, Kendall’s W. MALDI mass spectrometry imaging, one caudal section per animal, 14 sections analyzed (APOE3 n = 4 and APOE4 n = 3 per age). Scale bars, 1 mm. Statistics for every test are in Supplementary Tables 2 and 10.

**Supplementary Fig. 1.**
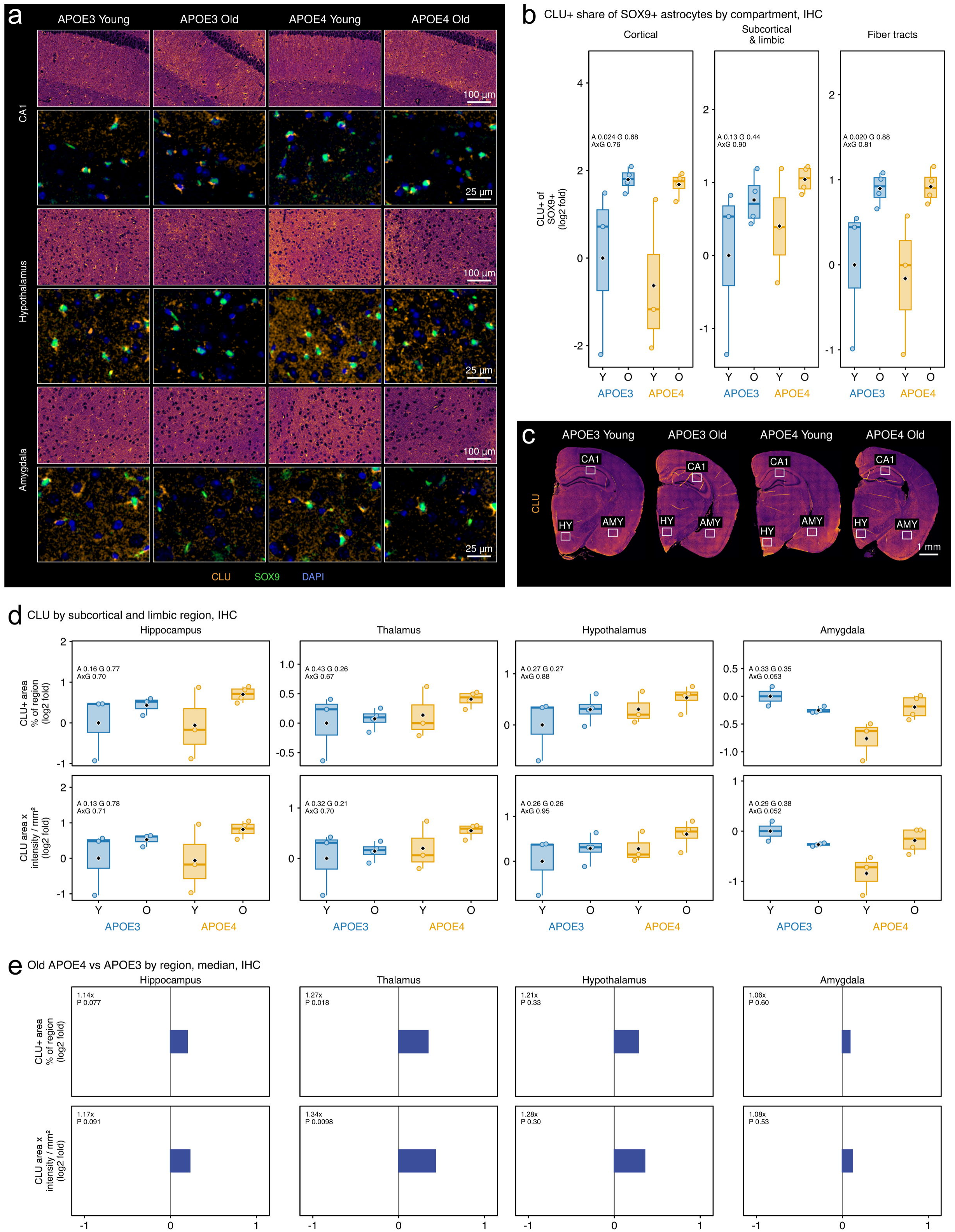
The proportion of CLU-positive astrocytes increases with age in cortex and fiber tracts, without a genotype effect in any subcortical or limbic region. a, The sections of Fig. 6c. CLU in fields of CA1 stratum radiatum, medial hypothalamus and basolateral amygdala (473 × 308 µm), each above a 118 × 100 µm window with CLU (amber), SOX9 (green) and DAPI (blue). Hypothalamus and amygdala fields were placed anatomically (positions in c). Scale bars, 100 µm and 25 µm. b, Proportion of SOX9-positive astrocytes that are CLU-positive (CLU signal over at least 15% of the cell outline) by compartment, as log2 fold of the young APOE3 median, corrected for staining slide; box plots and ANOVA as in Fig. 6d. c, Positions of the fields of a on the CLU hemisections. Scale bar, 1 mm. d, The two readouts of Fig. 6d in the four regions of the subcortical and limbic compartment; box plots and ANOVA as in Fig. 6d. No term reached P < 0.05. e, Old APOE4 versus old APOE3 by region for the readouts of d, log2 ratio of medians; P, paired t-test by staining slide (four pairs; hippocampus, three), post hoc and uncorrected, as in Fig. 6e. Immunohistochemistry of 14 mice (young n = 3, old n = 4 per genotype; hippocampus and amygdala, 13 mice). Statistics for every test are in Supplementary Tables 2 and 8.

**Supplementary Fig. 2.**
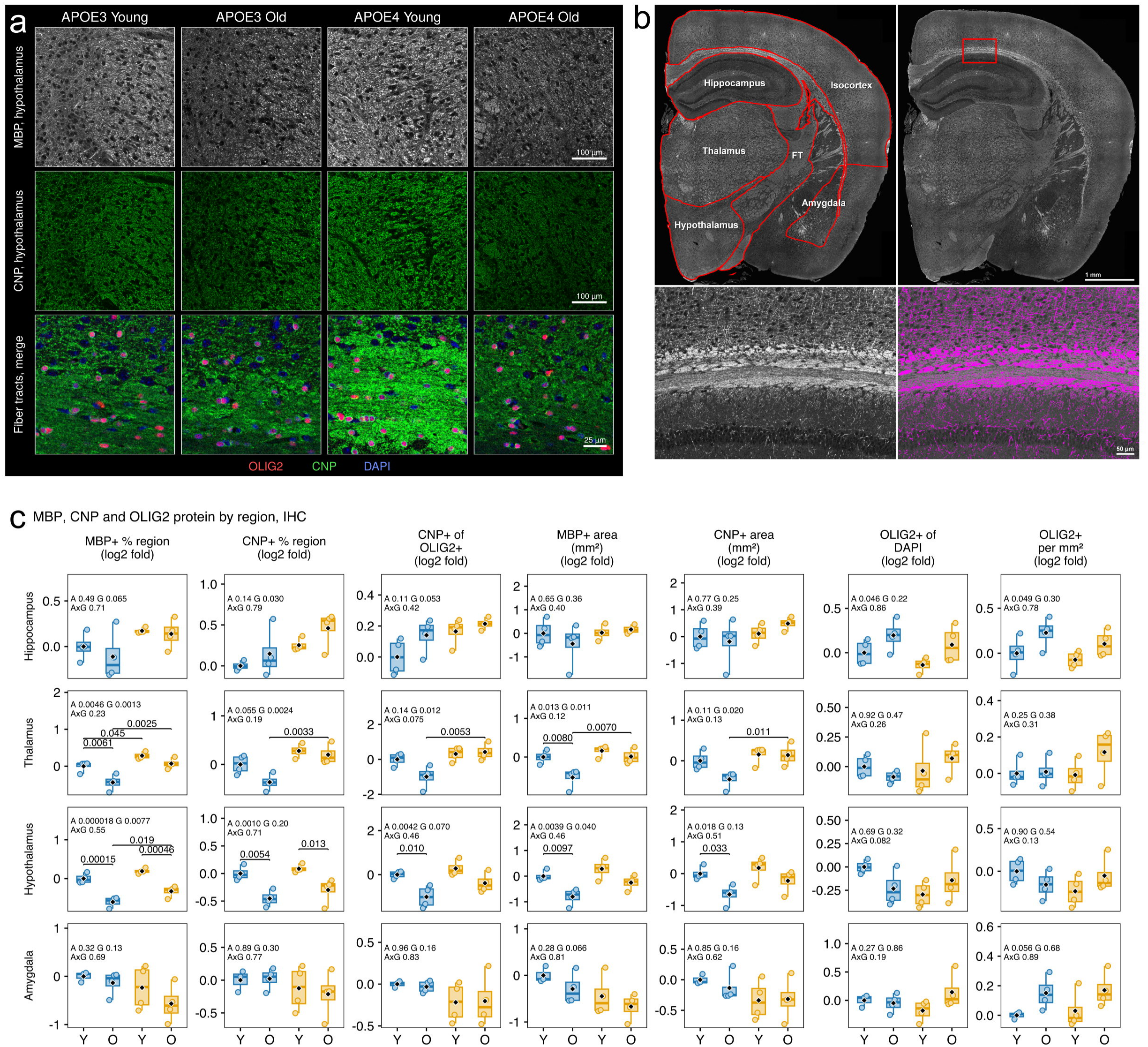
MBP and CNP protein are higher in the APOE4 thalamus, and MBP declines with age in the hypothalamus of both genotypes. a, MBP and CNP in the hypothalamus, and OLIG2 (red), CNP (green) and DAPI (blue) in fiber tracts, one section per group. Scale bars, 100 µm and 25 µm. b, Top left, regions outlined for quantification on an MBP hemisection (FT, fiber tracts). Top right and bottom, the boxed field with the pixels classified as MBP-positive in magenta. Scale bars, 1 mm and 50 µm. c, Seven readouts in four regions of the subcortical and limbic compartment: MBP-positive and CNP-positive area as % of region and in mm2, CNP-positive share of OLIG2-positive nuclei, OLIG2-positive share of DAPI-stained nuclei and OLIG2-positive nuclei per mm2. Values are log2 fold of the young APOE3 median, corrected for staining slide; box plots, ANOVA and brackets as in Fig. 6d. Immunohistochemistry, n = 4 mice per genotype and age (amygdala, 15 mice). Statistics for every test are in Supplementary Tables 2 and 8.

## References

1. Corder, E. H. et al. Gene dose of apolipoprotein E type 4 allele and the risk of Alzheimer’s disease in late onset families. Science 261, 921–923 (1993).

2. Dietschy, J. M. & Turley, S. D. Thematic review series: brain lipids. Cholesterol metabolism in the central nervous system during early development and in the mature animal. J. Lipid Res. 45, 1375–1397 (2004).

3. Björkhem, I. & Meaney, S. Brain cholesterol: long secret life behind a barrier. Arterioscler. Thromb. Vasc. Biol. 24, 806–815 (2004).

4. Yamazaki, Y., Zhao, N., Caulfield, T. R., Liu, C. C. & Bu, G. Apolipoprotein E and Alzheimer disease: pathobiology and targeting strategies. Nat. Rev. Neurol. 15, 501–518 (2019).

5. Reiman, E. M., et al. Functional brain abnormalities in young adults at genetic risk for late-onset Alzheimer’s dementia. Proc. Natl Acad. Sci. USA 101, 284–289 (2004).

6. Jagust, W. J. & Landau, S. M. Apolipoprotein E, not fibrillar β-amyloid, reduces cerebral glucose metabolism in normal aging. J. Neurosci. 32, 18227–18233 (2012).

7. Bartzokis, G. et al. Apolipoprotein E genotype and age-related myelin breakdown in healthy individuals: implications for cognitive decline and dementia. Arch. Gen. Psychiatry 63, 63–72 (2006).

8. Operto, G. et al. White matter microstructure is altered in cognitively normal middle-aged APOE-ε4 homozygotes. Alzheimers Res. Ther. 10, 48 (2018).

9. O’Brien, J. S. & Sampson, E. L. Lipid composition of the normal human brain: gray matter, white matter, and myelin. J. Lipid Res. 6, 537–544 (1965).

10. Saher, G. et al. High cholesterol level is essential for myelin membrane growth. Nat. Neurosci. 8, 468–475 (2005).

11. Camargo, N. et al. Oligodendroglial myelination requires astrocyte-derived lipids. PLoS Biol. 15, e1002605 (2017).

12. Tcw, J. et al. Cholesterol and matrisome pathways dysregulated in astrocytes and microglia. Cell 185, 2213–2233.e25 (2022).

13. Blanchard, J. W. et al. APOE4 impairs myelination via cholesterol dysregulation in oligodendrocytes. Nature 611, 769–779 (2022).

14. Hahn, O. et al. Atlas of the aging mouse brain reveals white matter as vulnerable foci. Cell 186, 4117–4133.e22 (2023).

15. Hughes, E. G., Orthmann-Murphy, J. L., Langseth, A. J. & Bergles, D. E. Myelin remodeling through experience-dependent oligodendrogenesis in the adult somatosensory cortex. Nat. Neurosci. 21, 696–706 (2018).

16. Hill, R. A., Li, A. M. & Grutzendler, J. Lifelong cortical myelin plasticity and age-related degeneration in the live mammalian brain. Nat. Neurosci. 21, 683–695 (2018).

17. Nuriel, T. et al. Neuronal hyperactivity due to loss of inhibitory tone in APOE4 mice lacking Alzheimer’s disease-like pathology. Nat. Commun. 8, 1464 (2017).

18. Tabuena, D. R. et al. Neuronal APOE4-induced early hippocampal network hyperexcitability in Alzheimer’s disease pathogenesis. Nat. Aging 6, 886–904 (2026).

19. Qi, G. et al. ApoE4 impairs neuron-astrocyte coupling of fatty acid metabolism. Cell Rep. 34, 108572 (2021).

20. Area-Gomez, E. et al. APOE4 is associated with differential regional vulnerability to bioenergetic deficits in aged APOE mice. Sci. Rep. 10, 4277 (2020).

21. Zalocusky, K. A. et al. Neuronal ApoE upregulates MHC-I expression to drive selective neurodegeneration in Alzheimer’s disease. Nat. Neurosci. 24, 786–798 (2021).

22. Jin, K. et al. Brain-wide cell-type-specific transcriptomic signatures of healthy ageing in mice. Nature 638, 182–196 (2025).

23. Lee, S. et al. APOE modulates microglial immunometabolism in response to age, amyloid pathology, and inflammatory challenge. Cell Rep. 42, 112196 (2023).

24. Goulding, D. S. et al. APOE4 drives maladaptive heterogeneity and immunometabolic responses of astrocytes. J. Neuroinflammation 23, 89 (2026).

25. Qiao, W. et al. APOE genotype modulates glial responses and myelin homeostasis during aging. Nat. Aging 10.1038/s43587-026-01283-z (2026).

26. Shi, C. H., Piña-Crespo, J. C., Yip, K. Y. & Huang, T. Y. Spatial transcriptomics in Alzheimer’s disease: technologies, challenges and discoveries. Mol. Neurodegener. Adv. 2, 30 (2026).

27. Flurkey, K., Currer, J. M. & Harrison, D. E. The mouse in aging research. In The Mouse in Biomedical Research 2nd edn (eds Fox, J. G. et al.) 637–672 (Elsevier, 2007).

28. Braak, H. & Braak, E. Neuropathological stageing of Alzheimer-related changes. Acta Neuropathol. 82, 239–259 (1991).

29. Whitesell, J. D. et al. Whole brain imaging reveals distinct spatial patterns of amyloid beta deposition in three mouse models of Alzheimer’s disease. J. Comp. Neurol. 527, 2122–2145 (2019).

30. Aggleton, J. P., Pralus, A., Nelson, A. J. & Hornberger, M. Thalamic pathology and memory loss in early Alzheimer’s disease: moving the focus from the medial temporal lobe to Papez circuit. Brain 139, 1877–1890 (2016).

31. Squair, J. W. et al. Confronting false discoveries in single-cell differential expression. Nat. Commun. 12, 5692 (2021).

32. Zimmerman, K. D., Espeland, M. A. & Langefeld, C. D. A practical solution to pseudoreplication bias in single-cell studies. Nat. Commun. 12, 738 (2021).

33. Yao, Z. et al. A high-resolution transcriptomic and spatial atlas of cell types in the whole mouse brain. Nature 624, 317–332 (2023).

34. Mauch, D. H. et al. CNS synaptogenesis promoted by glia-derived cholesterol. Science 294, 1354–1357 (2001).

35. Zeisel, A. et al. Molecular architecture of the mouse nervous system. Cell 174, 999–1014.e22 (2018).

36. Mathys, H. et al. Single-cell transcriptomic analysis of Alzheimer’s disease. Nature 570, 332–337 (2019).

37. Foster, E. M., Dangla-Valls, A., Lovestone, S., Ribe, E. M. & Buckley, N. J. Clusterin in Alzheimer’s disease: mechanisms, genetics, and lessons from other pathologies. Front. Neurosci. 13, 164 (2019).

38. Mielczarek, P., Slowik, T., Kotlinska, J. H., Suder, P. & Bodzon-Kulakowska, A. The study of derivatization prior MALDI MSI analysis—charge tagging based on the cholesterol and betaine aldehyde. Molecules 26, 2737 (2021).

39. Ando, H. et al. Transcriptional suppression of CTP:phosphoethanolamine cytidylyltransferase by 25-hydroxycholesterol is mediated by nuclear factor-Y and Yin Yang 1. Biochem. J. 471, 369–379 (2015).

40. Lee, S. I. et al. APOE4-carrying human astrocytes oversupply cholesterol to promote neuronal lipid raft expansion and Aβ generation. Stem Cell Rep. 16, 2128–2137 (2021).

41. de Leeuw, S. M. et al. APOE2, E3, and E4 differentially modulate cellular homeostasis, cholesterol metabolism, and inflammatory response in isogenic iPSC-derived astrocytes. Stem Cell Rep. 17, 110–126 (2022).

42. Boisvert, M. M., Erikson, G. A., Shokhirev, M. N. & Allen, N. J. The aging astrocyte transcriptome from multiple regions of the mouse brain. Cell Rep. 22, 269–285 (2018).

43. Jansen, P. J. et al. Absence of ApoE upregulates murine brain ApoD and ABCA1 levels, but does not affect brain sterol levels, while human ApoE3 and human ApoE4 upregulate brain cholesterol precursor levels. J. Alzheimers Dis. 18, 319–329 (2009).

44. Han, X., Cheng, H., Fryer, J. D., Fagan, A. M. & Holtzman, D. M. Novel role for apolipoprotein E in the central nervous system: modulation of sulfatide content. J. Biol. Chem. 278, 8043–8051 (2003).

45. Sharman, M. J. et al. Profiling brain and plasma lipids in human APOE ε2, ε3, and ε4 knock-in mice using electrospray ionization mass spectrometry. J. Alzheimers Dis. 20, 105–111 (2010).

46. Hopiavuori, B. R. et al. Regional changes in CNS and retinal glycerophospholipid profiles with age: a molecular blueprint. J. Lipid Res. 58, 668–680 (2017).

47. Han, X., Holtzman, D. M. & McKeel, D. W. Plasmalogen deficiency in early Alzheimer’s disease subjects and in animal models: molecular characterization using electrospray ionization mass spectrometry. J. Neurochem. 77, 1168–1180 (2001).

48. Mok, K. K. et al. Apolipoprotein E ε4 disrupts oligodendrocyte differentiation by interfering with astrocyte-derived lipid transport. J. Neurochem. 165, 55–75 (2023).

49. Miranda, A. M. et al. Effects of APOE4 allelic dosage on lipidomic signatures in the entorhinal cortex of aged mice. Transl. Psychiatry 12, 129 (2022).

50. Gibson, E. M. et al. Neuronal activity promotes oligodendrogenesis and adaptive myelination in the mammalian brain. Science 344, 1252304 (2014).

51. Cheng, G. W. et al. Apolipoprotein E ε4 mediates myelin breakdown by targeting oligodendrocytes in sporadic Alzheimer disease. J. Neuropathol. Exp. Neurol. 81, 717–730 (2022).

52. Li, Z. et al. Orchestrated multi-omic remodeling underlies brain aging. Neuron 10.1016/j.neuron.2026.10.030 (2026).

53. Wang, N. et al. Molecular characterization of humanized APOE mouse models reveals source and genotype dependent differences. Mol. Neurodegener. 21, 26 (2026).

54. van Heuvelen, M. J. G., van der Lei, M. B., Alferink, P. M., Roemers, P. & van der Zee, E. A. Cognitive deficits in human ApoE4 knock-in mice: a systematic review and meta-analysis. Behav. Brain Res. 471, 115123 (2024).

55. Nieweg, K., Schaller, H. & Pfrieger, F. W. Marked differences in cholesterol synthesis between neurons and glial cells from postnatal rats. J. Neurochem. 109, 125–134 (2009).

56. Li, X. et al. Astrocytic ApoE reprograms neuronal cholesterol metabolism and histone-acetylation-mediated memory. Neuron 109, 957–970.e8 (2021).

57. Wu, L., Zhang, X. & Zhao, L. Human ApoE isoforms differentially modulate brain glucose and ketone body metabolism: implications for Alzheimer’s disease risk reduction and early intervention. J. Neurosci. 38, 6665–6681 (2018).

58. Farmer, B. C. et al. APOE4 lowers energy expenditure in females and impairs glucose oxidation by increasing flux through aerobic glycolysis. Mol. Neurodegener. 16, 62 (2021).

59. Valla, J. et al. Reduced posterior cingulate mitochondrial activity in expired young adult carriers of the APOE ε4 allele, the major late-onset Alzheimer’s susceptibility gene. J. Alzheimers Dis. 22, 307–313 (2010).

60. Perkins, M. et al. Altered energy metabolism pathways in the posterior cingulate in young adult apolipoprotein E ε4 carriers. J. Alzheimers Dis. 53, 95–106 (2016).

61. Mastroeni, D. et al. Nuclear but not mitochondrial-encoded oxidative phosphorylation genes are altered in aging, mild cognitive impairment, and Alzheimer’s disease. Alzheimers Dement. 13, 510–519 (2017).

62. Lee, H. et al. ApoE4-dependent lysosomal cholesterol accumulation impairs mitochondrial homeostasis and oxidative phosphorylation in human astrocytes. Cell Rep. 42, 113183 (2023).

63. Venzi, M. et al. Differential effect of APOE alleles on brain glucose metabolism in targeted replacement mice: an [18F]FDG-μPET study. J. Alzheimers Dis. Rep. 1, 169–180 (2017).

64. Liu, C. C. et al. APOE3-Jacksonville (V236E) variant reduces self-aggregation and risk of dementia. Sci. Transl. Med. 13, eabc9375 (2021).

65. Nelson, M. R. et al. The APOE-R136S mutation protects against APOE4-driven Tau pathology, neurodegeneration and neuroinflammation. Nat. Neurosci. 26, 2104–2121 (2023).

66. Robinson, M. D., McCarthy, D. J. & Smyth, G. K. edgeR: a Bioconductor package for differential expression analysis of digital gene expression data. Bioinformatics 26, 139–140 (2010).

67. McCarthy, D. J., Chen, Y. & Smyth, G. K. Differential expression analysis of multifactor RNA-Seq experiments with respect to biological variation. Nucleic Acids Res. 40, 4288–4297 (2012).

68. Foley, K. E. et al. The APOE ε3/ε4 genotype drives distinct gene signatures in the cortex of young mice. Front. Aging Neurosci. 14, 838436 (2022).

69. Koutsodendris, N. et al. Neuronal APOE4 removal protects against tau-mediated gliosis, neurodegeneration and myelin deficits. Nat. Aging 3, 275–296 (2023).

70. Korotkevich, G. et al. Fast gene set enrichment analysis. Preprint at bioRxiv 10.1101/060012 (2021).

71. Crowell, H. L. et al. muscat detects subpopulation-specific state transitions from multi-sample multi-condition single-cell transcriptomics data. Nat. Commun. 11, 6077 (2020).

72. Singhal, V. et al. BANKSY unifies cell typing and tissue domain segmentation for scalable spatial omics data analysis. Nat. Genet. 56, 431–441 (2024).

73. Kleshchevnikov, V. et al. Cell2location maps fine-grained cell types in spatial transcriptomics. Nat. Biotechnol. 40, 661–671 (2022).

74. Fleming, S. J. et al. Unsupervised removal of systematic background noise from droplet-based single-cell experiments using CellBender. Nat. Methods 20, 1323–1335 (2023).

75. Germain, P. L., Lun, A., Macnair, W. & Robinson, M. D. Doublet identification in single-cell sequencing data using scDblFinder. F1000Res. 10, 979 (2021).

76. Choudhary, S. & Satija, R. Comparison and evaluation of statistical error models for scRNA-seq. Genome Biol. 23, 27 (2022).

77. Korsunsky, I. et al. Fast, sensitive and accurate integration of single-cell data with Harmony. Nat. Methods 16, 1289–1296 (2019).

78. Angelini, R. et al. Visualizing cholesterol in the brain by on-tissue derivatization and quantitative mass spectrometry imaging. Anal. Chem. 93, 4932–4943 (2021).

79. Finak, G. et al. MAST: a flexible statistical framework for assessing transcriptional changes and characterizing heterogeneity in single-cell RNA sequencing data. Genome Biol. 16, 278 (2015).

80. Liberzon, A. et al. The Molecular Signatures Database hallmark gene set collection. Cell Syst. 1, 417–425 (2015).

81. Aibar, S. et al. SCENIC: single-cell regulatory network inference and clustering. Nat. Methods 14, 1083–1086 (2017).

82. Badia-i-Mompel, P., et al. decoupleR: ensemble of computational methods to infer biological activities from omics data. Bioinform. Adv. 2, vbac016 (2022).

83. Müller-Dott, S. et al. Expanding the coverage of regulons from high-confidence prior knowledge for accurate estimation of transcription factor activities. Nucleic Acids Res. 51, 10934–10949 (2023).

84. Butovsky, O. et al. Identification of a unique TGF-β–dependent molecular and functional signature in microglia. Nat. Neurosci. 17, 131–143 (2014).

85. Keren-Shaul, H. et al. A unique microglia type associated with restricting development of Alzheimer’s disease. Cell 169, 1276–1290.e17 (2017).

86. Krasemann, S. et al. The TREM2-APOE pathway drives the transcriptional phenotype of dysfunctional microglia in neurodegenerative diseases. Immunity 47, 566–581.e9 (2017).

87. Safaiyan, S. et al. White matter aging drives microglial diversity. Neuron 109, 1100–1117.e10 (2021).

88. Hammond, T. R. et al. Single-cell RNA sequencing of microglia throughout the mouse lifespan and in the injured brain reveals complex cell-state changes. Immunity 50, 253–271.e6 (2019).

89. Escoubas, C. C. et al. Type-I-interferon-responsive microglia shape cortical development and behavior. Cell 187, 1936–1954.e24 (2024).

90. Marschallinger, J. et al. Lipid-droplet-accumulating microglia represent a dysfunctional and proinflammatory state in the aging brain. Nat. Neurosci. 23, 194–208 (2020).

91. Van Hove, H. et al. A single-cell atlas of mouse brain macrophages reveals unique transcriptional identities shaped by ontogeny and tissue environment. Nat. Neurosci. 22, 1021–1035 (2019).

92. Cao, J. et al. The single-cell transcriptional landscape of mammalian organogenesis. Nature 566, 496–502 (2019).

